# Striatal stroke in mice causes orofacial and swallowing deficits that recover through compensation rather than restitution

**DOI:** 10.64898/2026.12.12.772431

**Authors:** Priya Srikanth, Richard Hakim, Ziyu Lin, Leah Bartle, Maša Josipović, Stephen D. Liberles, Bernardo L. Sabatini

## Abstract

Subcortical stroke is common and often impairs orofacial motor function in patients, yet how subcortical lesions disrupt orofacial movement, and how that movement recovers, is poorly understood. Preclinical stroke research has focused largely on cortical infarcts and limb movement, owing in part to well-established methods for cortical stroke induction and analysis of limb behavior. We used photothrombosis to model infarction of the ventrolateral striatum (VLS) in mice and developed an orofacial motor analysis framework that uses machine-learning-based methods to track the tongue in three dimensions, decompose facial movement, and quantify swallowing with videofluoroscopy. VLS stroke produced a severity-graded orofacial motor deficit, worse for movements toward the contralesional side, that recovered over days to months. The deficit was primarily one of motor execution rather than of perception or target selection. As animals recovered, task performance returned but movement kinematics did not fully normalize; licks remained ipsilesionally deviated and contralesional face movement was impaired. Orofacial recovery thus occurred in part through compensation rather than restitution of pre-stroke movement. Lick aim did not recover through larger corrections from one lick to the next, which still scaled with the aiming error but were smaller than before stroke. Instead, aim improved between rather than within behavioral sessions, consistent with offline recovery. Swallowing was impaired in proportion to stroke severity, and gliosis extended into connected basal ganglia and thalamic nuclei. This model and analysis framework link a defined striatal circuit to orofacial motor and swallowing deficits and show that movement kinematics remain altered despite behavioral recovery.

**Significance Statement:** Strokes deep in the brain are common and often impair speech and swallowing, yet how they disrupt face and tongue movements, and how these recover, is poorly understood. We developed a mouse model of stroke in the ventrolateral striatum, a region that controls orofacial movement, together with an analysis framework that uses machine-learning-based methods to measure tongue, face, and swallowing movements. Stroke impaired licking and swallowing in proportion to its severity. Mice regained the ability to perform the task, but their licks remained deviated, improving between rather than within sessions, and their faces moved differently, showing that recovery relied partly on compensation rather than restored movement. This model enables studies of how brain circuits support orofacial recovery.

## Introduction

Despite advances in acute stroke therapies, stroke remains a leading cause of acquired disability worldwide [1, 2], and treatments to enhance recovery are limited mainly to rehabilitation [3]. Preclinical recovery research has focused largely on cortical infarcts and extremity deficits, in part because cortex is accessible to stroke induction via multiple methods [4], and assays of extremity function are well established [5–7]. A substantial fraction of ischemic strokes, however, are confined to subcortical structures [8, 9], and lesions of the basal ganglia and internal capsule are associated with poorer motor recovery [10–15]. Striatocapsular infarcts, which follow occlusion of the lenticulostriate arteries [16], cause facial and lingual weakness, dysarthria, and dysphagia [17–27]. Even small basal ganglia and internal capsule infarcts produce subtle but measurable changes in swallowing on videofluoroscopy [24]. Among these deficits, dysphagia carries particular clinical weight, because after stroke it is associated with aspiration pneumonia and worse functional outcomes [28–31].

Preclinical stroke models have rarely combined a subcortical infarct with studies of orofacial outcomes. Photothrombotic infarcts of the internal capsule and striatum have been characterized with forelimb, gait, and locomotor measures [32–39]. The few rodent studies of post-stroke tongue force, licking, or swallowing used middle cerebral artery occlusion, which produces infarcts of variable size and location that typically include cortex and striatum [40–44], or photothrombosis of motor cortex [45]. To our knowledge, tongue and face kinematics have not been quantified after a focal, targeted subcortical infarct [46], and no model has measured licking kinematics, face movement, and swallowing together after any stroke. In mice, descending fibers from motor cortex travel through fascicles within the striatum to reach the internal capsule [47], such that a focal infarct of the ventrolateral striatum (VLS) injures both striatal gray matter and corticofugal axons, approximating human striatocapsular stroke.

The orofacial system is also well suited to studying recovery. Licking is a rhythmic, goal-directed movement generated by brainstem circuits [48, 49] and modulated by both cortical and striatal input. The cortical regions anterolateral motor cortex (ALM) and tongue-jaw primary motor cortex (tjM1) plan, execute, and correct directional licking [50–59]. ALM and tjM1 also project to the VLS [60–62], whose direct- and indirect-pathway neurons regulate the initiation, vigor, and timing of licking [63–68]. While skilled reaching in primates relies on direct corticomotoneuronal projections that are largely absent in rodents [69], the neural basis of swallowing is consistent across mammals [70]. Swallowing can also be measured in rodents by videofluoroscopy, with readouts shared with clinical studies [71, 72].

A central goal of stroke recovery research is to understand how the brain and its neural coding change after injury, and how these changes might be harnessed to promote recovery [73, 74]. Such work requires measures of movement and behavior that are precise enough to relate to neural activity. In the laboratory, movement is often elicited by a structured task in which the animal works for a reward, producing many repetitions of a defined movement. However, task success alone is an incomplete measure of recovery, because success can return through compensatory strategies rather than restoration of the pre-injury movement [73, 75–78]. Markerless pose estimation and unsupervised decomposition of behavior reveal deficits and recovery trajectories in rodent models of stroke and brain injury that endpoint scoring misses [79–85], but these studies have largely examined forelimb and whole-body movement rather than orofacial movement. Precise measures of movement are also critical for interpreting post-stroke neural data, because movement, including movement unrelated to the task, shapes much of cortex-wide neural activity [86, 87].

Here we establish a unilateral photothrombotic stroke of the VLS in mice and develop an analysis framework to measure its orofacial consequences. The framework combines three-dimensional tongue tracking, which resolves the launch, endpoint, and lick-to-lick correction of individual licks, with optical-flow decomposition of whole-face movement (face-rhythm [82]) and automated analysis of videofluoroscopy. A two-tone, two-spout task measures lateralized licking, and a single-spout task with six target positions removes target choice to test how the deficit depends on movement direction and target distance. We measure swallowing directly with videofluoroscopy after mild and severe striatal strokes. Finally, we map the infarct onto connectivity atlases and assess gliosis along the descending motor tract, in basal ganglia output nuclei, and in the thalamus. We find that VLS stroke impairs contralesional more than ipsilesional licking, delays and slows licks, deviates licks ipsilesionally for all target directions, and impairs swallowing. The ipsilesional bias outlasts the recovery of task success, and lick aim improves between rather than within sessions, consistent with offline recovery. These results identify a deficit in initiating and aiming orofacial movements and show that task performance recovers in part through compensation rather than restitution of the pre-stroke movement [75, 76].

## Results

### VLS stroke causes a graded, lateralized licking deficit

We induced unilateral photothrombotic infarcts by systemic Rose Bengal administration and focal illumination through an optical fiber implanted into the ventrolateral caudoputamen (Fig. 1A), adapting prior fiber optic-based subcortical photothrombotic models [32, 34, 36–39, 88]. Lesions were centered in VLS and evolved over weeks, from cell death with infarct cavitation and gliosis, marked by glial fibrillary acidic protein (GFAP), by post-stroke day 7, to tissue contraction and consolidated gliosis by day 14 (Fig. 1B). At higher illumination powers the infarct often extended into dorsolateral caudoputamen (*SI Appendix*, Fig. S1). This extension may result from variable occlusion of striate branches of the middle cerebral artery, which enter the caudoputamen ventrolaterally and ascend through it [89, 90].

**Figure 1:**
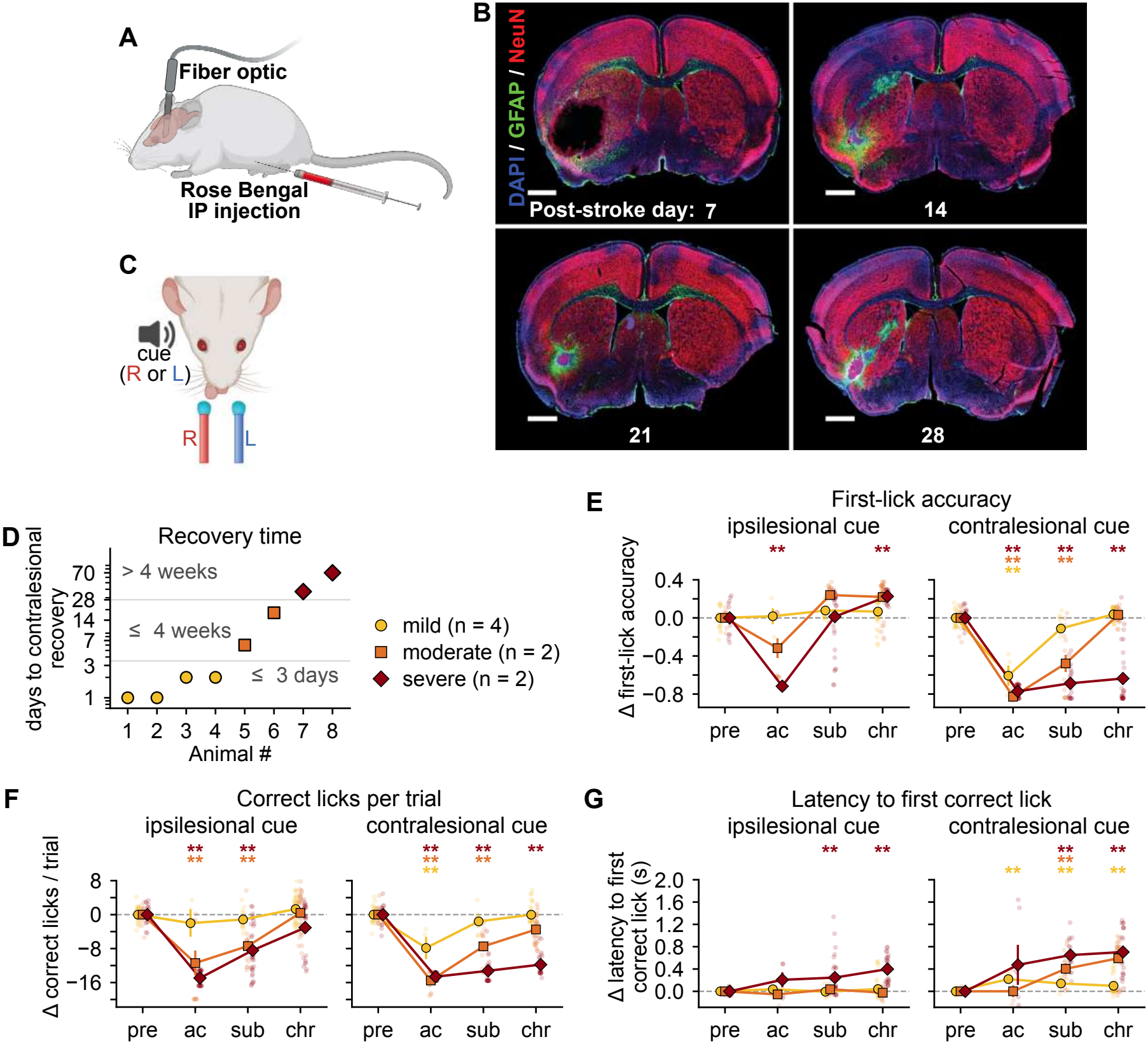
Unilateral VLS stroke produces a graded licking deficit, worse for contralesional than ipsilesional targets, in the two-tone task. Two-tone cohort (n = 8); severity is color-coded (mild, n = 4; moderate, n = 2; severe, n = 2); contralesional, mouse right. (A) Stroke induction by intraperitoneal Rose Bengal followed by 561 nm illumination through a fiber over VLS. (B) Coronal histology on post-stroke days 7, 14, 21, and 28 (DAPI, blue; GFAP, green; NeuN, red), showing early cell death with cavitation evolving to gliosis; scale bars, 1 mm. B shows the qualitative progression of the lesion; display settings were set per section and are not comparable across days (*SI Appendix*, SI Methods). (C) Head-fixed two-tone task; each tone signals reward at the corresponding spout. (D) Severity grade, the days from stroke to the return of correct contralesional licking (at least 50% of the pre-stroke mean; log scale), by animal; mild, ≤ 3 days; moderate, 4 days to 4 weeks; severe, more than 4 weeks. In the severe animals (#7, #8), correct contralesional licking reached 50% only briefly and did not stay there (*SI Appendix*, SI Methods). (E) First-lick accuracy, (F) correct licks per trial, and (G) latency to the first correct lick, on ipsilesional (left) and contralesional (right) cue trials, as change from each animal’s pre-stroke mean, by grade and recovery epoch. Faded points, sessions; markers, mean ± SEM across sessions (display; tests use the animal-weighted bootstrap, Methods); **, change from pre-stroke by session-level test (BH-FDR q < 0.05) and paired nested bootstrap (Methods); †, single-animal test (Methods). pre, pre-stroke; ac, acute; sub, subacute; chr, chronic. A, Created in BioRender. Srikanth, P. (2026) https://BioRender.com/cmfmqqp. C, Created in BioRender. Srikanth, P. (2026) https://BioRender.com/ls0m3lk.

To assess orofacial movement in detail, mice were water-restricted and trained on a head-fixed task in which one of two tones signaled water at a left or a right spout (Fig. 1C; *SI Appendix*, Fig. S2). The task allowed us to elicit many laterally directed licks under controlled conditions. Because each tone was paired with the same spout throughout training, the cue identified the intended direction of each lick, and its onset provided a reference for lick timing. Errors in direction and delays in licking could then be measured against a known target and cued start time. Each 60-minute session contained about 50 trials per side, in cue-reward blocks that alternated with nonreward blocks, and was filmed with four cameras at 250 frames per second. Fiber optic illumination and dye sham procedures did not impair licking (*SI Appendix*, Fig. S3). After stroke, sessions continued until recovery plateaued, and infarct size was measured histologically as ipsilesional relative to contralesional caudoputamen area.

Stroke severity varied widely across animals. From spout contact alone, we graded each animal’s behavioral severity by measuring the time until correct contralesional licking returned to at least 50% of its pre-stroke rate. The animals were categorized into three phenotype severity groups, with recovery of contralesional licking within 3 days (“mild”, n = 4), 4 days to 4 weeks (“moderate”, n = 2), or more than 4 weeks (“severe”, n = 2). In the severe animals, recovery remained incomplete (Fig. 1D, E). These phenotype groups were used for the per-grade statistics in the main figures.

Because animals recovered at different rates, post-stroke sessions were assigned to acute, subacute, and chronic epochs from each animal’s own recovery course rather than by calendar day (Methods; *SI Appendix*, Fig. S4A). Epochs were designed to capture each animal’s maximal deficit (acute), the period in which performance improved (subacute), and the period in which performance had plateaued (chronic). The acute epoch lasted at least one day, and until accuracy on any cue side that had fallen below 25% of baseline recovered above that level; in animals that stopped licking on both sides (#6 and the severe animals), this was the return of ipsilesional licking. Acute epochs spanned post-stroke day 1 in mild animals, days 1-5 in #5, days 1-6 in #6, and days 1-19 in the severe animals. To identify when performance had plateaued, we combined three measures into a recovery index: contralesional first-lick accuracy (whether the first lick went to the correct spout), contralesional correct licks per trial (how many times the animal licked that spout), and cue discriminability (*d*^′^, a signal-detection measure of how well licking followed the cue), each relative to the animal’s pre-stroke baseline. Because these measures recovered at different rates, combining them avoided defining recovery from any single aspect of performance. The chronic epoch began when this index reached a stable plateau, and the sessions between the acute and chronic epochs comprised the subacute epoch.

VLS stroke impaired contralesional more than ipsilesional licking in every behavioral severity grade (Fig. 1E-G; *SI Appendix*, Fig. S4A). This lateralized deficit did not depend on the severity grading; when all eight animals were pooled, contralesional first-lick accuracy and correct licks per trial fell in the acute and subacute epochs, and contralesional correct licks remained reduced chronically, whereas ipsilesional measures changed less (*SI Appendix*, Fig. S5A, B). Mild animals (#1-#4) made incorrect ipsilesional licks on contralesional-cue trials for 1-2 days and showed full recovery, based on correct bilateral spout licking behavior, by days 3-6. Of the moderate animals, #5 lost contralesional licking for about a week while ipsilesional licking was preserved, and #6 lost licking bilaterally, regaining ipsilesional licking after about a week and contralesional licking over weeks 2-5. Severe animals (#7, #8) lost licking bilaterally, regained ipsilesional licking on day 20, and recovered contralesional licking only partially.

Several observations indicated a motor rather than a perceptual or decision deficit. Acutely, contralesional cues often evoked incorrect ipsilesional licks and left the water reward unconsumed on the contralesional spout, indicating preserved cue detection. Before stroke, 91% of incorrect first spout contacts were followed by a correct spout contact (median 0.16 s later), against 24% on contralesional-cue trials in the acute post-stroke period (with about half of these trials from one moderate animal, #5). On some days when licking at one or both spouts was nearly absent, moving the spouts closer to the mouth elicited licking in the three most severely affected animals. Two animals that made almost no licks at the standard spout distance began to lick, mostly to the ipsilesional spout, and one that otherwise licked only ipsilesionally made correct contralesional licks (*SI Appendix*, Fig. S6; examples, not tested statistically). Task engagement appeared at least partially preserved even in animals with severe deficits, and licking appeared limited by the excursion required for spout contact. This dependence on the direction and distance of the target motivated development of a six-position task described below. However, moderate animals also made several-fold more incorrect-spout licks chronically (*SI Appendix*, Fig. S4B), suggesting that a deficit in lateralized choice may contribute in some animals.

The timing of correct licks and the discrimination of cues followed the same lateralized pattern. The first correct lick was delayed on contralesional-cue trials in mild animals in every epoch and in moderate animals subacutely, and on both cue sides in severe animals once licking returned (Fig. 1G). Signal-detection analysis, which separates how well licking followed the cue from a tendency to lick one spout regardless of the cue, showed that *d*^′^ fell and that response bias (criterion) shifted toward the ipsilesional spout. Both measures returned to baseline by the chronic epoch except in severe animals (*SI Appendix*, Fig. S4C, D), and both changes were larger in animals that recovered more slowly (Spearman correlation with days to recovery, false discovery rate q < 0.05; *SI Appendix*, Fig. S5H).

Behavioral severity was related to, but not fully explained by, infarct size. Infarct size scaled with illumination power (2.2-5.0 mW in this cohort; Spearman *ρ* = 0.96; *SI Appendix*, Fig. S1A, D). The severe animals retained only 19-25% of contralesional caudoputamen area ipsilesionally, whereas infarcts in mild (66-86%) and moderate (64-81%) animals overlapped (*SI Appendix*, Fig. S1). Weight loss after stroke was transient and graded with severity (*SI Appendix*, Fig. S1E). Unilateral VLS stroke therefore produced a graded, lateralized deficit in which contralesional licking was more impaired than ipsilesional licking and recovered later, and in which licking appeared limited by movement execution rather than solely by a deficit in perception or motivation.

### Licks are delayed, slower, and deviated ipsilesionally after stroke

Spout contact defines performance on the task but, as a binary measure, does not reveal how the movement kinematics changed. We used video-based behavioral quantification to examine cue-evoked behavior and separate failures to detect or respond to the cue from deficits in initiating, scaling, and directing movements.

We first examined which aspects of behavior were preserved after stroke. Pose tracking of the tongue and jaw [79] (Fig. 2A) showed that trials without spout contact often contained an orofacial movement. Before cue-evoked licking recovered, moderate and severe animals frequently moved the jaw after the cue without protruding the tongue. These jaw-only responses were observed on both cue sides acutely and for longer on contralesional-cue trials (Fig. 2B; *SI Appendix*, Fig. S7A, B). In severe animals during the acute post-stroke epoch, trials without spout contact were almost all jaw-only or no-response trials, whereas the few such trials in mild animals were mostly “incomplete” licks, in which the tongue protruded but did not reach the spout (Fig. 2B). These data indicate that cue responsiveness was largely preserved, but that licking failed in execution. The rhythm of licking was also relatively preserved; pooled across animals, the within-bout inter-lick interval lengthened by about 15 ms in the acute epoch (4 of 5 animals with acute licking) and otherwise changed little, without a consistent pattern across severity grades (*SI Appendix*, Fig. S8E). This modest change is consistent with an intact brainstem rhythm generator and a deficit in triggering and directing its output.

**Figure 2:**
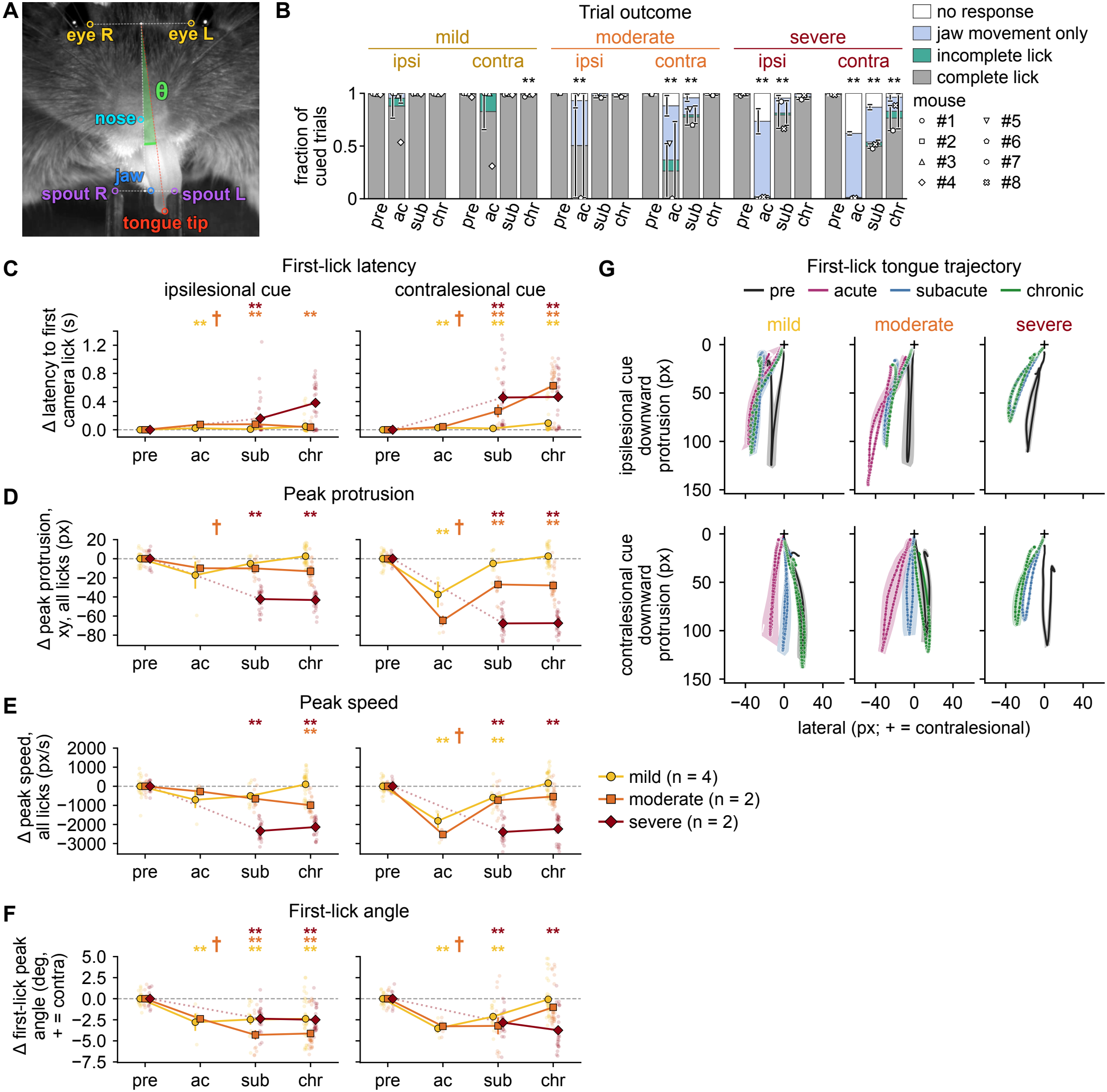
Pose estimation shows later, slower, and ipsilesionally deviated licks after VLS stroke in the two-tone task. Two-tone cohort; colors and statistics as in Fig. 1. (A) Front-camera frame (as filmed, not mirrored) with DeepLabCut keypoints and the tongue angle *θ*, measured at the eye midpoint between the lines to the spout midpoint and to the tongue tip. (B) Outcome of each cued trial (complete lick, incomplete lick, jaw movement only, no response; definitions, *SI Appendix*, Fig. S7A) by grade, cue side, and epoch; bars, mean across animals; whiskers, ±SEM across animals of the cumulative fraction at each class boundary; open markers, each mouse’s complete-lick fraction (shape identifies the mouse, #1-#8); **, outcome distribution differs from the animal’s pre-stroke distribution (within-animal permutation test, FDR q < 0.05; Methods). (C) Latency to the first camera-detected lick, (D) peak protrusion (the 2D [xy] distance of the tongue tip from the mouth in the front camera; px) and (E) peak tongue speed over all licks, and (F) first-lick tongue angle (positive = contralesional), on ipsilesional (left) and contralesional (right) cue trials, as change from pre-stroke; severe animals have no acute values because they made too few licks. (G) Mean first-lick tongue path in the front camera (lateral against protrusion position over the lick phase, from the mouth) by grade, cue side, and epoch; dots, phase bins differing from pre-stroke (cluster-based permutation, FDR q < 0.05; Methods); bands, ± SEM across sessions. pre, pre-stroke; ac, acute; sub, subacute; chr, chronic.

Because behavioral severity grades were assigned based on task performance (i.e., spout contact after the appropriate cue, Fig. 1D), the video measures below describe each grade independently of how it was defined. Across severity grades, the first camera-detected lick was delayed more on contralesional- than on ipsilesional-cue trials (Fig. 2C). In mild animals during the acute epoch, this delay was much smaller than the delay to the first correct spout contact (Fig. 1G), indicating that a component of the spout-contact delay reflected early incomplete licks that missed the spout. Tongue protrusion distance also decreased on contralesional-cue trials in mild animals acutely, in moderate animals subacutely and chronically, and in severe animals on both cue sides through the chronic epoch (Fig. 2D; *SI Appendix*, Fig. S8A-D). Peak lick speed fell in every grade, more for contralesional- than for ipsilesional-cue licks (Fig. 2E). Severe animals contributed no acute kinematic measures because they made too few licks during the acute post-stroke epoch (Methods). These changes in latency, protrusion, and speed did not depend on the severity grading; when all animals were pooled, the first camera-detected lick was delayed on both cue sides throughout the post-stroke period, and licks were shorter and slower in the acute and subacute epochs (*SI Appendix*, Fig. S5D-F). The delay, the decreased protrusion, and the slowing were also larger in animals that recovered more slowly (*SI Appendix*, Fig. S5H).

To assess whether missed or incorrect spout contact licks reflected altered target choice or lick kinematics, we quantified individual lick trajectories. The first lick was deviated ipsilesionally on both ipsilesional- and contralesional-cue trials in every severity grade (Fig. 2F), and its path was displaced ipsilesionally from the first visible frames of tongue protrusion (the “launch” of the lick, Fig. 2G). Pooled across animals, the first-lick deviation was present on both cue sides acutely and subacutely and persisted chronically on ipsilesional-cue trials (*SI Appendix*, Fig. S5G); unlike the delay, protrusion, and speed changes, however, the size of the deviation did not track recovery time (*SI Appendix*, Fig. S5H). The lateral position of the tongue shifted as well, indicating the angle change was not a result of shorter downward protrusion with preserved lateral protrusion (*SI Appendix*, Fig. S9A-D). The incorrect ipsilesional licks after contralesional cues were not consistent with accurately aimed licks to the incorrect target, but part of a general ipsilesional deviation of the tongue trajectory. Averaged over all licks of a trial, the aim deviation was smaller and recovered more completely on ipsilesional- than on contralesional-cue trials (*SI Appendix*, Fig. S9E-G).

Kinematics also separated recovery of the task from recovery of the movement. Chronically, mild animals contacted the cued spout as frequently as before stroke, yet on ipsilesional-cue trials their first lick remained ipsilesionally deviated (three of four mild animals; Fig. 2F), suggesting that task performance recovered at least in part through compensation rather than restoration of the pre-stroke movement [75, 76]. Together, the video measures showed that VLS stroke leads to delayed, slowed, and ipsilesionally deviated licks, with more severe and longer-lasting deficits in animals of higher severity grade.

### The deficit is graded by target direction and distance, and licks are aimed ipsilesionally from movement onset

In the two-tone task, a contralesional cue requires the animal both to select a target and to execute a lick toward it, such that an incorrect or absent ipsilesional lick could reflect an error in either process. To separate execution from choice, and to test the dependence on target distance, we trained a second cohort on a single-spout task (Fig. 3A, n = 4). On each trial a motorized spout moved to one of six positions, in three directions (ipsilesional, middle, contralesional) at two distances from the mouth (near, 2 mm; far, 4 mm), and after a 2-3 s enforced no-lick delay an audio cue was delivered with water reward. With only one target, a failed or misdirected lick would reflect altered motor execution, and the two distances grade the tongue excursion required for reward consumption. In this task, the auditory cue indicated only that water was available and did not convey information about spout position. Epochs were defined based on the far-contralesional hit rate (the fraction of trials with spout contact), the most affected and slowest-recovering measure in this task. The acute epoch comprised the sessions in which this hit rate stayed below 25% of baseline, and the chronic epoch began when it reached a stable plateau (Methods; *SI Appendix*, Fig. S10F).

**Figure 3:**
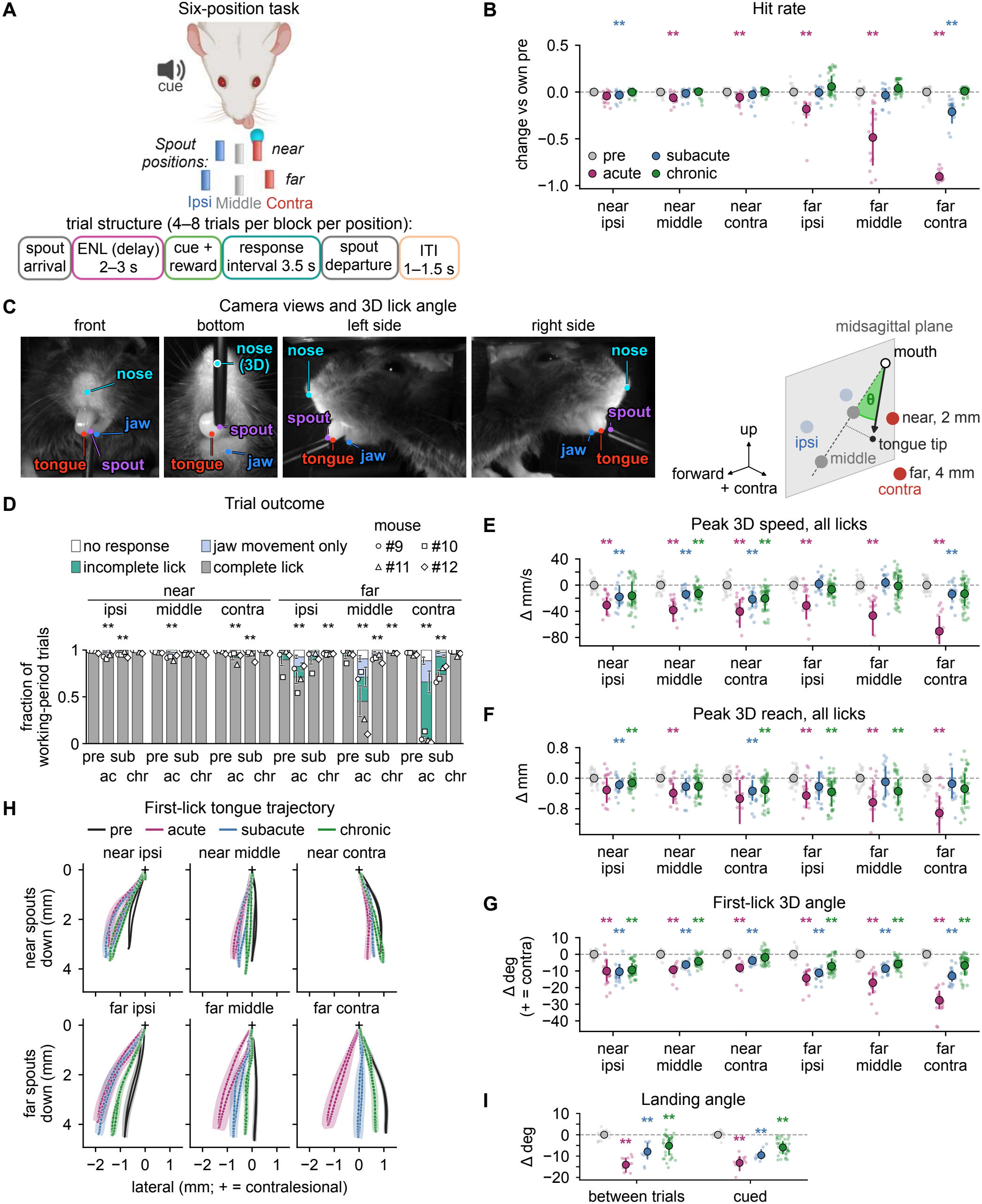
In a six-position task, the deficit is graded by target direction and distance, and licks are slower, shorter, and aimed ipsilesionally from launch. Six-position cohort (n = 4); contralesional, mouse right; epochs are color-coded. (A) Task, with one motorized spout at one of six positions (contralesional, middle, or ipsilesional; near or far); below, trial structure (ENL, enforced no-lick period; ITI, intertrial interval). (B) Hit rate by position. (C) The four synchronized camera views of one pre-stroke lick, with the keypoints used for 3D reconstruction (camera views as filmed, not mirrored as the face maps in Fig. 5 are). Right, *θ*, the 3D lick angle of the tongue tip from the midline plane at peak extension (+ = contralesional), used in G and I and in Fig. 4; unlike the two-tone angle (Fig. 2A), it is not referenced to the eyes. (D) Outcome of each trial by position and epoch (complete lick; incomplete lick; jaw movement only; no response); bars, mean across animals; whiskers, ±SEM across animals of the cumulative fraction at each class boundary; open markers, each mouse’s complete-lick fraction (shape identifies the mouse, #9-#12); **, as in Fig. 2B. (E) Peak 3D tongue speed and (F) peak 3D reach over all licks, and (G) first-lick 3D angle (positive = contralesional), by position. In B and E-G, values are the change from each animal’s pre-stroke mean at the same position; faded points, sessions; markers and bars, paired nested bootstrap estimate and 95% interval; **, significant change from pre-stroke (Methods). (H) Mean 3D first-lick path (lateral against downward position, front view) from the mouth over one lick cycle, for near (top) and far (bottom) spouts, by epoch; dots, phase bins differing from pre-stroke (cluster-based permutation, FDR q < 0.05; Methods); bands, ± SEM across sessions. (I) Landing angle of licks made while the spout was docked between trials (left), relative to each animal’s pre-stroke docked licks after the same previous spout, and of cued first licks at the same spouts (right). n = 3 animals acute and subacute (#9-#11) and 4 chronic (#12’s baseline pools its eight pre-stroke sessions). Faded points, markers, bars and ** as in E-G. pre, pre-stroke; ac, acute; sub, subacute; chr, chronic. A, Created in BioRender. Srikanth, P. (2026) https://BioRender.com/7bse7h8.

VLS stroke reduced the spout contact (hit) rate in a gradient set by both direction and distance (Fig. 3B). In the acute post-stroke period, the far contralesional spout was almost never reached (hit rate 0.94-0.97 before stroke to 0.01-0.13 acutely), the far middle spout was intermediate (0.10-0.77), and the near spout contacts were largely preserved (0.84-0.99). Hit rate recovered to 0.93-1.00 at every position by the chronic recovery phase. Phenotypes were more similar across animals than in the two-tone cohort, and infarct size (ipsilesional caudoputamen 45-82% of contralesional area) did not cleanly order their severity (*SI Appendix*, Fig. S10). Three-dimensional (3D) reconstruction of tongue and jaw keypoints from four synchronized high-speed cameras (Fig. 3C) showed that most far-contralesional missed trials reflected licking attempts that fell short. Acutely, many far-contralesional trials had only “incomplete” licks (with tongue protrusion but no spout contact), whereas near position trials contained nearly all “complete” licks that contacted the spout (Fig. 3D). Before stroke, 88% of camera-detected first licks that missed the spout were followed by a spout-contacting lick within the response window (median 0.17 s later), against 5% in the acute post-stroke epoch at the far contralesional spout. Thus, animals detected the cue and responded, but could not produce a lick that reached the target.

As in the two-tone task, licks were later and slower after VLS stroke in the six-position task. The first lick was delayed acutely at the far spout positions, particularly for the far contralesional target (*SI Appendix*, Fig. S11E), and in both cohorts the delay lay mostly in time to movement initiation rather than in the time from movement onset to the lick (*SI Appendix*, Figs. S8G and S11A). Across all cue-evoked licks, peak lick speed fell acutely at every position, with the largest decrease at the far contralesional spout, and tongue protrusion (“reach”) was reduced at each of the six spout positions in at least one recovery epoch and remained reduced after behavioral recovery at four of them (Fig. 3E, F). The reductions in speed and reach extended across target positions rather than being confined to the contralesional side. The rhythm of licking was again largely preserved; the inter-lick interval was minimally lengthened acutely and had recovered chronically (*SI Appendix*, Fig. S11C, D). The speed and reach of the first lick, in contrast, were relatively spared. First-lick speed fell acutely only at the far positions, and reach only at the far ipsilesional and far middle spouts (*SI Appendix*, Fig. S12A, B).

Because licks with shorter protrusion can be slower than long-protrusion licks even in healthy animals, we related peak speed to lick reach in order to separate motor slowing from reduced reach alone. After stroke, licks were slower than their reach predicted. Relative to each animal’s pre-stroke relationship between peak lick speed and protrusion, speed fell for every target direction acutely and had largely recovered by the subacute epoch (*SI Appendix*, Fig. S12E). In the two-tone cohort, this residual slowing was clearest in severe animals, whose licks remained slower than reach predicted through the chronic epoch (*SI Appendix*, Fig. S8H).

If a single process set the timing, speed, rhythm, and aim of licks, stroke should perturb these features together and they should recover together. Instead, speed and aim followed opposite courses across a licking bout. In both cohorts, the first lick in the bout had the greatest aim deviation, whereas slowing was more pronounced for later licks of a bout. In the six-position cohort, slowing affected the first licks acutely, but in later epochs it was confined to later licks (*SI Appendix*, Fig. S13G). Within trials of at least 10 licks, licks 6-10 were slower than licks 1-5 subacutely and chronically (*SI Appendix*, Fig. S13J). In severe two-tone animals, slowing was present from the first lick and deepened over the first five licks (*SI Appendix*, Fig. S13A).

Lick aim showed the reverse pattern, with the largest deviation on the initial licks of a bout in the six-position cohort (*SI Appendix*, Fig. S13I). Within trials of at least 10 licks, licks 2-5 were less ipsilesionally deviated than the first lick in every epoch and in all four animals (relative to the same lick-ordered metrics before stroke); later licks did not improve further (*SI Appendix*, Fig. S13K). In the two-tone cohort, the aim deviation improved during a licking bout most clearly on ipsilesional-cue trials, returning to near baseline by lick ∼10 in every grade subacutely (*SI Appendix*, Fig. S13C, F). The vigor, aim, and rhythm of licking were affected to different degrees and recovered along different courses after VLS stroke, suggesting that vigor, aim, and rhythm are set by at least partially divergent neural processes.

The recovery of hit rate concealed a lasting change in lick aim. The first-lick angle shifted ipsilesionally at all six targets acutely, with the largest shift at the far contralesional spout and a gradient across direction and distance (Fig. 3G, Movie S1). The shift diminished but persisted into the chronic epoch at five of six target positions, when hit rate had recovered at every position. Averaged over all licks, the angle was likewise shifted ipsilesionally at five of six positions acutely and at four chronically (*SI Appendix*, Fig. S14A). 3D tongue paths were displaced ipsilesionally from mouth emergence and did not bend back toward the target (Fig. 3H; *SI Appendix*, Fig. S14B, C), and the angle remained ipsilesionally offset across the whole lick (*SI Appendix*, Fig. S14D, E). The bias was not specific to aiming at a target. Licks made during the intertrial interval, while the spout was docked, landed ipsilesionally of their pre-stroke direction in every epoch, and recovered with a similar time course as cued licks (Fig. 3I).

Thus, with target choice removed, VLS stroke led to decreased lick velocity, impaired tongue protrusion, and ipsilesional deviation from lick onset (particularly for distant contralesional targets), and the ipsilesional aim bias outlasted the recovery of task success.

### Ipsilesional aim bias is only partly corrected across licks and between sessions

Because the ipsilesional aim bias outlasted the recovery of task success, we examined the process of aim recovery. In both cohorts, first-lick aim improved as task success returned, but incompletely. In the two-tone cohort, contralesional-cue aim recovered together with accuracy (positive Spearman correlation in all eight animals; Fig. 4A). In mild and moderate animals, sessions in which accuracy had returned to at least 90% of pre-stroke showed no residual deviation on contralesional-cue trials, whereas in severe animals, whose accuracy did not stably recover, licks remained deviated (Figs. 2F and 4A). Recovered animals nevertheless retained an ipsilesional deviation on ipsilesional-cue trials (Fig. 2F). In the six-position cohort, far-contralesional aim also improved as hit rate recovered, but remained ipsilesionally deviated even in sessions in which hit rate had returned to at least 90% of pre-stroke (Fig. 4B).

**Figure 4:**
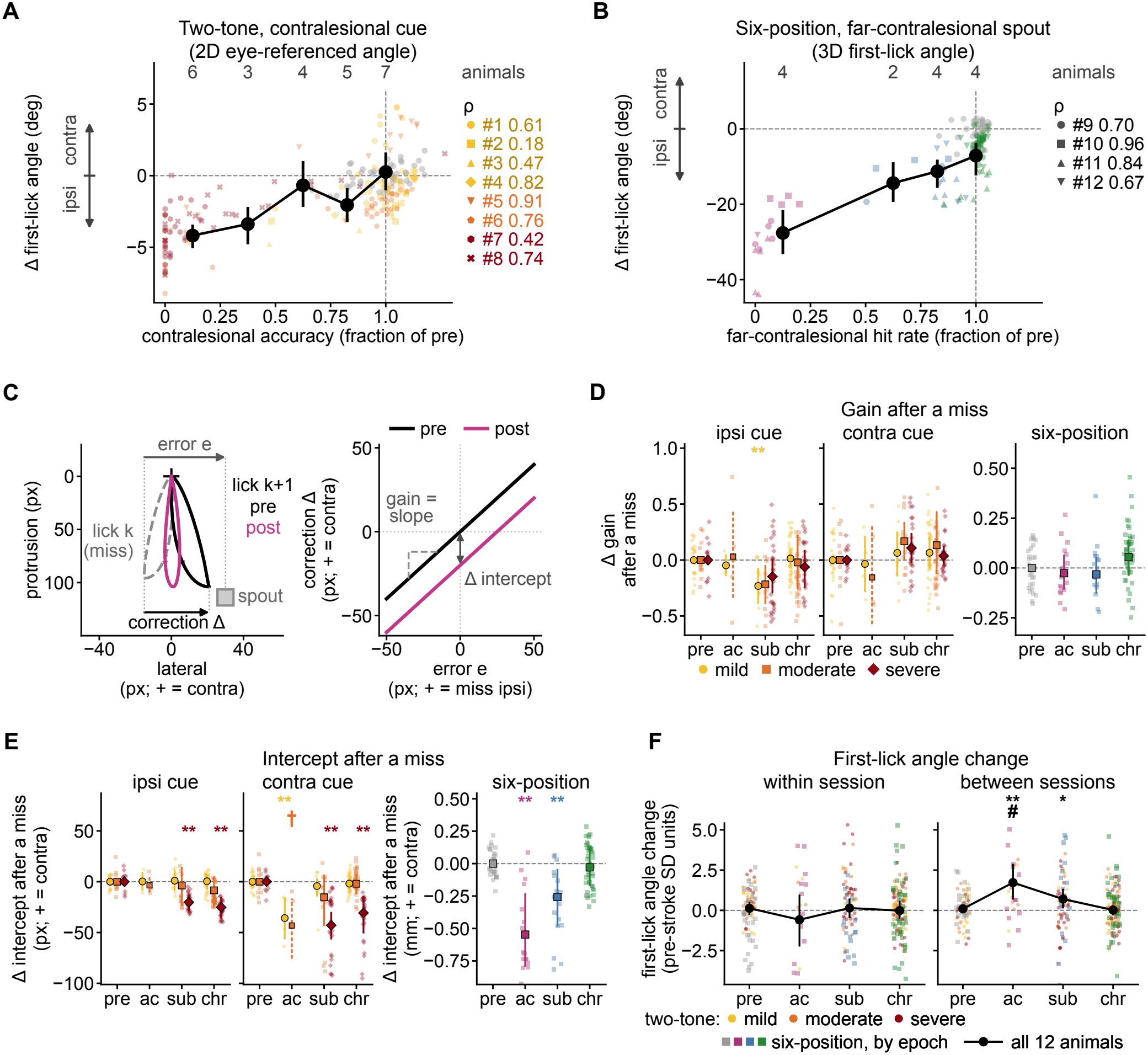
Task success recovers while an ipsilesional aim bias persists, only partly corrected across licks and between sessions. (A) Two-tone cohort, change in contralesional-cue first-lick angle from pre-stroke (2D eye-referenced angle; positive, contralesional) against contralesional first-lick accuracy (fraction of pre-stroke). Faded points, sessions (shape, animal; color, grade; gray, pre-stroke). Post-stroke sessions were grouped by accuracy (0 to 0.25, 0.25 to 0.5, 0.5 to 0.75, 0.75 to 0.9, and at least 0.9 of pre-stroke); black, mean of animal means with the 95% nested bootstrap interval (animals, then sessions); numbers, animals per group; key, Spearman *ρ* per animal over post-stroke sessions. (B) Six-position cohort, change in far-contralesional first-lick angle (3D angle at the extension peak) against far-contralesional hit rate, shown as in A (color, epoch; no session fell between 0.25 and 0.5). (C) Schematic of correction across licks. Left, tongue-tip paths of a miss (lick *k*, dashed gray) and of the next lick before stroke (black) and after stroke (pink); the error *e* is the lateral distance from the miss to the pre-stroke hit position, and the correction Δ is the next lick’s lateral movement back toward the target. Right, correction Δ against error *e*; the gain is the slope and the intercept is Δ at *e* = 0; with unchanged gain, an intercept shift is a constant offset at every error (data, *SI Appendix*, Fig. S15F, G). Illustrative values. (D) Change in correction gain after a miss (slope of the next lick’s lateral correction on the miss’s error from the pre-stroke hit position, sign reversed; 1 = back on target) and (E) in the intercept of the same fit (correction at zero error; + = contralesional), for two-tone ipsilesional and contralesional cues by grade (circles, mild; squares, moderate; diamonds, severe; E in px) and for six-position, all spouts (squares, epoch colors; E in mm). Faded points, sessions; markers and bars, paired animal-weighted nested bootstrap estimate and 95% confidence interval (CI); small marker with dashed CI, #5 only. **, session-level Mann-Whitney U test with BH-FDR q < 0.05 (Methods) and bootstrap interval excluding 0; †, one animal (session rank test q < 0.05 and within-animal CI excluding 0). Gains after hits and the fitted lines are in *SI Appendix*, Fig. S15F, G, J, K. (F) Change in first-lick angle within sessions (late minus early third of first licks) and between consecutive sessions, in units of each animal’s pre-stroke between-session SD; circles, two-tone (contralesional cue; grade colors); squares, six-position (far contralesional spout; epoch colors); black, mean of all 12 animals (acute, 9) and 95% nested bootstrap interval; the between-session change improved in 8 of 9 animals acutely and 10 of 12 subacutely. *, interval of the change from pre-stroke excludes 0; **, also BH-FDR q < 0.05 across the nine cells; #, between-session change exceeds within-session change. Per-cohort versions in degrees are in *SI Appendix*, Fig. S15M, N. pre, pre-stroke; ac, acute; sub, subacute; chr, chronic.

Aim and task success were more closely coupled in the two-tone task than in the six-position task, which may partly reflect differences in task design. In the two-tone task, a first lick deviated ipsilesionally after a contralesional cue may land on the ipsilesional spout, an alternative target, and is then counted as an error, whereas in the six-position task the animal licks a single spout and can reach it with later licks despite a deviated first lick. The first-lick angle was also measured differently in the two tasks (2D eye-referenced versus 3D). In both tasks, task success returned without a full restoration of the pre-stroke lick angle.

Aim could recover in several ways: by improving lick trajectory from onset, by correcting more during a lick once it is under way, by correcting more from one lick to the next, or through practice within or between sessions. To separate the first two, we analyzed the lick launch direction (the first 12 ms of protrusion) and endpoint. In both cohorts, the error in launch direction carried through to the endpoint (*SI Appendix*, Fig. S15A-D), and in the six-position cohort, in which correction within a lick could be measured in 3D, within-lick correction did not increase after stroke (*SI Appendix*, Fig. S15E). Lick angle at launch improved during recovery, leaving only a small residual deviation at the lick endpoint (*SI Appendix*, Fig. S15B, D).

The tracking also resolved how animals adjusted aim from one lick to the next. For each lick that missed the spout (a miss), we measured its “error”, the lateral distance between where the lick landed and where the animal’s licks had contacted that spout before stroke (the pre-stroke hit position), and the next lick’s “correction”, the distance the subsequent lick moved back toward that position (Fig. 4C). Before stroke, a missed lick was followed by a correction proportional to its error in every animal of both cohorts, with the next lick correcting about half of the error on average (*SI Appendix*, Fig. S15F, G). Lick-by-lick error correction was thus a feature of normal licking. After stroke, larger errors were still followed by larger corrections, and the slope relating correction to error (the gain) was unchanged in both cohorts, except for a modest decrease after ipsilesional misses in mild two-tone animals subacutely (Fig. 4D). The size of the correction at a given error was, however, reduced after stroke. We measured this reduction as a change in the intercept of the line relating correction to error (Fig. 4C). Because the gain was unchanged, a change in intercept is a constant offset, such that at every error size the next lick landed farther ipsilesional than it would have before stroke. The intercept shifted ipsilesionally (a smaller correction after licks that missed ipsilesionally of the target) in mild two-tone animals acutely, in severe animals subacutely and chronically, and in the six-position cohort acutely and subacutely (Fig. 4E; *SI Appendix*, Fig. S15H, I). Corrections after licks that contacted the spout were also smaller, as the next lick moved less toward the animal’s pre-stroke contact position and instead repeated more of the previous lick’s error (*SI Appendix*, Fig. S15J, K).

We next examined whether aim improved with practice within a session or between sessions. Pooled across both cohorts and expressed in units of each animal’s pre-stroke variability, the first-lick angle improved from one session to the next in the acute epoch and, less strongly, in the subacute epoch (Fig. 4F; *SI Appendix*, Fig. S15L-N). In contrast, the change in first-lick angle within a session did not differ from the pre-stroke within-session change. A direct comparison of the end of one session with the beginning of the next gave the same pattern, as the first-lick angle improved across the gap between sessions when the acute and subacute epochs were combined (*SI Appendix*, Fig. S15L, O and SI Methods). Acute improvement was carried mainly by the six-position cohort, with the two-tone cohort changing in the same direction (*SI Appendix*, Fig. S15M, N; individual animals, Fig. S15P, Q).

In summary, aim did not recover through more trajectory correction during each lick or through larger corrections from lick to lick. Instead, licks were launched in a progressively more accurate direction as animals recovered, and this improvement occurred from one session to the next but not within sessions, consistent with offline recovery.

### Whole-face movement reorganizes after stroke

To assess how movement of the rest of the face was affected by VLS stroke, we applied face-rhythm [82] in the six-position cohort. Face-rhythm tracks a dense grid of points on the face and decomposes their motion into components, each defined by a spatial factor (what parts of the face move), a spectral factor (the frequency of rhythmic movement), and a temporal factor (the amplitude of movement over time) (Fig. 5A). This analysis revealed lateralized deficits in many aspects of facial movements. During successful licks to the far contralesional spout (the most impaired licking target), the contralesional face moved less and the ipsilesional face more (Fig. 5B). Reduced contralesional face movement was also detected across all post-cue licks (*SI Appendix*, Fig. S16A, B), and in comparisons of post-stroke licks at the far spouts to angle-matched pre-stroke licks (*SI Appendix*, Fig. S16C). These results indicate that the change in facial movement pattern was not merely a consequence of altered licking aim.

**Figure 5:**
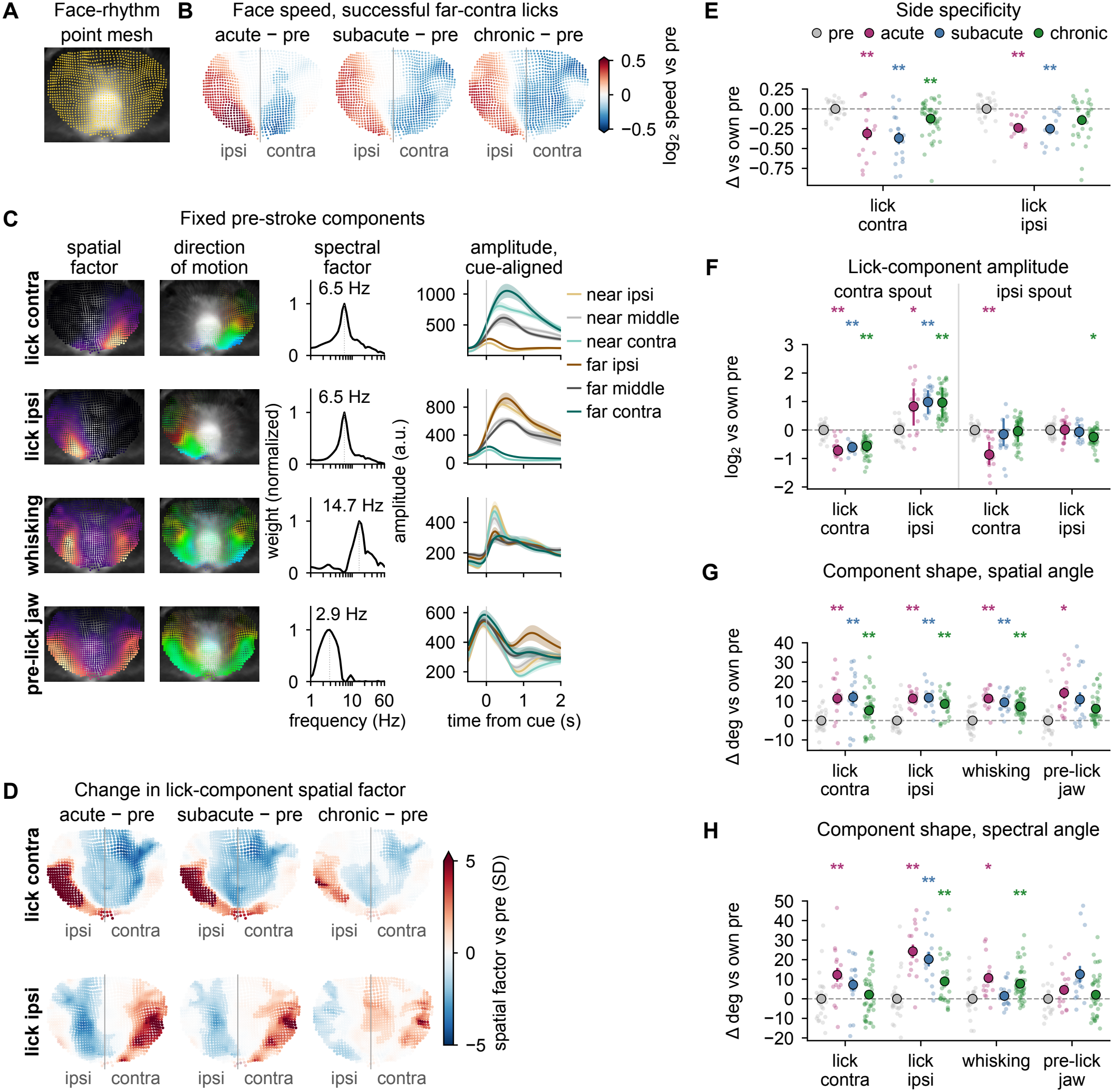
After stroke, successful contralesional licks recruit the ipsilesional lick pattern. Six-position cohort; epochs are color-coded as in Fig. 3. Face images and maps are mirrored such that the ipsilesional side is on the left. (A) Face-rhythm point mesh. (B) Face movement speed per point around each successful lick (spout contact; −0.1 to +0.2 s; *SI Appendix*, SI Methods) at the far contralesional spout, each epoch minus pre-stroke (log_2_ ratio, mean of animals; acute, three animals, because #12 made one acute successful lick); color scale, −0.5 to 0.5 log_2_; points outside permutation clusters (p < 0.05) are faded. (C) Four of twelve fixed pre-stroke components (contralesional lick, ipsilesional lick, whisking, pre-lick jaw), showing spatial factor, direction of motion, spectral factor, and temporal amplitude after the cue by spout position; all twelve are in *SI Appendix*, Fig. S17. Amplitude traces rise before movement onset because of the spectral window (*SI Appendix*, SI Methods); face-mesh point speed shows no movement before the cue. (D) Change in the spatial factor of each lick component, in units of the animal’s pre-stroke session SD (that is, z-scored to the animal’s pre-stroke sessions); points outside permutation clusters (p < 0.05) are faded. (E) Side specificity of each lick component (its resemblance to face movement for licks to its own side minus the opposite side), change from pre-stroke; lower, less side-specific; markers, mean ± SEM across sessions (display; Methods); * and **, Holm-corrected p < 0.05 and < 0.01 against within-animal shuffles of session labels. (F) Peak expression of the contralesional and ipsilesional lick components on contralesional- and ipsilesional-spout trials with a spout contact (log_2_ relative to pre-stroke); markers, paired bootstrap estimate with 95% interval; *, interval excludes 0; **, also after Holm correction. (G) Shape of the four components in C in each post-stroke session, measured as the spatial angle between the session’s matched component and the animal’s own pre-stroke mean component, change from pre-stroke (degrees; Methods); faded points, sessions; markers, mean ± SEM across sessions; * and **, as in E. (H) As G, for the spectral angle.

Twelve behavioral face-rhythm components consistently captured rhythmic licking with contralesional or ipsilesional laterality, whisking, and jaw and nose movements (Fig. 5C; *SI Appendix*, Fig. S17). When components were fit to each session, licking movements became less lateralized after stroke. During the contralesional lick pattern, movement decreased in the contralesional midface and increased in the ipsilesional jaw, and the ipsilesional lick pattern changed in the opposite direction (Fig. 5D, E).

To compare the expression of one consistent set of orofacial movements across animals and epochs, we described movements across all sessions using one fixed set of components fit to the pre-stroke sessions of all four animals. During successful licks with spout contact, the contralesional lick component amplitude fell acutely on licks to both sides and remained reduced on contralesional licks chronically (Fig. 5F). The ipsilesional lick component amplitude grew on contralesional-spout licks in every epoch, but not on ipsilesional-spout licks (Fig. 5F). Because the components were fixed, this analysis describes the behavioral change as a re-weighting of movements the animal made before stroke rather than a new movement pattern. In the session-by-session fits (Fig. 5D), the ipsilesional lick component also showed altered spectral factors (the contralesional component only acutely). Among non-licking components, whisking changed in spatial and spectral factors, and the pre-lick jaw component showed altered spatial factors (Fig. 5G, H), indicating that the analysis captured changes in orofacial movements beyond licking.

Overall, face-rhythm analysis showed that behavioral recovery coexisted with a face that moved differently. VLS stroke led to decreased contralesional and increased ipsilesional face movement during contralesional licking, produced a less lateralized lick pattern, and changed the execution of whisking and jaw movement patterns.

### Orofacial movement falls transiently and lateralized failure states increase, without a consistent effect on locomotion

To assess how VLS stroke affects behavior beyond the kinematics of cued licks, we measured overall orofacial movement, inferred behavioral states from trial outcomes, and recorded locomotion on a passive treadmill. Orofacial movement, measured as motion energy from tracked face keypoints, and in the six-position cohort also from the face-rhythm mesh, fell acutely during and between trials and recovered chronically (*SI Appendix*, Fig. S18A, B). To describe how behavioral states changed after stroke, we fit a generalized linear model combined with a hidden Markov model (GLM-HMM) [91, 92] to trial outcomes classified as correct-spout, wrong-spout, incomplete-lick, jaw-only, or no-response trials. The number of states (five in the two-tone and seven in the six-position cohort) was the largest at which each state had a distinct pattern of trial outcomes. Beyond these numbers, additional states only subdivided an existing state, cross-validated likelihood increased up to eight states without a peak, and the main changes were robust to the number of states (*SI Appendix*, SI Methods). In the two-tone cohort, two behavioral states captured the lateralized deficit. In both, ipsilesional cues were answered correctly, whereas contralesional cues drew a wrong-spout lick in one state (“wrong side”) and a failed attempt in the other (“failed attempts”). Both states became more common after stroke (*SI Appendix*, Fig. S18C-I). In the six-position cohort, which has a single target, an “incomplete licks” state rose acutely in all four animals. A “near only” state, in which licks reached the near spouts but mostly failed at all three far spouts, also rose acutely. In these states, animals still licked correctly to ipsilesional cues (two-tone) and contacted the near spouts (six-position), indicating that the failures were selective rather than a general loss of responding.

Animals also switched between behavioral states more often within a session after stroke (*SI Appendix*, Fig. S18E). In both cohorts a “not licking” state, consisting of jaw-only and no-response trials, rose acutely. Because this “not licking” state held most of the jaw-only trials, the model could not distinguish disengagement from failed attempts without tongue protrusion. However, the other failure states combined correct licking with incomplete or misdirected licking in a pattern graded by target side and distance, indicating that the licking deficits were not explained by disengagement alone.

Locomotion, assessed grossly from the direction and speed of treadmill movement during both tasks, was largely spared. Running (bouts per minute, time spent running, and mean forward speed) was persistently reduced only in the severe two-tone animals, whose infarcts were the largest and included dorsal striatum, and was largely unchanged otherwise in both cohorts (*SI Appendix*, Fig. S19). Together, these analyses showed that beyond cued licking, VLS stroke transiently reduced orofacial movement and increased lateralized failure states, while sparing locomotion except after the largest infarcts.

### Videofluoroscopy reveals severity-graded swallowing impairment

Because the clinical morbidity of subcortical stroke is dominated by dysphagia, we also performed videofluoroscopic swallow studies (VFSS) with barium contrast in head-fixed mice before and acutely after VLS stroke. A U-Net convolutional neural network was used to segment the contrast bolus (Fig. 6A), and swallows were detected as bolus entry into the esophagus (Fig. 6B; Methods). Stroke behavioral severity was classified by post-stroke lick rate as severe (below 25% of the pre-stroke rate; n = 5) or mild (all others; n = 3; Methods). Because severe animals were defined by a low post-stroke lick rate, their reduced licking, and in part their reduced swallowing rate, follow from the grouping, whereas pharyngeal dwell, licks per swallow, bolus size, and esophageal transit are measured per swallow and do not depend on how often the animal licked.

**Figure 6:**
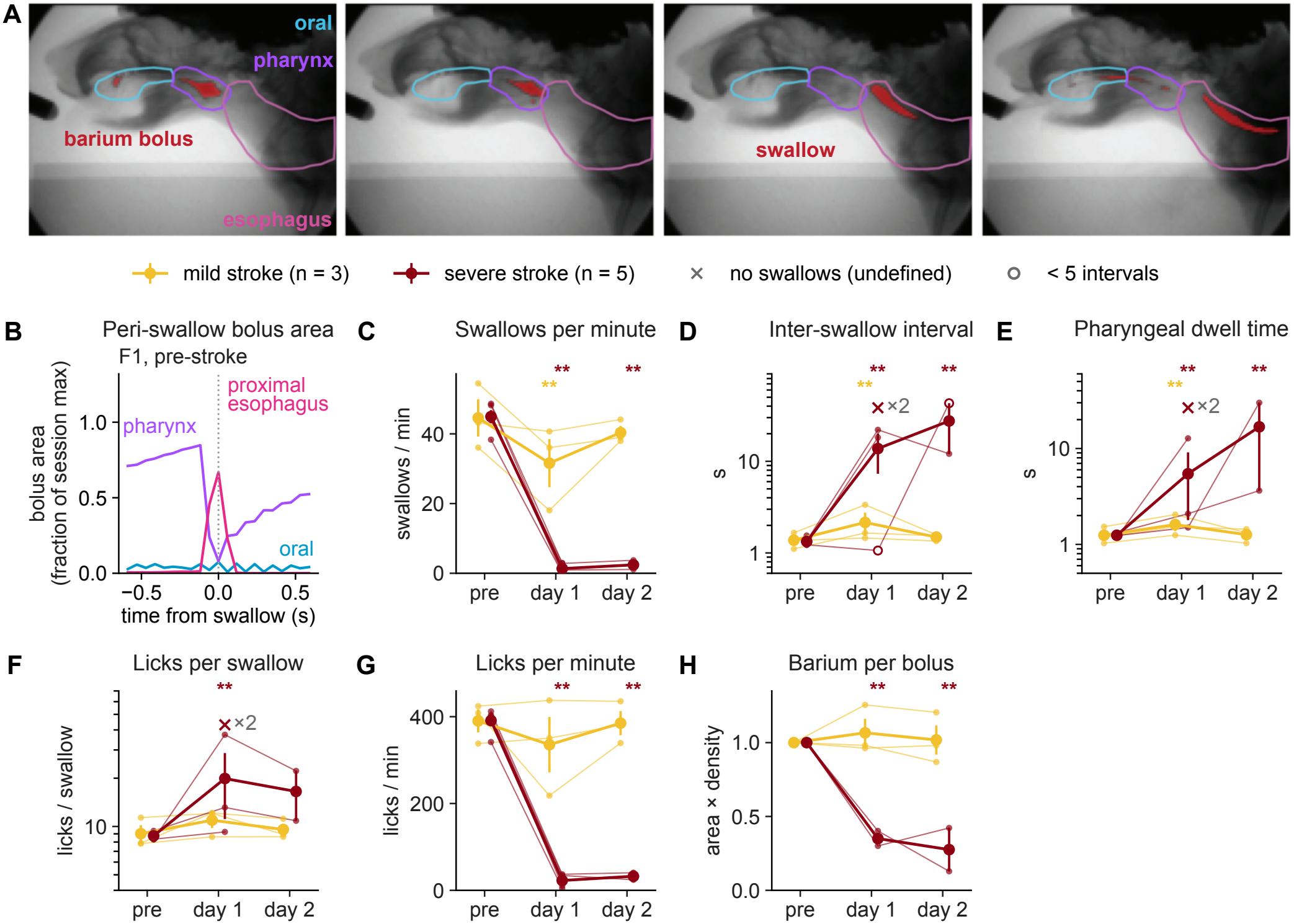
Videofluoroscopic swallow studies (VFSS) reveal severity-graded swallowing impairment after VLS stroke. Separate cohort; mild stroke, gold (n = 3); severe stroke, red (n = 5). (A) Videofluoroscopic frames spanning one swallow, with the segmented barium bolus (red) and the oral (blue), pharyngeal (purple), and esophageal (pink) regions. (B) Bolus area in each region around each swallow in one pre-stroke session (93 swallows), aligned on bolus entry into the esophagus (t = 0); mean ± SEM across swallows. (C) Swallows per minute, (D) inter-swallow interval, (E) pharyngeal dwell time before each swallow, (F) licks per swallow, (G) licks per minute, and (H) barium per bolus (bolus area × density, fold change from pre-stroke; the size of the swallowed bolus), before stroke and on post-stroke days 1 and 2. Thin lines, animals; thick markers, group mean ± SEM across animals; ×, no swallows (F4 and F5, day 1); F4-F6 met a humane endpoint and have no day-2 session; hollow, fewer than 5 intervals. ** (colored by group), change from pre-stroke (linear mixed-effects model on within-animal fold change, BH-FDR q < 0.05; Methods).

After mild stroke, animals continued to lick and swallow, but swallows per minute fell, the interswallow interval lengthened modestly, and the bolus dwelled longer in the pharynx before each swallow on day 1 (Fig. 6C-E). Licks per swallow and lick rate did not change significantly (Fig. 6F, G). Swallow mechanics appeared normal, with unchanged bolus size and proximal esophageal transit (Fig. 6H; *SI Appendix*, Fig. S20B-D), and every measure returned to baseline by day 2. Severe stroke produced a qualitatively different picture (Movie S2). Despite barium being dispensed onto the front of the mouth, licking and swallowing nearly ceased on day 1 and remained suppressed on day 2, and two of five animals produced no swallows on day 1 (Fig. 6C; “×” in D-F). Three of the five severe animals met a humane endpoint after the day-1 session, such that day-2 values in this group come from the remaining two animals. The swallows that occurred were widely spaced, followed seconds of pharyngeal dwell, required more licks, and moved smaller boluses with slower proximal esophageal transit (Fig. 6C-H; *SI Appendix*, Fig. S20D). This combination suggests both oral-phase dysfunction that limits transit of the bolus into the pharynx and impaired triggering of the pharyngeal swallow. No overt aspiration was observed.

As in the licking cohorts, infarct size only partly ordered swallowing severity. The smallest infarcts resulted in a mild deficit and the largest in a severe deficit, but among three animals with moderately sized infarcts, striatal tissue loss did not clearly order severity (*SI Appendix*, Fig. S21), and infarct size at a given illumination power varied considerably across cohorts (*SI Appendix*, Fig. S22).

Thus, VLS stroke produced a severity-graded swallowing phenotype, from transient inefficiency after mild stroke to near-complete dysphagia with prolonged pharyngeal dwell after severe stroke, reproducing core features of dysphagia after basal ganglia and internal capsule strokes in patients [24, 26, 27].

### Chronic gliosis extends from the infarct into VLS output nuclei and the thalamus

To relate the observed orofacial motor deficits to the circuits that pass through or arise in the VLS, we overlaid the common infarct region of interest on the Allen Mouse Brain Connectivity Atlas and MouseLight single-neuron reconstructions [53, 93–95] (Fig. 7A; *SI Appendix*, Figs. S23 and S24). About half of the reconstructed pyramidal tract neurons of tjM1, ALM, and the mouth region of primary somatosensory cortex send axons into this region, mostly as collaterals, and the descending trunks of a minority pass through it en route through the internal capsule to brainstem targets (*SI Appendix*, Figs. S23 and S24). Cortical, thalamic, and midbrain inputs to the region are summarized in *SI Appendix*, Fig. S25; the strongest thalamic inputs include those from the parafascicular, centromedian, and mediodorsal nuclei, in which gliosis developed (see below). VLS striatal projection neurons send axons to the external globus pallidus (GPe), entopeduncular nucleus (EP), and substantia nigra pars reticulata (SNr), and the indirect pathway reaches the subthalamic nucleus (STN) through GPe [62, 64, 65, 96, 97]. Gliosis followed both pathways, with 1.5- to 2.2-fold higher GFAP immunoreactivity ipsilesionally along the internal capsule and cerebral peduncle and in GPe, EP, SNr, and STN in every group of animals, whereas tjM1 did not differ from the homologous contralesional cortex (Fig. 7B, C; *SI Appendix*, Fig. S26).

**Figure 7:**
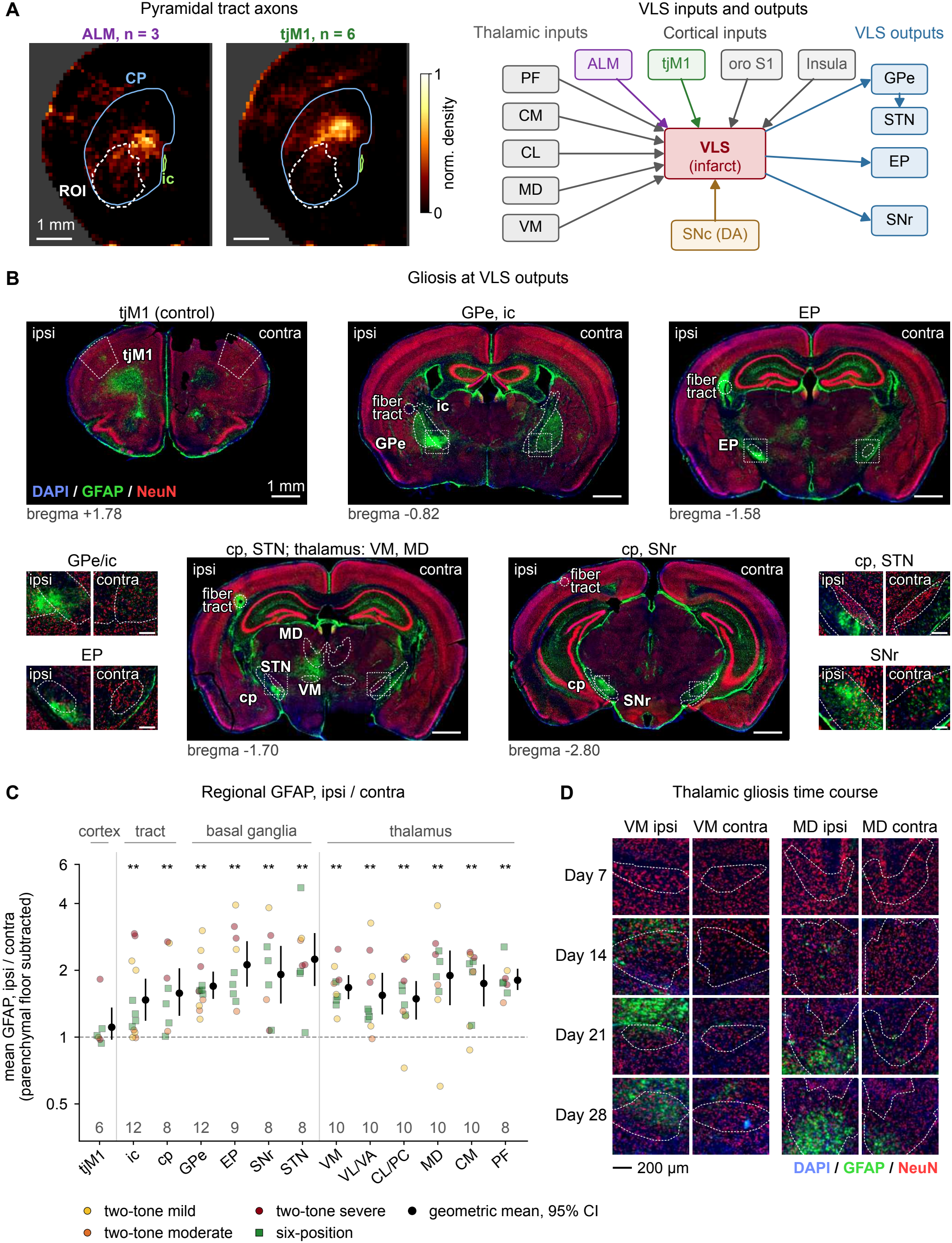
Chronic gliosis follows the descending tract, the VLS output nuclei, and thalamic nuclei connected to the VLS. (A) Left, layer 5 pyramidal tract axons from ALM (n = 3 experiments) and tjM1 (n = 6) in the Allen Mouse Brain Connectivity Atlas at about bregma +0.3 mm, through the common infarct region (dashed; *SI Appendix*, Fig. S23); blue, caudoputamen; green, ic. Right, schematic of the cortical, thalamic, and dopaminergic inputs to the VLS and its outputs (GPe, EP, SNr, and the STN, reached through GPe). (B) Moderate animal #6 (day 71), DAPI (blue), GFAP (green), and NeuN (red), ipsilesional hemisphere at left, showing tjM1 (control), GPe and ic, EP, cp and subthalamic nucleus (STN) with thalamic VM and MD, and cp and SNr (this section was mounted with the lesion on the right and is shown mirrored); dashed outlines, the atlas plate drawing registered separately to each hemisphere (Methods); dotted circles, fiber tracts. Insets, ipsilesional and contralesional fields at the same GFAP display range; Six-position animal #11 is shown in *SI Appendix*, Figs. S26 and S27E, F. Scale bars, 1 mm (sections); inset scale bars, 200 *µ*m (GPe/ic, EP, and cp, STN) and 100 *µ*m (SNr). (C) Ipsilesional/contralesional GFAP per animal and region (log scale); circles, two-tone animals colored by grade; squares, six-position animals; black, geometric mean and bootstrap 95% CI; n per region below the points; **, animal-level bootstrap interval of the ratio excludes 1 and Wilcoxon signed-rank q < 0.05, BH-FDR across the 13 regions (Methods). (D) Time course in a separate cohort (one mouse per day), DAPI, GFAP, and NeuN in ipsilesional and contralesional VM and MD, with GFAP shown at one gain for all days. Scale bar, 200 *µ*m. ALM, anterolateral motor cortex; tjM1, tongue-jaw primary motor cortex; oro S1, orofacial primary somatosensory cortex; SNc, substantia nigra pars compacta; DA, dopamine; GPe, external globus pallidus; EP, entopeduncular nucleus; SNr, substantia nigra pars reticulata; ic, internal capsule; cp, cerebral peduncle; STN, subthalamic nucleus; VM, ventromedial; VL/VA, ventrolateral and ventral anterior; CL/PC, central lateral and paracentral; MD, mediodorsal; CM, centromedian; PF, parafascicular nucleus.

Gliosis also extended into several ipsilesional thalamic nuclei (ventromedial, ventrolateral/ventral anterior, central lateral/paracentral, mediodorsal, centromedian, and parafascicular; 1.5- to 1.9-fold GFAP immunoreactivity; Fig. 7B-D; *SI Appendix*, Fig. S27A-F). Thalamic gliosis was greatest in the two-tone animals with a severe phenotype, which also had the clearest neuronal loss (*SI Appendix*, Fig. S27C, D, G). In a separate time-course cohort, thalamic gliosis was absent at day 7, was present from day 14 on in the ventral motor, centromedian, and parafascicular nuclei, and emerged by day 21 in the mediodorsal and central lateral/paracentral nuclei (Fig. 7D; *SI Appendix*, Fig. S27H, I). These thalamic nuclei are anatomically linked to the VLS; several project to the VLS, and thalamocortical axons from the ventral motor thalamus cross the striatum (*SI Appendix*, Fig. S25).

Thus, VLS infarcts produced delayed gliosis along the descending motor tract, in the basal ganglia output nuclei, and in thalamic nuclei that project to or travel through the VLS, indicating secondary changes in connected structures beyond the infarct itself.

## Discussion

We established a targeted photothrombotic stroke of the ventrolateral striatum (VLS) in mice and showed that it produced a graded, lateralized orofacial motor deficit that extended from licking to swallowing. We also developed an analysis framework that combines three-dimensional tongue tracking, decomposition of whole-face movement, and automated analysis of videofluoroscopy. This approach adds to subcortical stroke models [32, 34, 36–39] and extends prior studies of post-stroke licking and dysphagia after middle cerebral artery occlusion or cortical infarcts [40–45]. The model addresses two imbalances in preclinical stroke research, namely the predominance of cortical over subcortical lesions [7–9], and of studying recovery of forelimb over cranial motor functions.

### A deficit of movement execution

The orofacial motor deficit observed after VLS stroke was primarily one of execution rather than target selection. Incorrect ipsilesional licks after a contralesional cue were rarely followed by corrected licks, the deficit persisted when only one target was presented, and animals attempted to lick after the cue, with jaw movements and licks that fell short of or deviated from the target. This motor deficit was graded by contralesional target direction and distance, and licks became later, slower, and shorter, consistent with a role of the lateral striatum in movement vigor [98–101], kinematics [102], and modulation of licking [63–65], and with VLS population activity that covaries with lick target position [103]. That the most affected animals acutely stopped licking toward either side and nearly stopped swallowing after a unilateral lesion was unexpected. Ipsilesional licking returned well before contralesional licking, suggesting that a large infarct may transiently disrupt neural activity needed for general lick initiation, to which diaschisis or the thalamic injury may contribute.

The most persistent abnormality was not whether licks reached their target but where they were aimed. The ipsilesional aim bias was present from the onset of each lick and carried through to the lick endpoint, and licks made with no target present carried the same bias, arguing against a task-specific deficit. The residual bias resembles the ipsilateral bias in lick direction produced by unilateral silencing of ALM [50, 51], consistent with a chronically weakened output of the lesioned hemisphere’s orofacial motor network.

### Recovery of task success versus movement kinematics

Recovery of tongue aim paralleled the recovery of targeted movements described in patients. In human reaching, the direction in which a movement is launched is among the most sensitive markers of impairment after stroke [104], and it can be separated from corrections made during the movement and from adjustments made between movements. Here, we found that the kinematic deficit was in misdirected aim upon movement onset, and neither correction within a lick nor correction across licks grew to offset it. In mice, such within-lick corrections depend on orofacial motor cortex [58], which showed no focal gliosis or injury here.

Across the licks of a trial, aim partially improved, because correction still scaled with the previous lick’s error. Rather than increasing to offset the ipsilesional deviation of licks, as might be expected if animals compensated through feedback, correction decreased after stroke. After a lick that missed the spout, the next lick corrected less than it would have after a pre-stroke miss of the same size, and after a lick that contacted the spout, the next lick repeated more of that lick’s error. Improvement across the licks of a bout was clearer in the six-position cohort, possibly because mice in that task were trained to find a spout whose position changed from trial to trial, which may favor adjusting aim from lick to lick.

These findings suggest that error-based adjustment persisted after VLS stroke but operated from a shifted reference, such that it did not correct the ipsilesional deviation of the initial lick. Training aimed at correcting the initial movement trajectory may be beneficial, as error-augmenting training of reaching trajectories in patients suggests [105, 106].

Whereas corrections from lick to lick did not increase after stroke, lick aim did improve between behavioral sessions rather than within sessions. In patients with stroke, motor performance can improve offline between practice and retesting [107], and the improvement observed here may reflect a similar offline consolidation between task sessions. Alternatively, improvement between sessions may reflect spontaneous biological recovery that proceeds independently of practice. Offline improvement was clearest in the acute epoch and weaker but still present in the subacute epoch, in line with the time-limited period of heightened plasticity early after stroke, during which rehabilitative training is most effective [108–110]. Varying the amount or timing of task practice in this model could test whether offline recovery of aim depends on practice.

The return of task success despite a persistent ipsilesional deviation of licks corresponds to the distinction between true recovery and compensation established for limb movements after stroke [75–78]. In this distinction, compensation refers to completing the task with a movement that differs from the pre-injury movement. Here, successful contralesional licks remained ipsilesionally deviated and were accompanied by reduced contralesional face movement, reflecting a re-weighting of the pre-stroke orofacial behavioral repertoire rather than its restoration. Two changes in how licks were made may have allowed animals to succeed despite the persistent deviation. In the six-position task, later licks of a bout were less deviated than the first and could reach the spout after a biased first lick, and during contralesional licks, the ipsilesional lick component of the face was recruited more strongly than before stroke. Consistent with this distinction, the delay, decreased protrusion, and slowing of licks were larger in animals that recovered more slowly, whereas the change in first-lick angle did not scale with recovery time, suggesting that the return of task success did not depend on restoring lick aim. Measuring how movements are made, and not only whether they succeed, gives a more sensitive measure of recovery, for orofacial as for limb movements.

The dissociation between task success and movement kinematics is also critical for interpreting neural recordings obtained during recovery [78, 111–114]. Because movements account for much of the variance in cortex-wide activity [86, 87], a recovered animal that licks with a different angle and orofacial motor pattern could be expected to show altered neural activity even if no circuit had reorganized, and a change in movement could be mistaken for neural reorganization. Measuring task outcome and movement in the same sessions allows the movement to be regressed out of, or related to, the neural signal.

### Swallowing and clinical relevance

The videofluoroscopy results connect the model to a principal clinical morbidity of subcortical stroke. After mild stroke, swallowing became transiently inefficient, with fewer, more widely spaced swallows and longer pharyngeal dwell but unchanged bolus size and transit, implicating swallow initiation rather than swallow mechanics. This pattern resembles the measurable but functionally tolerated changes after small basal ganglia and internal capsule infarcts in patients [24]. After severe stroke, licking and swallowing nearly ceased, and the remaining swallows were delayed, small, and slowly cleared. This range mirrors the spectrum of post-stroke dysphagia, which often resolves within weeks but persists in a minority of patients [28, 31, 115]. Because mouse videofluoroscopy uses the metrics of the clinical study [71, 72], this stroke model also enables future studies to test which spared circuits support swallowing recovery [116, 117].

### A striatocapsular infarct and degeneration of connected circuits

The infarcts were centered in a region of the striatum that, in atlas data, is traversed by a fraction of the corticofugal axons of orofacial motor cortex (Fig. 7A; *SI Appendix*, Figs. S23 and S24), consistent with the passage of motor cortical fibers through striatal fascicles in mice [47]. This location makes the model most analogous to human striatocapsular infarction in the lenticulostriate territory [19]. In patients, these infarcts cause dysarthria with lingual or facial paresis [20–23, 25] and dysphagia [24, 26, 27]; internal capsule involvement predicts acute aspiration [118], and patients with infarcts confined to the basal ganglia and internal capsule gain less from rehabilitation [11]. The common infarct region lies where a subset of pyramidal tract axons from ALM and tjM1 gather before entering the internal capsule and where pyramidal tract neurons send collaterals into the striatum [119]. Chronic gliosis after VLS stroke extended along the internal capsule and cerebral peduncle, consistent with the Wallerian degeneration of the pyramidal tract seen in patients [120, 121]. Gliosis also developed in VLS output nuclei and thalamic nuclei linked to the VLS, whereas orofacial motor cortex showed no focal gliosis. These sites correspond to the nodes of the orofacial cortico-basal ganglia-thalamic subnetwork defined by mouse connectomics, in which mouth-related regions of motor and somatosensory cortex, the ventrolateral caudoputamen, GPe, the oro-brachial domain of SNr, and the mouth domains of the parafascicular and ventromedial thalamic nuclei are interconnected [62, 97].

The pattern of gliosis is reminiscent of the reactive astrogliosis in basal ganglia output nuclei and the loss of intralaminar thalamic neurons after striatal injury in rats [122–128]. The changes in GPe, EP, and SNr may reflect secondary degeneration of the terminals of lost striatal projection neurons, and those in the STN may reflect secondary changes through GPe. The thalamic findings most likely reflect injury to thalamic neurons whose axons terminate in or cross the infarct, via retrograde degeneration of thalamostriatal neurons and injury to thalamocortical axons that pass through the striatum. Altered basal ganglia output may also contribute, as loss of striatal inhibition of EP and SNr would be expected to change thalamic activity (by increasing inhibition of the motor thalamus, directly or through the STN). Beyond the loss of VLS neurons, the behavioral deficit observed may also reflect interruption of descending orofacial motor axons and secondary changes in basal ganglia output and thalamus. Atlas-based estimates of descending axon loss scaled with striatal tissue loss and could not separate these contributions (*SI Appendix*, SI Methods). Separating the contributions of these sites will require future work that uses differential lesions or neural activity manipulations confined to each region.

Lesion size explained variability in phenotypic severity only in part. The smallest infarcts produced smaller, transient deficits and the largest infarcts the most pronounced and persistent deficits, but intermediate infarcts varied widely in their severity. Larger cohort numbers with infarct mapping will be needed to determine which features of the lesion beyond its size, such as rostrocaudal location or involvement of dorsolateral caudoputamen, predict deficit severity and persistence. Recording from spared orofacial motor cortex, ventrolateral striatum, and their thalamic and brainstem targets before and after stroke could show whether animals with similar infarcts differ in how much licking-related activity is lost acutely, for example through diaschisis or the interruption of passing corticofugal axons, and in how that activity is re-established during recovery.

### Limitations and outlook

This study has several limitations. The cohorts were small (eight and four animals in the licking tasks, three and five in the swallowing study), lesion severity was heterogeneous, and the uneven numbers of females and males (5 and 3 in the two-tone cohort, 1 and 7 in the swallowing cohort) did not allow sex differences in deficit or recovery to be tested. The behavioral measures were designed around head-fixed licking, which samples only part of the orofacial repertoire; chewing, grooming, and freely moving feeding were not assessed. Because engagement is reported through the impaired movement itself, disengagement could not be fully separated from the motor deficit in the most severe animals, which had many no-response trials. Because cumulative radiation exposure limited the number of imaging sessions, swallowing was assessed only in the first two days after stroke, and its recovery could not be followed alongside that of licking. Swallowing was imaged while head-fixed mice drank liquid barium delivered continuously, which may differ from voluntary drinking in freely moving mice [71] and from the chewed paste boluses used in rat models [41, 43].

Subcortical stroke and post-stroke dysphagia are common and disabling, yet they have lacked a model in which the injured circuit is understood in detail and the impairment can be measured from single tongue movements to swallowing. Deep behavioral profiling has allowed more sensitive descriptions of post-stroke forelimb and gait deficits than standard assays [83, 84]. Here we extend that approach to a subcortical stroke model of orofacial deficits, within a circuit whose cortical, striatal, thalamic, and brainstem circuit nodes are mapped in detail [48–51, 53, 55–57]. Combined with neural recordings, this model provides a foundation for identifying the neural changes that support recovery and for testing interventions to promote recovery.

## Methods

Full methods are in *SI Appendix*, SI Methods.

### Animals and stroke

All procedures were approved by the institutional animal care and use committee. The two-tone cohort comprised eight C57BL/6J mice (#1-#8, numbered by severity grade; 5 female, 3 male), the six-position cohort four Thy1-GCaMP6s mice (#9-#12; 3 female, 1 male), the swallowing cohort eight C57BL/6J mice (F1-F8; 7 male, 1 female), and the histology time-course cohort four female C57BL/6J mice. An optical fiber was implanted over the left VLS, such that the contralesional side is the animal’s right; animals without an infarct in VLS were excluded. Rose Bengal (150 mg/kg, intraperitoneal) was followed by 10 min of 561 nm illumination through the fiber (2.2-5.5 mW); the illumination day is post-stroke day 0. Two-tone animals received light and dye sham procedures before stroke.

### Behavior

Water-restricted, head-fixed mice performed a two-tone task (one of two tones signaled water at the left or right spout; spout licks counted 70 ms to 8 s after the cue) or a six-position task (a motorized spout moved to one of six positions, and a tone was delivered with water after a 2-3 s no-lick delay; analyses used each session’s “working period”, excluding sustained stops without licking). Each trial was classified from video as a complete lick (with spout contact), an incomplete lick (without spout contact), jaw movement only, or no response. Two-tone animals were graded by the first post-stroke day on which correct contralesional licks per trial reached 50% of their pre-stroke level (mild, ≤ 3 days; moderate, 4 days to 4 weeks; severe, more than 4 weeks; cut-offs describe the observed, non-overlapping groups), and acute, subacute, and chronic epochs were assigned from each animal’s own recovery course.

### Kinematics and face movement

Orofacial behavior was filmed at 250 frames/s. In the two-tone cohort, landmarks were tracked in the front camera with DeepLabCut [79], and the tongue angle was measured at the eye midpoint between the lines to the spout midpoint and to the tongue tip; camera measures required at least 10 trials with a lick per session and cue side. In the six-position cohort, landmarks were tracked in four synchronized cameras with Lightning Pose [80] and triangulated in 3D [129], and reach, peak speed, and lick angle were measured at peak extension. Each measure was expressed relative to the animal’s pre-stroke mean at the same cue side or position. In the six-position cohort, facial movement was decomposed with face-rhythm [82] on a 1,282-point mesh registered across sessions, using a rank-12 component set fit to pre-stroke sessions and held fixed.

### Videofluoroscopy

Head-fixed mice drank barium contrast during lateral videofluoroscopy before stroke and on post-stroke days 1 and 2; the bolus was segmented with a U-Net [130], swallows were detected as bolus entry into the esophagus, and metrics followed Lever et al. [72].

### Histology

Coronal sections were immunostained for GFAP and NeuN and counterstained with DAPI. Stroke size was quantified based on ipsilesional relative to contralesional caudoputamen area [131]. Regional GFAP was measured as the ipsilesional/contralesional intensity ratio, with each hemisphere registered separately to plates of the Paxinos and Franklin atlas [132]. The common infarct region was analyzed with the Allen Mouse Brain Connectivity Atlas [93, 94, 133] and MouseLight reconstructions [53, 95].

### Statistical analysis

Each measure was averaged within a session and expressed as the change from the animal’s own pre-stroke reference. Changes were estimated with a paired, animal-weighted hierarchical (nested) bootstrap that resamples animals and then sessions within animals [134] (4,000 resamples; 95% percentile interval). Error bars on epoch markers show the mean ± SEM across sessions for display; significance was assessed with the animal as the unit of replication. For the licking and kinematic measures, a post-stroke epoch differed from pre-stroke (**) when this interval excluded zero and a two-sided Mann-Whitney U (MWU) test of post- versus pre-stroke session values passed Benjamini-Hochberg false discovery rate (BH-FDR) control (q < 0.05) within the task’s family (two-tone, 454 tests; six-position, 228 tests). Analyses of correction across licks formed their own test families (two-tone, 80 correction tests and 32 intercept tests; six-position, 6 intercept tests, with the correction measures tested within the 228-test family). Where a severity grade had data from a single animal, a cell was marked † when the rank test gave q < 0.05 and a within-animal bootstrap interval excluded zero. As a supplementary analysis independent of the severity grading, each two-tone measure was also tested across all animals with the same bootstrap, and its relation to severity was summarized by the Spearman correlation between each animal’s mean change and the logarithm of its days to recovery (BH-FDR across measures; *SI Appendix*). Other analyses used tests matched to the data (trial-outcome distributions, permutation of session labels; trajectories and face maps, cluster-based permutation [135]; face-rhythm components, within-animal shuffles with Holm correction; regional GFAP, Wilcoxon signed-rank tests with BH-FDR correction; swallowing, linear mixed-effects models), as detailed in *SI Appendix*.

## Data, Materials, and Software Availability

Custom analysis code and the derived data underlying the figures will be deposited in a public repository (GitHub, archived on Zenodo) upon publication. Raw videos, histology, and acquisition signals are available from the corresponding author on request. Face-rhythm [82] is available at https://github.com/RichieHakim/face-rhythm.

## Author Contributions

P.S. and B.L.S. conceived the study. P.S. designed and performed the experiments and analyzed the data. R.H. developed face-rhythm, contributed to the task design, the behavioral rig, and the behavioral experiments for the first cohort, and contributed to the behavioral analysis code and the face-rhythm analyses. Z.L. performed histology, behavioral training of the second cohort, and keypoint labeling for Lightning Pose network training. L.B. performed histology. M.J. and S.D.L. contributed to the videofluoroscopy experiments. P.S. wrote the manuscript with input from B.L.S., and all authors reviewed the manuscript.

## Acknowledgments

This work was supported by a Heitman Young Investigator Career Development Award from the Heitman Young Investigator Fund (P.S.), a Neuroscience Research Training Scholarship from the American Academy of Neurology (P.S.), a Mass General Neuroscience Transformative Scholar Award (P.S.), and National Institutes of Health grant R35NS137336 (B.L.S.). M.J. was supported by the American Diabetes Association (11-23-PDF-04). B.L.S. and S.D.L. are investigators of the Howard Hughes Medical Institute.

## Supporting Information

### SI Methods

#### Animals and surgery

Animals are identified by number: #1-#8, the two-tone cohort, ordered by severity grade (#1-#4 mild, #5 and #6 moderate, #7 and #8 severe); #9-#12, the six-position cohort; and F1-F8, the swallowing cohorts (F1-F3 mild, F4-F8 severe).

All mice were implanted with an optical fiber targeting the left ventrolateral striatum (VLS) at AP -3.1, ML -3.45, DV 4.7 mm (from pia), at a 15.5^◦^ lateral and 45^◦^ posterior angle to avoid injury to dorsal striatum along the fiber tract; the contralesional side is the animal’s right. At least one week after surgery, mice were habituated and water deprived for behavioral task training. After stroke, mice remained water deprived for behavior. Animals at or below 80% of their pre-water-deprivation body weight were given supplemental water and diet gel to maintain weight. If animals were unable to effectively consume water because of oropharyngeal deficits, intraperitoneal saline was administered. Animals without appropriately targeted infarcts in VLS were excluded from analyses. All procedures were approved by the institutional animal care and use committee.

#### Photothrombotic stroke induction

Rose Bengal (15 mg/mL in sterile saline, 10 µL/g body weight, i.e., 150 mg/kg) was injected intraperitoneally, and after 10 min (two-tone cohort) or 20 min (six-position and swallowing cohorts) the VLS was illuminated through the implanted optical fiber for 10 min using a 561 nm laser. Final illumination powers were 2.2 mW (#1, #2, #5), 2.5 mW (#3, #4), 3.0 mW (#6, #7), and 5.0 mW (#8) in the two-tone cohort; 3.75 mW (#9), 5.5 mW (#10), and 3.0 mW (#11, #12) in the six-position cohort; and 2.9 mW (F1, F2), 3.0 mW (F3, F4, F6), 3.1 mW (F5, F7), and 4.2 mW (F8) in the swallowing cohorts. The illumination day defines post-stroke day 0. Every two-tone animal received sham controls before stroke: illumination after saline instead of Rose Bengal (light control; #1-#8) and Rose Bengal injection without illumination (dye control; #6-#8). Sham effects on seven endpoints (first-lick accuracy, correct licks per trial, and first-correct-lick latency, each on contralesional- and ipsilesional-cue trials, and inter-lick interval [ILI]) were assessed by comparing each animal’s last five pre-sham sessions with its post-sham sessions. The last five pre-stroke sessions were the reference for severity grading and the recovery index, and change from pre-stroke in all other analyses used all pre-stroke task sessions (5-9 per animal). The six-position cohort did not receive sham controls; in the two-tone cohort, neither control worsened any endpoint (Supplementary Figure S3). Body weight was expressed as a percentage of the animal’s mean weight over the days of its pre-stroke behavioral baseline sessions (two-tone, all pre-stroke task sessions; six-position, the last 7-8 pre-stroke sessions).

#### Histology and lesion quantification

At the experimental endpoint of plateaued behavioral task performance (two-tone cohort: post-stroke day 15 for #1-#5, day 71 for #6, and day 70 for #7 and #8; six-position cohort: day 53), animals were transcardially perfused with 4% paraformaldehyde. A separate time-course cohort of four female C57BL/6J mice (8-12 weeks old; 3 mW for 10 min) was perfused on post-stroke day 7, 14, 21, or 28 (one per day). For display in Fig. 1B, each channel of these sections was scaled linearly between a minimum and a maximum set for each section; for the day-7 section, the GFAP limits were placed at the tissue-intensity percentiles used on average for the other three sections. Coronal sections (50 *µ*m) were immunostained for GFAP (chicken, ab4674, or rabbit, ab278054 [Abcam]) and NeuN (rat, ab279297 [Abcam]) and counterstained with DAPI. Stroke size was quantified as ipsilesional relative to contralesional caudoputamen area, outlined in QuPath [131], in atlas-matched sections. To map infarct extent, each section was assigned to the nearest plate of the Paxinos and Franklin atlas [132], and the infarct was outlined from the visible lesion and from the size and position of the remaining ipsilesional striatum relative to the contralesional side, because the chronic infarct is contracted with ipsilesional encephalomalacia. For the schematic of infarct extent across atlas levels, the outline at each level was taken from a section at that anteroposterior level, from a section within one plate anterior or posterior, or by interpolation between flanking sections.

#### Regional quantification

Sections through the thalamus (two-tone: 45 quantified sections from 6 animals; six-position: 75 quantified sections from 4 animals), basal ganglia (bregma -0.6 to -4.2 mm; 137 sections from 12 animals), and tongue-jaw primary motor cortex (tjM1; bregma +1.98 to +1.54 mm; 15 sections from 6 animals) were registered by hand to atlas plates with a separate similarity transform for each hemisphere if needed (where post-stroke encephalomalacia or oblique sectioning required it). Each region was the area within that structure’s outline in the plate registered to the same hemisphere, limited to its own side of the midline. The mediodorsal region (MD) included the adjacent intermediodorsal nucleus. tjM1 was the cortical sector 1.8-2.8 mm lateral, from the pial surface to 1.1 mm deep. GFAP was measured as the mean intensity in the ipsilesional region relative to the homologous contralesional region. GFAP intensities were extracted automatically from the registered region outlines, blind to hemispheric identity. Because GFAP background varied between sections, it was estimated from each section’s own parenchyma, as the 1st percentile of GFAP intensity in tissue more than 25 *µ*m from the tissue edge (excluding the pia), and subtracted from both means before their ratio was taken. A region was omitted from a section when less than 60% of either side was intact in the section or when the two hemispheres were registered to plates that define it differently (e.g. the internal capsule when only one of the two plates draws the cerebral peduncle [cp] separately), and sections with grossly uneven signal were excluded from quantification. NeuN+ cells in the thalamus were detected as local peaks of a difference-of-Gaussians (band-pass) image of the NeuN channel. A peak counted as a cell if it exceeded both 0.3 times the median brightness of contralesional peaks and 2.5 times the noise level (median absolute value of the difference-of-Gaussians image), each set in the contralesional thalamus of the same section such that ipsilesional cell loss could not shift them. Each animal contributed one value per region. The background-subtracted ipsilesional and contralesional GFAP means were each averaged across the animal’s sections, weighted by the region’s area in each section, and their ratio was taken; NeuN+ cells were pooled as total cells over total area. Regions tested were tjM1, the internal capsule, cp, external globus pallidus (GPe), entopeduncular nucleus (EP), substantia nigra pars reticulata (SNr), subthalamic nucleus (STN), and the thalamic ventromedial (VM), ventrolateral and ventral anterior (VL/VA), central lateral and paracentral (CL/PC), mediodorsal (MD), centromedian (CM), and parafascicular (PF) nuclei; other thalamic groups (reticular, Rt; posterior complex, Po; and ventral posteromedial and posterolateral, VPM/VPL) are shown in Supplementary Figure S27G.

#### Common infarct region and atlas connectivity analyses

##### Common infarct region

The atlas-plate infarct outlines of the 12 behavior animals (#1-#12; Histology and lesion quantification) were counted across animals on a 25-*µ*m grid (each grid point scored as infarcted or not in each animal). The common infarct “region of interest” (ROI) comprised the points infarcted in at least 6 of 12 animals (plates at bregma +0.74 to +0.02 mm). The ROI was transferred to the Allen Common Coordinate Framework (CCFv3) [133] plate by plate with an affine map matching the bounds of the caudoputamen in the two atlases at corresponding anteroposterior levels. In CCFv3 the ROI occupied 0.90 mm^3^ per hemisphere, 99% within the caudoputamen and 6.9% of its volume.

##### Allen Mouse Brain Connectivity Atlas

Projection density volumes and injection metadata were obtained from the Allen Mouse Brain Connectivity Atlas [93, 94]. Inputs to the ROI were identified by target-spatial search at seven points within it in either hemisphere and ranked by ROI projection density per injection volume, taken from the ROI in the hemisphere with the higher density. This allowed injections at or near the midline (raphe, midbrain reticular nucleus, midline and medial thalamus), which cannot be reliably assigned to one hemisphere, to be scored in the same way as lateral injections, for which using the ROI ipsilateral to the injection alone gave the same result (Supplementary Figure S25). Corticofugal experiments were Sim1-Cre, Rbp4-Cre, and Tlx3-Cre injections centered within 0.7 mm of anterolateral motor cortex (ALM; AP +2.5, ML 1.5 mm) or tongue-jaw primary motor cortex (tjM1; AP +2.0, ML 2.0 mm).

##### MouseLight single-neuron reconstructions

Reconstructions of 477 neurons [53, 95] with somata in the thalamic, striatal, and cortical areas of interest were analyzed in CCFv3. A neuron was counted as innervating the ROI volume if it had at least three axon end points or more than 200 *µ*m of axon there. Cortical neurons were classified as pyramidal tract (more than 1 mm of axon in the midbrain, pons, or medulla, or more than 1.5 mm in the internal capsule, cp, or pyramid), corticothalamic (more than 5 mm of axon in the thalamus without descending axon), or intratelencephalic [53, 95, 136]. The descending trunk was the path from the soma to the most caudal brainstem node, and a pyramidal tract neuron’s deepest level was the most caudal of medulla, pons, or midbrain holding more than 1 mm of its axon. ALM and tjM1 neurons were assigned from soma coordinates (ALM, secondary motor cortex, AP +2.0 to +3.0, ML 1.0-2.0 mm; tjM1, secondary or primary motor cortex, AP +1.3 to +2.3, ML 1.8-2.8 mm).

##### Estimated loss of orofacial motor cortex axons

To ask whether loss of descending axons from orofacial motor cortex accounted for behavioral severity better than infarct size, the atlas-plate infarct outlines of each behavior animal (#1-#12) were mapped to the Allen Common Coordinate Framework (CCFv3, 25 *µ*m) with the plate-wise transformation used for the common infarct region; rebuilding the common region in this way reproduced it with a Dice coefficient of 0.99. Within each infarct, we computed the fraction of the ipsilesional caudoputamen infarcted; the fraction of the ipsilateral caudoputamen and internal capsule projection density of the Allen experiments in Supplementary Figure S23 (Sim1-Cre pyramidal tract injections in ALM, n = 3, and tjM1, n = 6; Rbp4-Cre layer 5 injections in ALM, n = 1, and tjM1, n = 3); and, for MouseLight pyramidal tract neurons (ALM, 17; tjM1, 7; mouth region of primary somatosensory cortex, 6), the length of the descending trunk and of all axon within the infarct. Each estimate was related across animals by Spearman correlation to log_10_ days to contralesional recovery in the two-tone cohort (n = 8) and to the far-contralesional hit rate over post-stroke days 1-7, as a fraction of pre-stroke, in the six-position cohort (n = 4). In the two-tone cohort, every axon-loss estimate was rank-correlated with the fraction of caudoputamen infarcted (*ρ* = 0.95-1.00), and all estimates, including infarct size, related similarly to days to recovery (*ρ* = 0.64-0.78, *P* = 0.02-0.09; infarct size, *ρ* = 0.70, *P* = 0.054). In the six-position cohort, no estimate ordered the acute deficit (|*ρ*| ≤ 0.4, *P* ≥ 0.6). Infarct centroid position (anteroposterior, dorsoventral, and mediolateral) was also unrelated to severity (|*ρ*| ≤ 0.58, *P* ≥ 0.13). These estimates are limited by atlas-level registration of chronically contracted tissue, by infarct outlines from a few sections per animal, by the inability of bulk projection density to separate passing axons from terminals, and by the small number of reconstructed pyramidal tract neurons.

#### Behavioral tasks

##### Two-tone lateralized licking task

Eight C57BL/6J mice (5 female, #1-#5; 3 male, #6-#8; #3 and #4 were Cre-negative littermates of the Tlx3-Cre line PL56 on a C57BL/6J background; 13-14 weeks old at stroke) were water-restricted and trained on a head-fixed Pavlovian left-right licking task. Left and right trials (about 50 each) were randomly interleaved within reward blocks of 20 s to 4 min, which alternated with non-reward blocks of about 2-5 min without cues, in 60-min sessions (Supplementary Figure S2). The cues were 3.5 kHz (left) and 8 kHz (right) tones (3 and 5 kHz for #4, which did not discriminate the first tone pair reliably), and water (2.5 µL) was delivered with the cue; delivery paused after 4-6 consecutive unconsumed rewards until the next lick. Spout licks were counted from 70 ms after the cue (earlier contacts were considered too soon to be cue responses) to 8 s.

##### Single-spout, six-position licking task

Four Thy1-GCaMP6s mice (line GP4.3, JAX 024275; 3 female, 1 male; 30-34 weeks old at stroke) were water-restricted and trained to lick a single motorized spout presented at one of six positions: contralesional, middle, or ipsilesional, each 2 mm (near) or 4 mm (far) from the mouth, on a plane angled 45^◦^ downward, with the lateral positions 60^◦^ from the midline. Each trial comprised (1) spout arrival, (2) a 2-3 s no-lick delay, (3) a 12 kHz tone delivered with the water reward (2 µL), (4) a response and consumption window of at least 3.5 s (on trials without a spout contact the spout stayed in place for 3.5 s; on trials with a spout contact it stayed in place for 3.5 s after the first contact), (5) spout departure, and (6) a 1-1.5 s intertrial interval, with positions presented in blocks of 4-8 trials. A hit was a spout contact within the response window. Analyses used each session’s working period: the cued trials from the start of the session to the last trial with a lick detected by any camera, excluding sustained stops (runs of at least six consecutive trials without a lick). Isolated trials without a lick inside this working period were kept. Kinematic measures used every cued lick with three-dimensional support. The pre-stroke reference was the last eight pre-stroke sessions of each animal, except for one animal (#10) whose reference was its last seven sessions, because camera data were not acquired in one pre-stroke session.

##### Duration of post-stroke testing

In both tasks, testing continued until spout-contact performance had remained stable over several consecutive sessions, such that animals that recovered more slowly were followed longer (session days in Supplementary Figure S4); every animal completed at least six sessions in its chronic epoch.

##### Trial outcomes

Each cued trial was classified from the video as complete (a lick reached the spout), incomplete (tongue protrusion without contact), jaw-only (no lick, but the jaw moved after the cue), or no response. In the two-tone cohort, the jaw counted as moved when, within 0-5000 ms after the cue, its deflection from the 500-ms pre-cue mean exceeded the larger of 4 SD of that baseline and 4 px in at least 5 of 8 consecutive frames. In the six-position cohort, a trial without a lick was classified as jaw-only when the jaw moved after the cue, judged at all six positions from the 3D jaw position reconstructed from the four cameras, or when the camera below the mouth saw a minimal tongue emergence not detected as a lick. 3D jaw movement was defined as a displacement from the pre-cue median (500 ms) larger than 4 SD of the pre-cue baseline, with the 4 SD term capped at 0.5 mm, and at least 0.2 mm, sustained for at least 5 of 8 frames; a movement already under way at the cue was timed from its next onset. “Movement onset” was the earlier of the 3D onset and the first in-mouth lick, before the end of the response window. On trials without a lick, the jaw also moved without a cue. Jaw movement was detected with the same rule in a cue-free 1-s window in the intertrial interval (in the two-tone cohort, 1 s before the cue, at least 6.5 s after the previous cue) and in the first second after the cue. In the two-tone cohort, the jaw moved after the cue on 44% of no-lick trials, against 24% in the cue-free window (positive in all 8 mice). In the six-position cohort, the jaw moved in 21-28% of cue-free windows, and 0-7 percentage points more often after the cue (0 at the far contralesional position). The jaw-only class therefore cannot on its own separate spontaneous movement that happened to occur after the tone from cue-evoked jaw movement. Jaw-only calls were checked by blind video review of trials mixed with incomplete-lick and no-response trials. In the two-tone cohort, of 21 scored post-stroke jaw-only trials, 17 showed a jaw opening and none showed the tongue; the 4 not confirmed were near threshold. In the six-position cohort, the 3D jaw call agreed with the blind label on 85% of 27 scored no-lick trials sampled at random across movement sizes, more than at 0.75 or 1.5 times the threshold (78% and 81%). Outcome fractions were computed per animal and epoch and averaged across animals; the classes are illustrated in Supplementary Figure S7A, and example trials are in Supplementary Figure S7B, C.

#### Severity grading and recovery epochs

##### Severity grading

Severity was graded from spout-contact behavior alone, by the first post-stroke day on which correct contralesional licks per trial reached 50% of the mean of the animal’s last five pre-stroke sessions (the baseline; Photothrombotic stroke induction). The animals fell into three non-overlapping groups, mild (≤ 3 days, n = 4), moderate (4 days to 4 weeks, n = 2), and severe (more than 4 weeks, n = 2; Fig. 1D); these cut-offs describe the observed groups and were not set in advance. In the severe animals the return was not maintained: #7 met the criterion on only 3 of 42 post-stroke days (days 37-39) and #8 only on its last recorded day, and the mean of their last five sessions was 0.00 and 0.32 of baseline (all other animals, ≥ 0.90). K-means clustering of log recovery time reproduced the grades at thresholds of 25-75% of baseline.

##### Recovery epochs, two-tone cohort

Sessions were assigned to acute, subacute, and chronic epochs from a recovery index averaging contralesional first-lick accuracy, contralesional correct licks per trial, and *d*^′^, each as a fraction of the same baseline. The acute epoch ended on the day before a suppressed side (below 25% of its baseline accuracy, as in the six-position cohort; boundaries were identical at 30%) first returned above that threshold, with a minimum of one day; in #6 and the severe animals, which stopped licking on both sides, it therefore ended when ipsilesional licking returned. In two mild animals, contralesional accuracy fell below 25% of baseline only on post-stroke day 1, and in the other two it did not fall below 25% (minimum 49-52% of baseline), such that the one-day minimum applied. The chronic epoch began at the onset of the terminal plateau of the recovery index, located algorithmically: on the index smoothed with a 3-session running median, the last run of at least two sessions deviating from the terminal level (median of the last four sessions) by more than 0.2 of baseline was found, and the boundary was extended forward while the index was still rising, with at least one subacute day (Supplementary Figure S4A).

##### Recovery epochs, six-position cohort

Epochs were derived from the far-contralesional hit rate on trials before the animal stopped responding at the near ipsilesional and near middle spouts (excluding a terminal run of six such trials without spout contact or a terminal drop of their 15-trial response rate below 50%), as a fraction of each animal’s pre-stroke mean, on the same principles; because this task has no cue choice, side-specific accuracy and *d*^′^ are undefined, and the far-contralesional spout is the most affected and slowest to recover. The acute epoch comprised the sessions in which this hit rate stayed below 25% of baseline, and the chronic epoch began at the first session from which the remaining series (at least three sessions) was both flat (fitted upward drift no more than one pre-stroke SD) and settled (residual scatter no more than one pre-stroke SD), with every later starting point also meeting both criteria; sessions in between were subacute (Supplementary Figure S10F). The sessions analyzed per animal and epoch are listed in Supplementary Figure S1C (two-tone) and S10C (six-position).

#### Treadmill and running

Mice stood on a passive treadmill during both tasks (LABmaker); speed was computed from a connected rotary encoder and smoothed with a Gaussian kernel (*σ* = 0.15 s). Around each cue, a “push” was a backward speed event above 0.5 mm/s from 0.25 s before to 0.75 s after the cue (push rate, the fraction of trials with a push minus the same fraction in a control window 2 to 1 s before the cue), and walking was the fraction of time 2-3.5 s after the cue with forward speed above 3 mm/s. Running bouts were stretches of forward speed above 3 mm/s lasting at least 2 s, and stillness was speed below 1 mm/s; the measures reported were bouts per minute, the fraction of time above 3 mm/s, mean forward speed, and the fraction of time still between trials. Sessions were matched in length (two-tone, the 60-min recording; six-position, the first 95 min), and changes from pre-stroke were tested with the same two-test rule as the licking measures (bootstrap interval and session-level rank test; Statistical analysis).

#### Videography, pose estimation, and kinematics

**Two-tone cohort**

Orofacial behavior was filmed at 250 frames/s from four cameras (front, below, and both sides). Using the front camera, 13 landmarks (tongue, jaw, nose, whiskers, eyes, and spouts) were tracked with DeepLabCut [79] (2,098 labeled frames; test error 2.4 px). Spouts were aligned across days manually using a pre-stroke behavior session image from each camera for each animal. Because this may have resulted in slight differences in position across mice relative to their mouth, coordinates were expressed relative to the spout midpoint, and tongue Y position was measured from a fixed mouth origin 110 px above it on the spout midline, approximating the closed mouth; frames without a visible tongue were assigned to this origin. After removal of single-frame outliers and interpolation of short gaps, licks were detected as peaks in tongue position; sessions with fewer than 10 trials containing a lick were excluded. All-lick measures used every camera-detected lick whose peak fell 70-3000 ms after the cue. For each trial, the peak protrusion (xy distance of the tongue tip from the mouth origin at the lick peak) and the peak speed (maximum 2D tongue-tip speed from lick onset to full extension) were taken as the median over the trial’s licks, and the session value was the mean over trials. First-lick measures used the first such lick of each trial, and the session value was the median over trials. For the composition of the first-lick delay (Supplementary Figure S8G), the latency to the onset of the first lick peaking 70-3000 ms after the cue was split at jaw opening, the after-cue jaw onset used for the jaw-only class (defined under Trial outcomes): cue to jaw opening, and jaw opening to the first lick (0 when the jaw did not open before the lick, 25% of licked trials); each component was the median over the licked trials of each animal, cue side, and epoch. Over the lick phase, frames with the tongue in the mouth counted as 0 for every measure (tongue angle, lateral position, and distance from the mouth). Further measures, summarized by the session mean over trials, were the first-lick tongue angle, the signed angle between the lines from the eye midpoint to the spout midpoint and from the eye midpoint to the tongue tip (+ = contralesional; Fig. 2A). The angle was referenced to the eyes, which are fixed relative to the head-fixed skull, rather than to the nose, jaw, or mouth, whose positions could themselves change after stroke. Lateral position from a second synchronized view in three animals agreed with the front view (16 of 18 post-stroke changes within 0.08 spout spacings), but calibration images of appropriate size were not available for these cameras, and 3D reconstruction was therefore not used for this cohort.

##### Six-position cohort

The face was filmed at 250 frames/s by four synchronized cameras: front, below the mouth, and both sides. Tongue, jaw, nose, and spout landmarks were tracked with Lightning Pose [80] (version 2.4.2; ResNet-50), with one network each for the front (540 labeled frames) and lower (634 frames; temporal-context model) views and one shared by both side views (385 frames). Low-confidence points (below 0.4 for the tongue, 0.6 for the jaw in the non-front views) and outliers were removed before triangulation. Each camera’s intrinsics were calibrated once with a ChArUco board (fit error 0.36-1.00 px) and held fixed, and its pose was solved for every session by perspective-n-point fitting to the six parked spout tips (reprojection error 0.3-2.1 px, median 0.9 px in the front view). Points were triangulated from all available views by the direct linear transform [129], excluding views whose ray missed the point by more than 1.2 mm; frames seen by one camera were placed along its ray at the depth interpolated from neighboring multi-view frames (held-out error 0.11-0.24 mm). Coordinates are in millimeters from the mouth set point, the spout set point placed immediately in front of the mouth, from which every spout position is commanded. Licks detected in each view were merged into one list (97.5% of spout contacts had a video lick within 50 ms, and 79.5% of video licks contacted the spout). Minimal tongue events seen only from below, without protrusion in another view, were not counted as licks. Post-cue licks were those peaking from 70 ms after the cue to the end of the trial (to exclude licks that began before the cue). Kinematics and lick measures used licks seen by at least two cameras. Reach was the 3D distance from the origin at peak extension, peak speed the maximum 3D tongue-tip speed before peak extension, and angle atan2(lateral, sagittal) at peak extension, where sagittal is the tongue tip’s distance from the origin within the vertical midline plane, 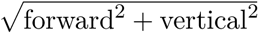, such that the angle is measured from that plane (+ = contralesional), summarized as follows. Reach and peak speed (lick onset to peak extension) were summarized per trial by the median over the trial’s licks and then per session and position by the mean over trials; first-lick reach and speed by the median over trials; and angles by the mean over licks (at least 20 licks, or 20 first licks, per session and position for reach and speed; at least 10 licks, or 5 first licks, for angle). Times (first-lick and first-contact latencies, and the within-bout ILI) were session medians. Each measure was expressed relative to the animal’s pre-stroke mean (+ = contralesional), and all six-position scalar measures were tested as one family (Statistical analysis). Midline angle, lateral and downward position, and 3D distance were also computed over the lick phase, with frames lacking a tongue point counted as tongue in the mouth. Front-camera lateral position agreed with the 3D reconstruction (per-lick r = 0.90-0.96).

##### Speed adjusted for reach

Peak speed was modeled against reach in each animal’s pre-stroke licks, separately for each spout side, as *v* = *a* + *c*(1 − *e*^−r/k^) (nonlinear least squares), which predicted held-out pre-stroke sessions better than a linear fit in all four animals. Post-stroke residuals (observed minus predicted speed; licks outside the pre-stroke reach range excluded) were averaged per session and side, then per animal, with a 95% interval from the hierarchical bootstrap (Statistical analysis); because the residual is defined relative to a fit to the pre-stroke sessions, the bootstrap interval alone was used, with held-out pre-stroke sessions as the reference. The analysis was repeated with one fit per spout position. In the two-tone cohort, the same model was fit per animal and cue side to all post-cue licks (reach, peak protrusion from the mouth origin, px; peak 2D tongue-tip speed, px/s); it predicted held-out pre-stroke sessions better than a linear fit in 7 of 16 fits and was close to linear in the others. Session residuals were expressed relative to the animal’s held-out pre-stroke sessions and tested with the two-tone two-test rule (Benjamini-Hochberg false discovery rate, BH-FDR, within the two-tone family of scalar and kinematic endpoints; Supplementary Figure S8H).

##### Angle and recovery

Each session’s far-contralesional first-lick angle change was paired with its far-contralesional hit rate; coupling was summarized by Spearman correlation per animal, and angle in sessions whose hit rate had returned to at least 90% of pre-stroke by a nested bootstrap over animals and sessions. In the two-tone cohort, each session’s contralesional-cue first-lick angle change (eye-referenced, as in Fig. 2F) was paired with its contralesional first-lick accuracy (fraction of pre-stroke) and summarized by Spearman correlation per animal; the angle in mild and moderate sessions whose accuracy had returned to at least 90% of pre-stroke was estimated by the same nested bootstrap (Fig. 4A). In these two-tone sessions the angle deviated by 0.0^◦^ on average across animals (95% interval −1.4 to 1.6; 79 sessions in 6 animals), whereas in six-position sessions with hit rate at least 90% of pre-stroke the angle remained deviated by −7.1^◦^ (95% interval −12.4 to −3.7; Fig. 4B). For display, post-stroke sessions of both cohorts were grouped by accuracy or hit rate (0 to 0.25, 0.25 to 0.5, 0.5 to 0.75, 0.75 to 0.9, and at least 0.9 of pre-stroke), and each group was summarized as the mean of animal means with a nested bootstrap interval (Fig. 4A, B). Accuracy on the x axis is expressed relative to the mean of the animal’s last five pre-stroke sessions. The severe chronic value quoted in the Results is the corresponding cell of the two-tone scalar family (Fig. 2F; session-level Mann-Whitney U [MWU] test with BH-FDR correction and animal-weighted nested bootstrap).

#### Launch, endpoint, and correction of licks; timing of aim recovery

##### Launch, endpoint, and within-lick correction

The launch angle of each cued lick described the direction of the tongue tip at the start of protrusion, and the endpoint angle its direction at the extension peak, each expressed as an error relative to the animal’s pre-stroke angle on licks contacting the same spout (3D midline angle in the six-position cohort; negative = ipsilesional). In the two-tone cohort, launch and endpoint errors formed one correction family (BH-FDR across 32 tests, both measures for each grade, cue side, and post-stroke epoch with data); in the six-position cohort they belong to the 228-test family. In the six-position cohort, the tongue-tip trajectory of each lick was smoothed with a Savitzky-Golay filter (quadratic, 5 frames, 20 ms). The launch angle was the direction of the smoothed displacement from the first frame of the trajectory to the frame 12 ms later, and therefore reflects the first 20 ms of the protrusion; the endpoint angle used the unsmoothed tip position at the extension peak. Licks were scored when the trajectory had at least 5 consecutive frames, the extension peak occurred at least 4 frames after the first frame, and the smoothed displacement exceeded 0.05 mm. The within-lick correction was the endpoint minus the launch error, positive toward the target, and the trajectory began at the first frame with three-dimensional support from at least two cameras, because the merged lick onset was often filled from a single view. In the two-tone cohort, both angles were the tongue angle measured at the eye midpoint as in Fig. 2F: the launch angle at the frame 12 ms after the first frame of the lick with the tongue out of the mouth (cued licks 70-3000 ms after the cue), and the endpoint angle at the extension peak, each expressed as an error relative to the animal’s pre-stroke angle on licks contacting the same spout; the two were strongly correlated before stroke (r = 0.90). The within-lick correction was not computed in the two-tone cohort, because the two-dimensional front view without day-to-day spout-mouth alignment gives no true launch reference: an angle measured near the mouth is geometrically compressed relative to the endpoint.

##### Correction after a miss

Pairs of consecutive cued licks *k* and *k* + 1 of a trial were used (six-position: both tracked in 3D and extension peaks at most 350 ms apart, with lick *k* allowed to be the first lick of the trial; two-tone: consecutive cued licks within 300 ms). Lick *k* was a miss if it produced no spout contact and a hit if it did. Each lick’s lateral position at its extension peak (six-position, mediolateral position of the 3D tongue tip at its extension peak, mm, for both licks of a pair; two-tone, lateral position of the tongue tip relative to the spout midpoint, px; + = contralesional) was compared with the target: the lateral error of a lick, hit or miss, was its lateral position minus the mean lateral position of the animal’s pre-stroke licks that contacted the same spout (two-tone, the spout of that cue). A lick that contacts the spout can still have a nonzero lateral error, because the spout has a finite width. The correction was the change in lateral position from lick *k* to lick *k* + 1.

In each session with enough pairs, the correction gain was the least-squares slope of this correction against the lateral error of lick *k* with its sign reversed (six-position, one intercept per spout position), fitted separately after misses and after hits (Fig. 4D; Supplementary Figure S15J, K). A gain of 1 means that lick *k* + 1 fully canceled the error of lick *k* and landed on the target; a gain of 0 means that lick *k* + 1 landed where lick *k* did, with no correction. Because regression to the mean alone produces a positive gain even without correction (a lick that happens to land far from the average tends to be followed by one closer to it), gains after misses were compared with gains after hits in the same session, and each was expressed relative to the animal’s pre-stroke sessions. To check whether a lower gain after a hit reflected slow drift in aim or narrower scatter on the spout rather than a change in lick-to-lick dependence, the gain expected from slow drift alone was computed from each lick’s leave-one-out running mean over the 20 nearest licks of the same class; it changed by at most 0.03 from pre-stroke in the six-position cohort and by about 0 in the severe two-tone animals, and the scatter of hit errors on the spout did not decrease (six-position, +0.05 mm acutely and +0.04 mm subacutely; severe two-tone animals, +7 px on ipsilesional-cue and -7 px on contralesional-cue trials, while the gain fell for both).

Because larger errors allow larger corrections, correction was also compared at matched error size (Supplementary Figure S15H, I). Misses were grouped by the size of their lateral error (six-position, 0.25 mm bins; two-tone, 10 px bins), and in each bin the correction after post-stroke misses was compared with the correction after the same animal’s pre-stroke misses of the same size; the bin differences were averaged, weighted by the number of misses (bins with at least 2 misses in the session and 5 in the pre-stroke reference). Sessions were included with at least 10 pairs (six-position) or with at least 10 trials with a detected lick per cue side and at least 10 scored licks *k* (two-tone; the same rule with scored licks for the launch and endpoint errors). For display (Supplementary Figure S15F, G), misses were binned by error as above after removing each session’s offsets between cues or spout positions, from a fit with one slope and one intercept per cue or position; lines show the animal-weighted mean slope and intercept.

To separate a change in how correction scales with the error from a constant shift, the intercepts of the six-position gain fit (one per spout position) were also compared with pre-stroke: the pair-weighted mean intercept of each session (mm; + = contralesional) was tested as the change from the animal’s pre-stroke sessions with the same session-level test and paired nested bootstrap, with BH-FDR control across these six tests (mean intercept and its contribution toward the target, three epochs; Fig. 4E). Combined with the unchanged gain, the intercept shift predicted the matched-error change (acute -0.44 mm predicted, -0.39 mm observed; subacute -0.23 and -0.17 mm). The same test was applied to the two-tone gain fit (intercept in px, + = contralesional; BH-FDR within the 32-test two-tone intercept family: the intercept and its contribution toward the target, for each grade, cue side, and post-stroke epoch with data, with the single-animal rule). On contralesional-cue trials, where correction at matched error fell (mild acute, severe subacute and chronic), the intercept after a miss shifted ipsilesionally while the gain after a miss did not change, and together they predicted the matched-error change (mild acute, -31 px predicted, -28 px observed; severe subacute, -30 and -27 px; severe chronic, -26 and -21 px). The shortfall on ipsilesional-cue trials of the mild animals subacutely (-7 px) instead followed their lower gain after a miss (-7 px predicted from the gain change alone). On ipsilesional-cue trials, the intercept after a miss also shifted ipsilesionally in the severe animals (subacutely and chronically) but not in the mild or moderate animals (Fig. 4E; fits in Supplementary Figure S15F, G). Each measure was expressed as the change from the animal’s own pre-stroke session mean and tested with the cohort’s rule (six-position, BH-FDR across the 228-test six-position family; two-tone, BH-FDR within the 80-test two-tone correction family: gain after a miss, gain after a hit, their difference, correction at matched error, and lag-1 autocorrelation after hits, for each grade, cue side, and post-stroke epoch with data). Lateral error was used instead of angle because the angle of short misses is dominated by small offsets of the tongue-tip position.

##### Within- and between-session recovery

The same analysis was applied to both cohorts, on the first-lick angle (two-tone, contralesional-cue trials, 2D eye-referenced angle at the lick peak, as in Fig. 2F; six-position, far contralesional spout, working period, 3D angle). Each session with enough scored first licks (two-tone, 15; six-position, 24) was divided into early, middle, and late thirds of its scored first licks in trial order. For each animal, the change within a session (late minus early third) and the change from one session to the next (difference of session means, over consecutive sessions of the same animal) were computed. Because the two cohorts measure the angle differently (2D eye-referenced versus 3D), each animal’s within- and between-session changes were expressed in units of its own pre-stroke variability, the standard deviation of that animal’s pre-stroke between-session changes (4-7 values per animal). For each post-stroke epoch (acute, subacute, chronic) the stroke effect of each normalized quantity was its value in that epoch minus its pre-stroke value, and the contrast was the between-session minus the within-session stroke effect, each per animal and averaged over the animals with data in both (acute, 9 animals, as the severe two-tone animals had no acute session with enough scored first licks; subacute and chronic, 12). Effects were tested by a paired nested bootstrap over animals and then sessions (4,000 resamples, animals drawn once for all arms); a cell was marked when its 95% interval excluded zero, and BH-FDR correction was applied across the nine cells (three epochs × within, between, contrast) on the two-sided bootstrap p-value. As sensitivity checks, the test was repeated with a more stable scale, the pooled standard deviation of each animal’s pre-stroke within- and between-session changes (9-15 values; acute between-session change significant by its interval, contrast not significant), without the severe two-tone animals (not shown), and in each cohort alone, in degrees (Supplementary Figure S15M, N; per-animal courses, S15P, Q, in which the severe two-tone animals enter on subacute day 20, their first session with at least 15 scored first licks). As a direct measure of when aim changed, we also computed the “end-to-start step”, the early third of a session minus the late third of the preceding session of the same animal (Supplementary Figure S15L, O). Because between-session improvement was found in the acute and subacute epochs, the end-to-start step was compared with its pre-stroke value in these two epochs pooled, as a single follow-up comparison. The end-to-start step exceeded its pre-stroke value, whereas the within-session change did not. The difference between the end-to-start step and the within-session change was not significant.

##### Kinematics by lick number and within-trial aim

Each post-cue lick was numbered by its order among the post-cue licks of the trial (lick numbers 1-15). Per session and cue side (two-tone) or spout position (six-position), peak speed, peak protrusion, and 3D reach were the median over the licks with that lick number and angle the mean, each expressed as the change from the animal’s own pre-stroke value at the same lick number; a session × lick-number cell needed at least 5 licks, and the six-position cohort’s all-position value was the mean of each session’s per-position change over spout positions. Changes were estimated with the paired, animal-weighted nested bootstrap (animals, then sessions). Dependence on the lick’s position in the bout was tested on the late-minus-early change (per session, the mean change in bins 6-10 and 11-15 minus the mean change in bins 1, 2, and 3-5), which was required to differ from pre-stroke by both a two-sided session-level MWU test (BH-FDR control across the late-minus-early tests of each cohort: two-tone, 48; six-position, 18; q < 0.05) and the bootstrap interval; the single-animal cell (moderate acute, #5) was tested with the within-animal session bootstrap (4,000 resamples) and the same rank test, as for other † cells. Within-trial aim (six-position cohort) used only trials with at least 10 post-cue licks, such that the same trials supply every lick number from 1 to 10; the change in 3D tongue angle at licks 2-5 minus lick 1 was required to differ from pre-stroke by a session-level MWU test (BH-FDR control across the 42 within-trial tests; q < 0.05) and the bootstrap interval (4,000 draws) (Supplementary Figure S13). In the same trials of at least 10 licks, the late-minus-early change in peak speed (licks 6-10 minus the mean of licks 1, 2, and 3-5) was tested in the same way, with BH-FDR control across the 18 late-minus-early tests of this trial-length-matched analysis (speed, reach, and angle; all positions and far contralesional spout; three epochs) (Supplementary Figure S13J).

##### Licks between trials (six-position cohort)

Docked licks were all licks of intertrial bouts whose first lick (at least 1 s after the previous lick) began at or after the logged spout docking event (median 0.93 s after trial stop; 0.64-0.97 s by spout). Licking bouts that began while the spout was retracting formed a separate class and were excluded. The landing angle of each docked lick was expressed relative to the animal’s pre-stroke docked licks after the same previous spout position (D_off), and a session contributed when at least four of the six previous-spout positions had at least 10 docked licks each. #12 had no pre-stroke session meeting this minimum, and its pre-stroke baseline was instead computed once from all of its pre-stroke docked licks pooled over its eight pre-stroke sessions (272 licks, six cells of 36-61 licks); post-stroke sessions kept the per-session minimum, such that #12 entered the chronic epoch only. D_off was compared with the cued first-lick landing error at the same spouts (GAP = D_off minus cued error). As a robustness check, using every lick made while the spout was docked gave -12.4^◦^, -7.0^◦^, and -6.7^◦^ acutely, subacutely, and chronically (95% intervals -15.3 to -9.3, -10.3 to -2.9, and -12.6 to -0.7). Changes from pre-stroke were tested with each cohort’s rule (Statistical analysis).

#### Face-rhythm

In the six-position cohort, face motion in the front camera was tracked on a point mesh (1,282 points) and decomposed with face-rhythm into components, each defined by a spatial, a spectral, and a temporal factor [82]. Meshes were registered across sessions and animals onto one pre-stroke master face (#12) by a landmark-based similarity transform followed by a non-rigid DeepFlow field (median landmark error 6.2 px after registration, 10-28 px without). A rank-12 component set was fit to the pre-stroke sessions of all four animals and held fixed, and every session was projected onto it. Temporal amplitudes were computed with symmetric constant-Q (Hann) spectral windows (about ±0.6 s at the lick frequency and ±1-2 s for the slow components), such that amplitude traces rise before movement onset, and are not used for sub-second timing. Components were labeled by review of their spatial, spectral, and temporal factors and of behavioral video from periods of high component amplitude. Component expression was the peak of the trial-averaged absolute amplitude of the temporal factor within 0-2 s after the cue, over trials with a spout contact at each spout position (four-camera trial classes), as log_2_ ratio to the animal’s pre-stroke sessions, such that expression reflects how licks that reached the target were made.

Face movement speed at each mesh point was the magnitude of its two-dimensional (horizontal and vertical) velocity in the front-camera image, computed at 25 Hz from the point trajectories reconstructed from the 20 principal components of mesh-point displacement. Per-point speed was averaged over 0-2 s after the cue on trials of the working period, or from 0.1 s before to 0.2 s after each lick detected by the four cameras that started less than 4 s after the cue of a working-period trial and peaked at least 70 ms after it (the post-cue rule of the kinematic analyses) (Fig. 5B, licks that contacted the spout only; Supplementary Figure S16B, all licks). Because the windows of consecutive licks overlap within a lick bout, each video frame was counted once (the union of the windows of the selected licks), such that the lick-aligned maps measure face speed during licking rather than a time course within the lick.

To match lick direction (Supplementary Figure S16C), post-cue post-stroke licks were grouped by landing zone (3D lick angle at the extension peak: contralesional zone, *>*+10^◦^; ipsilesional zone, *<* −10^◦^; any target spout) and by the distance ring of the target spout, and each group was compared with the same animal’s pre-stroke licks in the same zone and ring, reweighted to the post-stroke angle distribution (Gaussian kernel, *σ* = 4^◦^, weights capped at the 99th percentile), with clusters tested by the permutation test below (lick weights attached to their sessions). Because each lick carries its own weight, these angle-matched maps kept one window per lick rather than counting each frame once.

For component-shape changes, every session was also fit on its own (rank 12; best of eight random initializations; 60 engaged trials, i.e., before the animal stopped responding as defined for the six-position epochs, 10 per spout position, with the period around spout arrival before each cue, plus between-trial movement; 24 trials in one session; 98.6% of these trials, and 94.6% in acute sessions, lay within the working period as defined above). One pre-stroke session of #9 was interrupted by an acquisition failure and recorded as two videos (the first holding 24 trials), which were fit separately, giving 108 fits from the 107 sessions (32 pre-stroke fits from 31 sessions). Each master component was matched to the session component with the most similar spatial factor (highest cosine similarity between the horizontal and vertical loadings at all mesh points; among session components within 0.05 of the best, the one with the most similar spectral factor). Except for the two jaw components (below), one session component could be matched to more than one master component, which occurred in 3 of 91 and 4 of 108 matched sessions for the ipsilesional and contralesional lick components and never with the same session component for both. Two pairs of master components had nearly identical spatial factors and differed in their spectral factors (pre-lick sniff with pre-lick nose slow, and pre-lick jaw with run-onset jaw). The first pair was merged for matching because neither of its members was analyzed individually, the merged unit being the sum of its two members’ normalized spatial and spectral factors. The two jaw components were matched separately and by spectral factors: among the session components with a spatial cosine similarity of at least 0.7, each jaw component took the one with the most similar spectral factor. When both took the same session component, it was assigned to the jaw component that it matched better (product of the spatial and spectral cosine similarities) and the other was left unmatched. Because both jaw components are bilateral, the matched session component also had to reach a spatial cosine similarity of at least 0.7 on each half of the face separately. Only the pre-lick jaw component (Fig. 5C) was analyzed further; the run-onset jaw component was matched to resolve these ties and was not tested. A session contributed to a component only if the matched pair had spatial and spectral cosine similarities of at least 0.7 and 0.5. The ipsilesional lick component was matched in 32 of 32 pre-stroke, 15 of 16 acute, 14 of 17 subacute, and 30 of 43 chronic sessions, and the pre-lick jaw component in 26 of 32, 15 of 16, 15 of 17, and 40 of 43 sessions; the contralesional lick and whisking components were matched in every session. Of the 17 unmatched ipsilesional lick sessions, 14 failed the spectral criterion alone and 3 the spatial criterion alone, and 11 came from one animal (#10). Of the 12 unmatched pre-lick jaw sessions, 11 shared their session component with the run-onset jaw component and 1 failed the criterion on one half of the face; 6 of the 12 were pre-stroke sessions of one animal (#12), whose pre-stroke reference for this component therefore rested on 2 sessions. As a robustness check for the lick components, sessions in which the matched component failed the spectral criterion were re-matched to the session component with the most similar spectral factor among those with a spatial cosine similarity of at least 0.7. This matched the ipsilesional lick component in 104 of 108 sessions, and every effect of the lick components that was significant under the primary rule remained significant.

Shape change was the angle between a session’s matched spatial (or spectral) factor and the mean of that factor over the animal’s pre-stroke sessions, minus the animal’s pre-stroke variability in the same measure (the mean angle between each pre-stroke session and the mean of the animal’s other pre-stroke sessions). Side specificity was the mean correlation, over all mesh points, of a lick component’s spatial factor (per-session matched component, weight per point as a fraction of the total) with the animal’s pre-stroke movement maps for the two spout positions on its own side, minus the mean correlation with the two positions on the opposite side. A movement map was the root-mean-square point speed 0-2 s after the cue on working-period trials at one spout position, averaged over the animal’s pre-stroke sessions, minus its mean over the six positions (which removes movement shared by licks to every position, such as jaw opening, such that the map shows what is specific to each target); each pre-stroke session was scored against maps built without it. Because an angle between two noisy estimates is positive even without a true change, shape and side specificity were tested against a null from 10,000 shuffles of pre-stroke and post-stroke session labels within each animal rather than against zero (statistic, mean over animals of the epoch minus pre-stroke session mean; one-sided for angles, two-sided for side specificity), with Holm correction across the 24 tests of the two lick components (three epochs; spatial angle, spectral angle, side specificity, and spatial-factor asymmetry, the last not shown) and separately across the 72 tests of the other components.

Component amplitude was tested with the paired bootstrap over animals and sessions (4,000 resamples; 95% percentile interval; p, twice the smaller fraction of resamples on either side of zero), with Holm correction across the 12 components within each spout side and epoch. Holm correction was used for these families, rather than the BH-FDR control used for the licking measures, because they address a small number of specific claims about individual components. Per-point maps (Fig. 5B, D; Supplementary Figure S16) were tested by cluster-mass permutation. Each point’s change (mean over animals of the epoch minus pre-stroke session mean) was divided by its SD across 10,000 shuffles of pre-stroke and epoch session labels within each animal. Points beyond |*t*| = 2 formed clusters of the same sign among neighboring mesh points (within 1.6 times the median nearest-neighbor spacing), and each cluster was scored by the sum of |*t*|. A cluster was significant when fewer than 5% of shuffles produced a larger maximum cluster mass anywhere on the face (family-wise p < 0.05 within each map).

#### Behavioral states and motion energy

##### GLM-HMM behavioral states

Behavioral states were inferred trial by trial with a GLM-HMM [91, 92] with five states (two-tone) or seven states (six-position), fit per cohort to every trial of every session (the same pre- and post-stroke sessions as in the other analyses), such that one set of states and transition probabilities describes pre- and post-stroke sessions together. Inputs were per-animal offsets, a state intercept, and the stimulus (two-tone, cue side and whether it switched from the last trial; six-position, spout position and whether the spout moved from the last trial). The trial outcome had five categories in the two-tone cohort, correct spout (first spout contact 0.07-8 s after the cue on the cued spout), wrong spout (first contact on the other spout), and, on trials without contact, incomplete lick, jaw only, or no response as defined under Trial outcomes, and four in the six-position cohort (spout contact, incomplete lick, jaw only, and no response). The few no-contact trials that could not be classified from video (two-tone, 55 trials in 4 sessions without video classification, and 5 trials with contact only outside the response window; six-position, 21 trials in 17 sessions in which jaw movement could not be judged because the jaw was already moving at the cue or could not be tracked in 3D) were kept in the trial sequence with the outcome treated as missing, such that they did not contribute to the outcome likelihood but the sequence of trials was unbroken. The other outputs were first-lick latency in three bins (two-tone, contact trials), licking before the cue (two-tone, 2 s before the cue; six-position, from spout arrival to the cue) and between trials (two-tone, from 8 s after the previous cue to 2 s before the cue; six-position, from the end of the previous trial to spout arrival), and running.

States with a correct spout contact on at least 80% of trials at every stimulus (each cue side, or each spout) were grouped as “correct licking” (two states in the two-tone model and three in the six-position model). Of the remaining states, the one with the highest probability of no response was termed “not licking” (named for its outcomes, because it cannot be taken to mean disengagement), and the others were named from their outcome profile: in the two-tone model, a “wrong side” state (contralesional cues mostly answered at the ipsilesional spout) and a “failed attempts” state (contralesional cues mostly answered by jaw-only, wrong-spout, or incomplete trials), both with ipsilesional cues mostly answered correctly; in the six-position model, an “incomplete licks” state, a “near only” state (contacts mainly at the near spouts), and a state with frequent running and few contacts (“running, not licking”; Supplementary Figure S18F, G). Running separated the six-position “running, not licking” state, which ran for about 60% of the pre-cue and between-trial windows, from the “not licking” state (1-2%). Of the three six-position “correct licking” states, one ran for about a quarter of the time and another licked little outside trials. It held most pre-stroke trials of one animal (#12), which licked outside trials much less than the others, and thereby kept that animal’s licking style apart from the incomplete-lick state. Fits with fewer states mixed the two. In the two-tone model, no state ran more than 13% of the time.

Occupancy was the session mean of the trial-wise posterior summed over the states in each group. Within-session switching was summarized descriptively as the number of changes in the most probable state group per 100 consecutive trials of each session. The model was fit by expectation-maximization: state posteriors by the forward-backward algorithm, transition probabilities from the expected transition counts plus pseudo-counts of 10 on the diagonal and 1 elsewhere (a sticky Dirichlet prior), and the emission weights of each output by weighted multinomial logistic regression with a Gaussian prior on the weights (variance 1). The per-animal offsets were shared across states, such that states describe behavior common to all animals rather than differences between them. Each fit was started from five random initializations and the one with the highest log-likelihood was kept (at most 200 iterations; stopping when the log-likelihood improved by less than 10^−5^ of its value). The number of states was chosen by four-fold cross-validation over sessions (folds interleaved within each animal; three to eight states; two random initializations per fold). Held-out log-likelihood increased with every added state up to eight in both cohorts and did not peak. The number of states was therefore chosen after inspecting the fits, by a rule set at that point and not in advance. States were added while each added state had a new outcome profile. Addition of states was stopped before the first added state that only split an existing state by licking outside trials or by running. The increases in the “wrong side”, “failed attempts”, “incomplete licks”, and “near only” states after stroke were unchanged with one additional state (six in the two-tone and eight in the six-position cohort); with one fewer, the “wrong side” and “near only” states merged with neighboring states, while the increases in “failed attempts” and “incomplete licks” remained. The “not licking” state held the largest share of jaw-only trials (76% in the two-tone and 41% in the six-position cohort, where “running, not licking” held 29% and “near only” 22%), and the model therefore cannot separate disengagement from attempts without tongue protrusion; engagement is bounded instead by the fraction of trials without any movement after the cue. Merging jaw-only trials into no response gave the same states and nearly the same occupancy changes (34 of 36 two-tone marks and all six-position marks unchanged).

##### Motion energy

Motion energy (ME) followed Yin et al. [92]: for each keypoint, frame-to-frame changes larger than the session mean plus 5 SD were removed, and frame-to-frame displacement (summed in 40-ms bins in the two-tone cohort, whose two-dimensional keypoints are noisier from frame to frame, and per frame in the six-position cohort, whose triangulated points are cleaner) was z-scored to the animal’s own pre-stroke frames (such that changes in level are kept), then averaged over keypoints (two-tone: tongue, jaw, nose, three whisker points per side, and both eyes; six-position: tongue, jaw, and nose from the four-camera 3D reconstruction; pre-cue trials with a lick, and between-trial frames from 0.5 s before to 1.0 s after any lick, were excluded). In the six-position cohort, face-rhythm ME was the whole-face mean point speed, z-scored the same way and averaged with the keypoint ME. Window values were means over the window’s bins or frames, and session values means over trials.

##### Face motion energy in non-reward blocks (two-tone cohort)

Keypoint motion energy was averaged from 33 s after the last cue of each block, when the pre-stroke lick rate had plateaued, to the first cue of the next block, over all frames.

Motion energy and state occupancy were computed on the same time-matched sessions as the treadmill measures (two-tone, the 60-min recording; six-position, the first 95 min), and changes from each animal’s own pre-stroke sessions were tested with the cohort’s same two-test rule as the licking measures (bootstrap interval and session-level rank test; Statistical analysis).

#### Videofluoroscopic swallow study (VFSS) and automated swallow quantification

The VFSS cohorts were separate from the licking cohorts: C57BL/6J mice (F1, F3-F6) and transgene-negative littermates of the Thy1-GCaMP6s line GP4.3 (F2, F7, F8); seven male and one female (F2), 9-21 weeks old at stroke. Animals were grouped by day-1 lick rate relative to their pre-stroke lick rate, using the threshold that defines suppressed licking in both licking cohorts (below 25% of baseline; every animal was below 10% or above 50%, such that any threshold in that range gives the same groups): severe (F4-F8) and mild (F1-F3); two-cluster k-means on the log ratio gave the same split. Animals were perfused 2-7 days after stroke, or sooner if a humane endpoint was met (F4-F6), and infarcts were verified and quantified as ipsilesional relative to contralesional caudoputamen area on at least five sections per animal.

Lateral videofluoroscopy was recorded from head-fixed, water-restricted mice drinking undiluted barium sulfate contrast (Vetpaque) delivered continuously from a spout, on a customized low-energy micro-fluoroscopy system (Dual Mode LabScope, Glenbrook Technologies, Randolph, NJ; X-ray source with a 10 *µ*m focal spot, 30 kV anode voltage, and 0.200 mA anode current; 16-32 frames/s), before stroke and on post-stroke days 1 and 2. To minimize radiation exposure, recording was limited to about 3 min per day (at most 5 min). In mild post-stroke sessions and in severe pre- and post-stroke sessions the spout was placed immediately in front of the mouth, such that impaired tongue protrusion would not limit access to the barium. Frames recorded with the beam off were excluded, and all temporal metrics were computed in seconds because frame rate varied across sessions. Frame rate was 16-17 frames/s in 31 of 33 sessions and 32 frames/s in two post-stroke day-1 sessions; at 16 frames/s one frame spans about 63 ms, which bounds the resolution of pharyngeal dwell time and esophageal transit.

Oral, pharyngeal, esophageal, and jaw regions of interest were drawn on each session’s median image. The bolus was segmented with a U-Net [130] trained on human-corrected masks (held-out Dice 0.78-0.80), and swallows were detected as peaks in the pharyngo-esophageal inlet signal; the detector matched blinded manual counts (260 hand-marked swallows in two sessions), and in the post-stroke sessions of the severe animals, where swallows were rare and the detector over-called, swallows were marked by hand. Licks were counted as jaw oscillations in the jaw region. Following Lever et al. [72], the measures computed were swallows per minute, inter-swallow interval, licks per swallow, licks per minute, ILI, barium amount per swallow (pharyngeal bolus area before the swallow, corrected for magnification, times its density), pharyngeal dwell time (time the pharynx held at least 25% of the pre-swallow peak bolus), and esophageal transit (time for new barium to travel a fixed distance below the esophageal inlet). Each metric was normalized to the animal’s pre-stroke mean and modeled with linear mixed-effects models separately for each severity group (random intercept per animal; for metrics measured per swallow, also a session variance component), with day-1 and day-2 contrasts against pre-stroke; for the session-level metrics, a joint model also tested the group × day interaction. Pharyngeal dwell time and esophageal transit were modeled on a log scale. BH-FDR correction was applied within three families: the session-level metrics and bolus area (swallows per minute, inter-swallow interval, licks per swallow, licks per minute, bolus area; 30 contrasts including the interactions), the pharyngeal and esophageal timing metrics (dwell time, percentage of the inter-swallow gap with bolus in the pharynx, esophageal transit; 12 contrasts), and barium density and amount (8 contrasts). Animal-days without swallows (F4 and F5 on day 1) contributed 0 to swallows per minute and were omitted from metrics defined per swallow or per interval (marked × in Fig. 6 and Supplementary Figure S20D). Licks per swallow and inter-swallow interval were pre-specified as primary outcomes before the first swallowing cohort was imaged and were tested within the first family; all other metrics are exploratory.

#### Statistical analysis

##### Scope of inference

With two to four animals per severity grade in the two-tone cohort and four in the six-position cohort, the tests ask whether the animals studied changed after stroke; the text notes where an effect is carried by a subset of animals. Severity grade and epoch were grouping variables, not outcomes.

##### Licking tasks

Each measure was averaged within a session and expressed as the change from the animal’s own pre-stroke reference (for side- or position-specific measures, the pre-stroke mean for that cue side or position; d^′^ and criterion, which pool both sides, were baseline-corrected per animal). Throughout, changes were estimated with a paired, animal-weighted hierarchical bootstrap that resamples animals and then sessions within animals [134] (4,000 resamples; 95% percentile interval): in each resample, animals were drawn with replacement, each drawn animal’s pre- and post-stroke sessions were resampled separately, and the change was averaged with equal weight per animal; resampling animals treats the animal, not the session, as the unit of replication. Error bars on the epoch markers of the licking measures show the mean ± SEM across sessions. Because each animal was tested in many sessions per epoch, these bars show how consistently an effect was reproduced from session to session within the animals of each grade, and are for display; significance was assessed with the animal as the unit of replication, as described in this section. For the licking measures, a post-stroke epoch was considered different from pre-stroke (**) when this interval excluded zero and a two-sided MWU test of post- versus pre-stroke session values passed BH-FDR control (q < 0.05). The rank test makes no assumption about the distribution of session values and tolerates unequal session numbers; requiring both criteria guards against a change carried by a few outlying sessions or by one animal. BH-FDR control was used for these families because they contain many related cells and the claims rest on patterns across positions and epochs. Other analyses use the test named in each legend, where the asterisks are defined. Where a grade had data from only one animal, the nested bootstrap is undefined. This applied to the moderate acute camera measures, which came from #5 only, because #6 licked on at most 5 trials per acute session (at most 3 per cue side), below the minimum of 10 trials with a lick per cue side; such a cell was marked † when the session rank test gave q < 0.05 (same BH family) and a within-animal bootstrap (4,000 resamples of that animal’s pre-stroke and post-stroke sessions; change from its own pre-stroke mean) gave a 95% CI excluding 0. Times (first-lick and first-correct-lick latencies, and the within-bout ILI, the interval of at most 300 ms between consecutive licks of a trial) were summarized per session by the median over trials (for the interval, over all within-bout intervals of the session); angles and lateral positions by the mean over licks; counts by the mean over trials; and proportions as fractions of trials. Times use medians because their distributions have long tails, and reach and speed use the median over a trial’s licks such that one mistracked lick cannot dominate; angles and lateral positions use the mean because they are signed and roughly symmetric. Licks per responded trial were the mean number of camera-detected licks over trials with at least one lick (two-tone cohort, licks 70-5000 ms after the cue; six-position cohort, from 70 ms after the cue to the end of the trial). Lick-phase trajectories (one cycle of the animal’s pre-stroke median ILI centered on peak extension, 72 bins) were compared with pre-stroke by cluster-based permutation [135], which accounts for the correlation between neighboring phase bins. Each session’s curve was expressed as its change from the animal’s mean pre-stroke curve. In each phase bin, the change curves of a post-stroke epoch’s sessions were compared with those of the pre-stroke sessions by Welch’s t. Contiguous bins of the same sign beyond the two-sided p < 0.05 critical value formed clusters, scored by the sum of |*t*|. Each cluster was compared with the largest cluster mass under permutations of pre/post labels among each animal’s own sessions (5,000 permutations). Cluster p values were corrected by BH-FDR within each measure, across grades or positions, cue sides and epochs (q < 0.05). Only the change curves were tested; panels of raw trajectories show the same windows. In the six-position cohort, bins lacking data in any session (the outermost bin at each end) were not tested. In the two-tone cohort, all scalar licking and kinematic endpoints, including first-lick and all-lick protrusion and peak speed and peak speed adjusted for reach (every endpoint, grade, cue side, and epoch), formed one family (454 tests), and the phase-aligned angle and lateral-position endpoints of the first lick and of all licks formed two further families. In the six-position cohort, the ten scalar endpoints (hit rate, first-lick latency, first-lick reach and peak speed, first-lick and all-lick angle, all-lick peak speed, all-lick reach, licks per responded trial, and ILI) × six positions × three epochs (180 tests), together with 30 aim-recovery and docked-lick tests (Supplementary Figure S15 and Fig. 3I) and the 18 tests of latency to the first spout contact (Supplementary Figure S11B), formed one family of 228 tests; trial-outcome distributions were tested separately (one test per bar; next paragraph).

##### Pooled two-tone analysis

As a supplementary analysis that does not depend on the severity grading, each two-tone measure was also tested once per cue side and post-stroke epoch across all animals with sessions in that epoch (Supplementary Figure S5), with the same paired, animal-weighted nested bootstrap. A change was considered significant when the 95% interval excluded zero, and the bootstrap p value (twice the smaller share of resamples at or below and at or above zero) was additionally corrected by BH-FDR within the measure families defined above. The session-level rank test was not used for these cells, because sessions pooled across animals are not independent replicates. For each cell, we report the number of animals whose mean change had the sign of the pooled estimate, and the Spearman correlation across animals between each animal’s mean change and the logarithm of its days to recovery (Supplementary Figure S5H), with BH-FDR correction across all cells of the matrix.

##### Trial outcome distributions

Because each trial has one categorical outcome, change was measured on the whole outcome distribution: the total variation distance between each animal’s outcome distribution in an epoch and its pre-stroke distribution was averaged over animals and compared with a null from permuting session labels within animal (up to 20,000 permutations; BH-FDR correction across the bars of each panel), as this distance has no parametric null distribution.

##### Shams and body weight

Sham effects, assessed over a few sessions per animal, were tested by permutation of each session’s change from baseline (20,000 permutations; BH-FDR across endpoints), and body weight by the same rule as the licking measures, treating each day’s weight (% of the animal’s mean pre-stroke weight) as a session, such that weight and behavior are judged alike; each weight panel formed its own correction family.

##### Correlations

Relations between measures across sessions were summarized by Spearman correlation, which assumes only a monotonic relation (p values from the t approximation).

##### Histology

For each region, the ipsilesional/contralesional ratio was tested across the behavior animals, one value per animal, by a two-sided Wilcoxon signed-rank test of the log ratio against zero (BH-FDR correction across the 13 regions) together with an animal-level bootstrap interval (4,000 resamples); regions where both passed are marked (**; Fig. 7C). A rank test on animals was used because each animal contributes a single value and there is no session structure. Comparisons between severity groups and the time course are descriptive.

## Movies

**Movie S1. Far-contralesional licking before and after VLS stroke, six-position task (#11).** Four synchronized views of the face (front, below, left [ipsilesional] and right [contralesional] side; shown as filmed, with the contralesional side on the left of the front and below views; 250 fps, shown at 10× slow motion) during the first lick after the cue to the far contralesional spout, before stroke and on post-stroke days 5 (acute), 9 (subacute), and 39 (chronic); two example licks per epoch, selected by rule (in each epoch, the session whose median aim error is closest to the epoch median, then the licks closest to that median, with a typical latency). Dots, tracked tongue (red), jaw (blue), spout (purple), and nose (yellow) keypoints used for the 3D reconstruction; in the below view, the nose is the 3D nose reprojected into that camera. Lower panels, 3D tongue (red) and jaw (blue) paths seen from the front (lateral against down, as in Fig. 3H but mirrored to match the front view, contralesional to the left) and from the side, from the mouth origin (+), with the six spout positions (target filled; dashed, target direction; dotted, direction of the first lick at peak extension, projected into the panel’s plane). Between the panels, the example lick’s aim error relative to the target direction (negative, ipsilesional) and the pre-stroke median. Bottom, time from the cue (cue and water delivered together, gold line), with spout contacts (ticks), 3D-detected licks (first lick bright, later licks pale), and the current frame (white line). Title cards give the epoch-median aim error and its change from pre-stroke. After stroke the first lick is aimed ipsilesionally of the target (epoch median -64^◦^ acutely versus -30^◦^ before stroke), and the error only partly resolves (-46^◦^ subacutely and chronically).

**Movie S2. Videofluoroscopic swallowing before and after mild and severe VLS stroke.** Lateral videofluoroscopy of head-fixed mice drinking barium contrast (dark) from a spout, before stroke (left) and on post-stroke day 1 (right), side by side in real time; mouse facing left. First, mild stroke (F1; 17 fps before, 32 fps after stroke): the mouse continues to lick and each swallow looks normal, but swallows are less frequent (9 versus 17 in 25 s). Second, severe stroke (F6; 17 fps): before stroke, the mouse licks rhythmically and swallows about once per second, each bolus collecting briefly in the pharynx before passing into the esophagus; after stroke, barium dispensed onto the mouth is held in the oral cavity for about 10 s before the first swallow, a drop hangs from the spout tip without being cleared, barium remains in the pharynx between swallows, and licking attempts at the spout take in little or no barium; five swallows occur in 37 s, against 40 before stroke. The post-stroke severe panel joins three segments of the same session (cuts marked on screen). In post-stroke sessions the spout was positioned closer to the mouth, such that a deficit in tongue protrusion would not limit access to the barium and confound the swallowing measures.

## Supplementary Figures

**Supplementary Figure S1.**
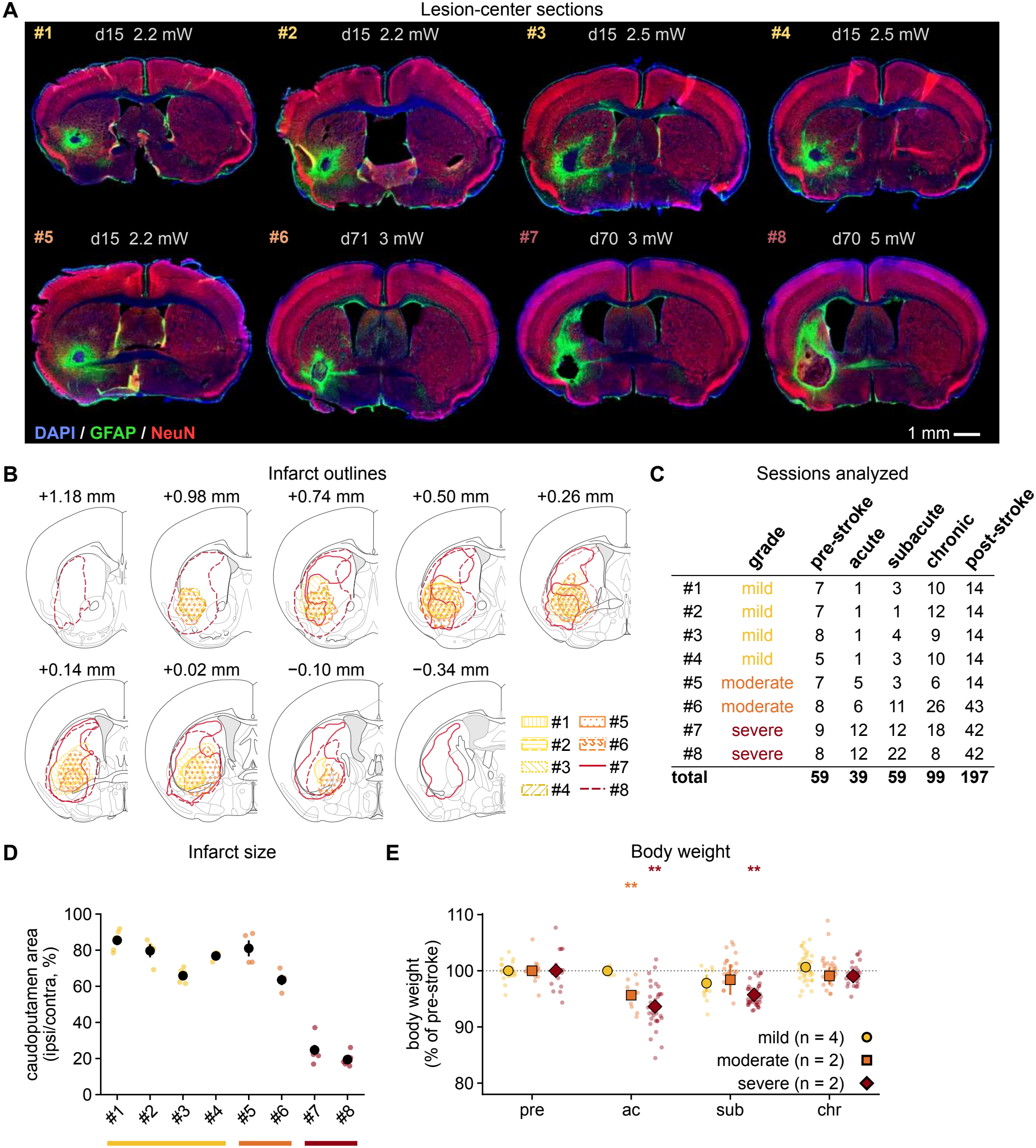
Infarct extent, infarct size, and body weight in the two-tone cohort. (A) One lesion-center coronal section per animal (#1-#8, labels colored by severity grade), immunostained for DAPI (blue), GFAP (green), and NeuN (red); lesion shown in the left hemisphere; all sections at the same scale (scale bar, 1 mm); fiber illumination power listed. (B) Infarct outlines from every animal, overlaid on coronal plates of the Paxinos and Franklin mouse brain atlas from +1.18 to -0.34 mm relative to bregma. Colors give the severity grade (yellow, mild; orange, moderate; red, severe), and line style and fill distinguish animals within a grade; faded outlines, interpolated between flanking sections (Methods). Mild infarcts are confined to ventrolateral caudoputamen, whereas severe infarcts extend dorsally through most of the caudoputamen and span the full range shown. (C) Behavioral sessions analyzed per animal and recovery epoch (pre-stroke, all pre-stroke task sessions), before the minimum trial or lick counts of individual panels (Methods). (D) Infarct size: ipsilesional relative to contralesional caudoputamen area per animal (%; lower = larger infarct); faded points, sections; black, animal mean ± SEM across sections; colored bar below the animal labels, severity grade. (E) Body weight by recovery epoch (% of the animal’s mean over its pre-stroke behavioral sessions, the baseline of Fig. 1E-G); faded points, animal-days; markers, mean of the animals’ epoch means ± SEM across animals, per grade; ** as in Fig. 1E, with animal-days as sessions (BH-FDR across the nine grade × epoch cells; Methods). pre, pre-stroke; ac, acute; sub, subacute; chr, chronic.

**Supplementary Figure S2.**
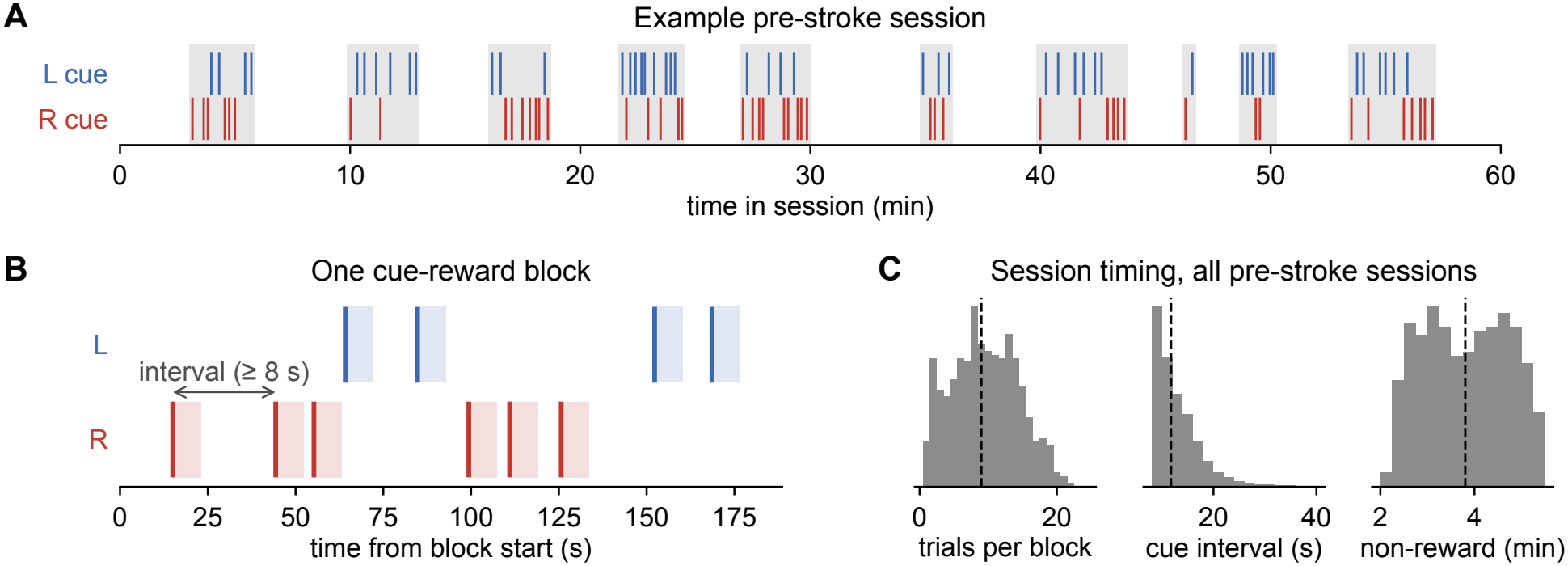
Structure of the two-tone task session. (A) One pre-stroke session (#4) over the 60-min recording. Each left (blue) or right (red) cue-reward trial is a tick; 96 trials fall in 10 cue-reward blocks (gray), separated by non-reward blocks with no cue or reward. (B) One cue-reward block (10 trials). The 200-ms tone and the water reward for the cued side are delivered together (line), and shading marks the spout-contact response window (0 to 8 s; licks counted from 70 ms; Methods). Consecutive cues are at least 8 s apart. (C) Across all pre-stroke sessions (n = 59, 8 animals), trials per cue-reward block, cue-to-cue interval within a block, and duration of the non-reward blocks; dashed lines, medians. Sessions contained a median of 96 trials (range 72-97).

**Supplementary Figure S3.**
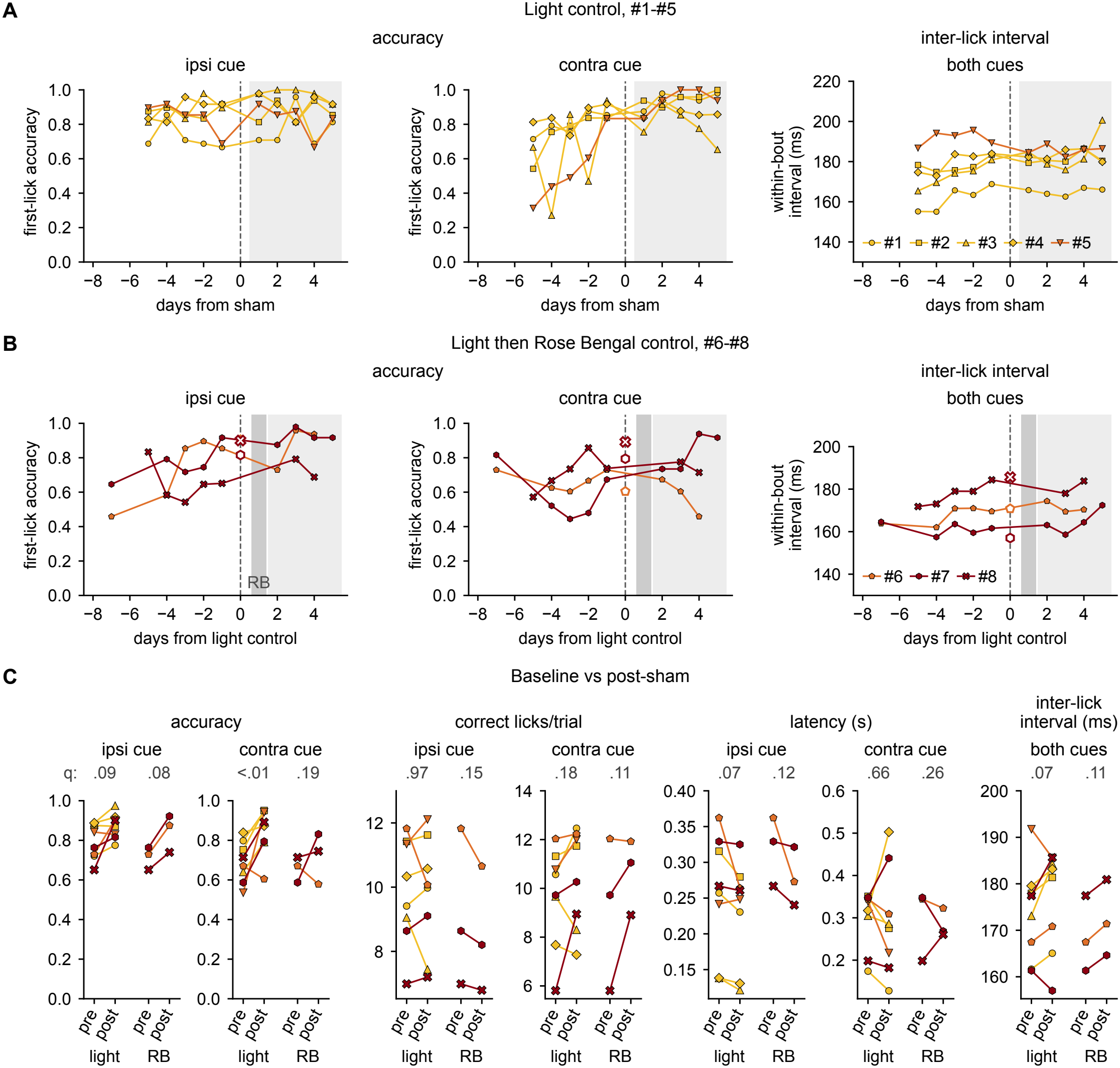
Sham controls in the two-tone cohort. (A) Light control in #1-#5 (intraperitoneal saline followed by fiber illumination as for stroke), first-lick accuracy on ipsilesional-cue (left) and contralesional-cue (middle) trials and within-bout inter-lick interval (ILI, both cues; right) by day relative to the sham (dashed line); unshaded, the last five pre-sham sessions (baseline); shaded, post-sham days 1-5. (B) In #6-#8, light control during the session on day 0 (dashed line; open markers, trials after minute 15 of that session) and Rose Bengal without illumination during the session on day 1 (gray band), followed by the remaining pre-stroke sessions (shaded). (C) Per-animal means of the baseline and post-sham sessions for each endpoint. Left pair (light), light control in #1-#8 (sessions as in A, B); right pair (RB), Rose Bengal control in #6-#8 (sessions after the Rose Bengal day). Numbers above each pair are BH-FDR q values of a session-level permutation test on the change from each animal’s baseline mean (7 endpoints per control). No endpoint worsens after either control; contralesional accuracy rises with training after the light control, and the ILI lengthens slowly with training throughout. Colors, severity grade; marker shape, animal (as in Fig. 2B).

**Supplementary Figure S4.**
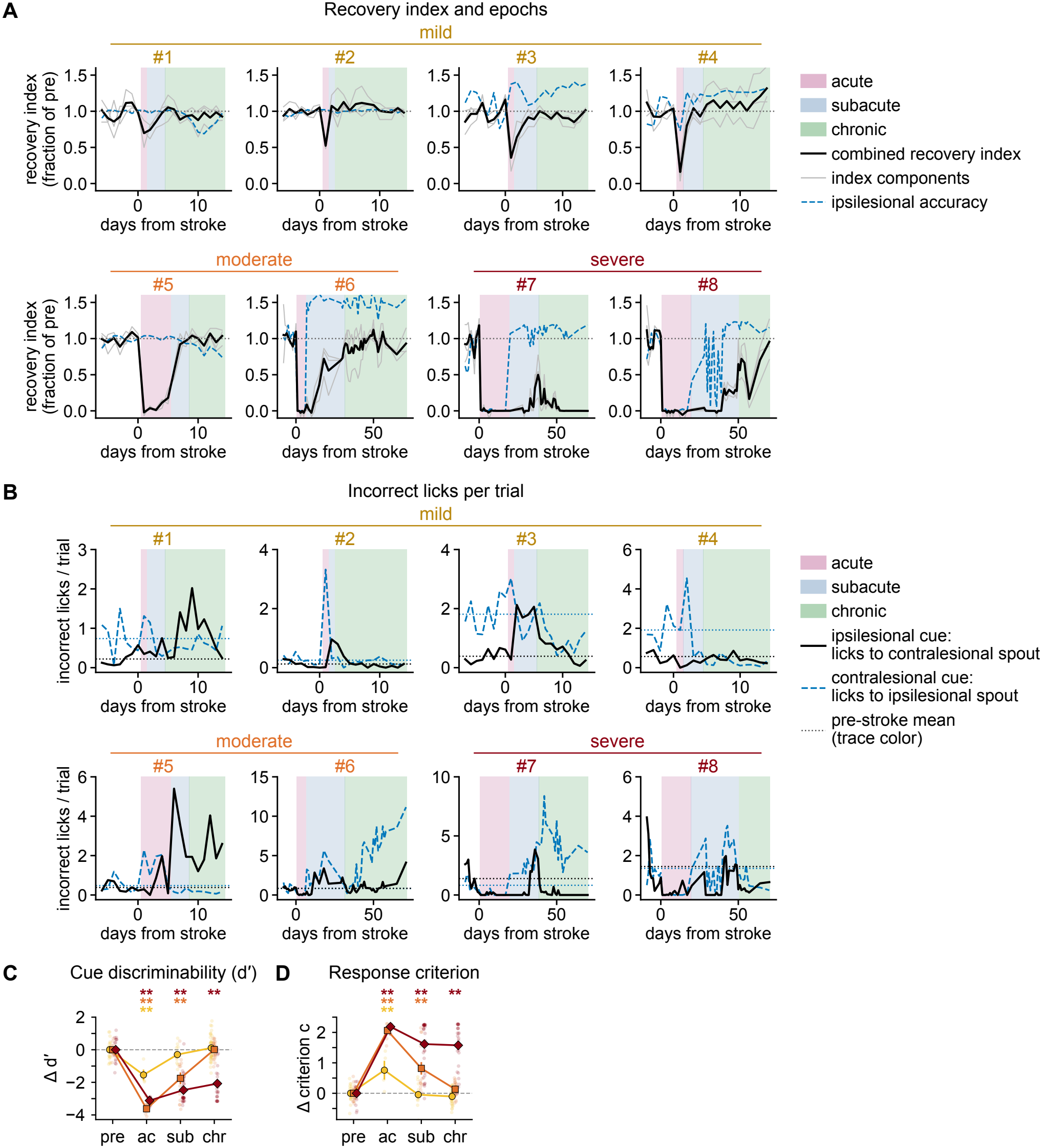
Recovery-epoch criteria and additional measures in the two-tone cohort. (A) Per-animal combined recovery index (black; mean of contralesional first-lick accuracy, contralesional correct licks per trial, and *d*^′^, each relative to baseline; components in gray) and ipsilesional first-lick accuracy (blue, dashed), with the acute, subacute, and chronic epochs used throughout (shaded; Methods). (B) Incorrect licks per trial (spout contacts from 70 ms to 8 s after the cue, as in Fig. 1F) by day, per animal, comprising licks to the contralesional spout on ipsilesional-cue trials (black) and licks to the ipsilesional spout on contralesional-cue trials (blue, dashed); dotted lines, each trace’s pre-stroke mean; epochs shaded as in A; y scales differ between animals. (C) *d*^′^ (cue discriminability) and (D) criterion c (response bias; positive change = ipsilesional bias), change from each animal’s mean pre-stroke session value by grade and recovery epoch; faded points, sessions; markers, mean ± SEM across sessions (display; Methods); ** as in Fig. 1E. pre, pre-stroke; ac, acute; sub, subacute; chr, chronic.

**Supplementary Figure S5.**
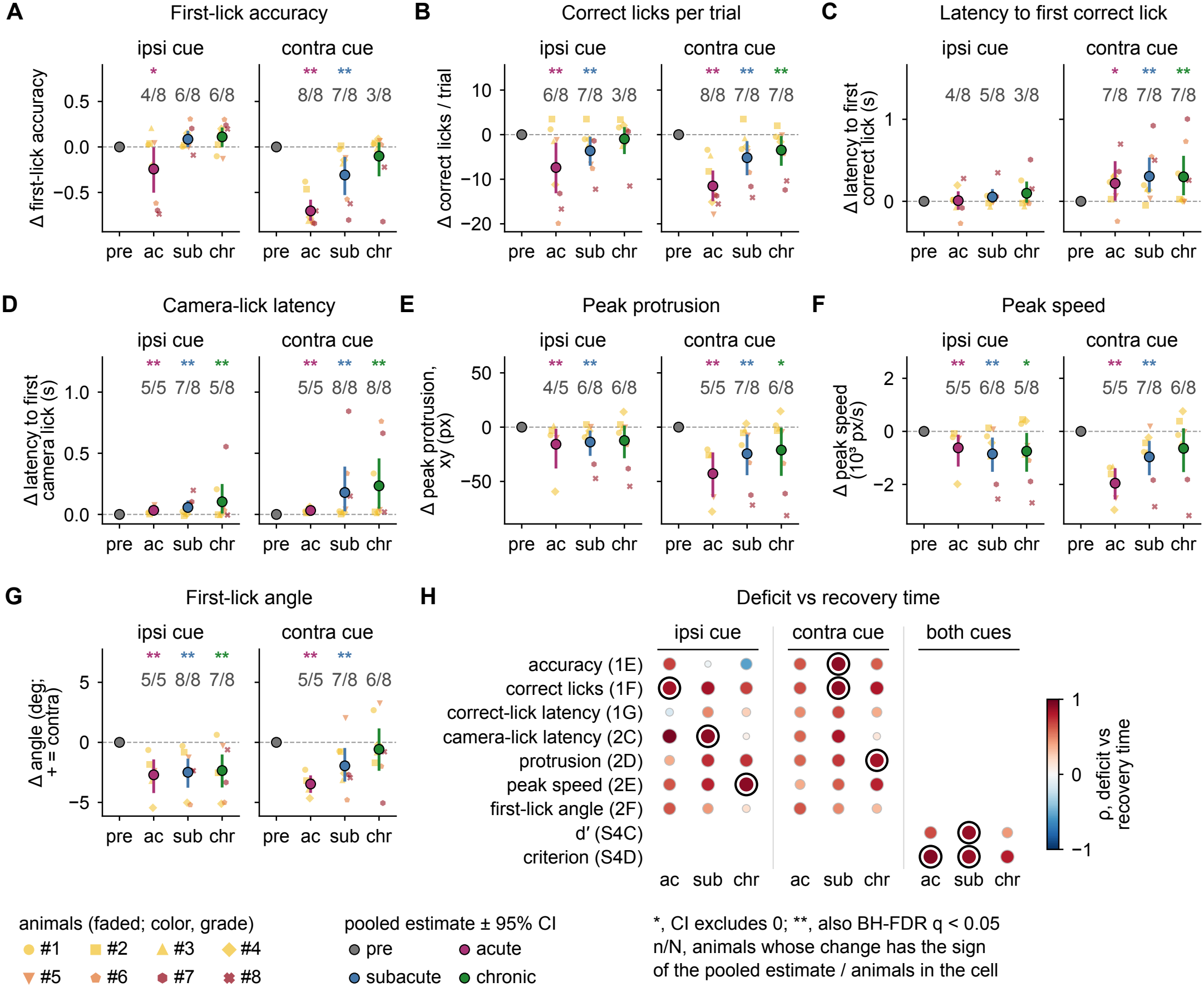
Two-tone changes pooled across severity grades. (A-G) Change from each animal’s pre-stroke mean, on ipsilesional (left) and contralesional (right) cue trials, for the measures of Fig. 1E-G (A-C) and Fig. 2C-F (D-G). Faded points, each animal’s mean change in the epoch (shape, animal; color, severity grade, for description); large markers and bars, estimate and 95% interval of the paired, animal-weighted nested bootstrap across all animals with sessions in the epoch (color, epoch). *, interval excludes 0; **, also BH-FDR q < 0.05 within the measure family (Methods). Numbers, animals whose change has the sign of the pooled estimate / animals in the cell; acute camera-based measures (D-G) include #1-#5, because the severe animals and #6 made too few acute licks. (H) Spearman correlation across animals between each animal’s mean change and the logarithm of its days to recovery (Fig. 1D), for each measure, cue side, and epoch of A-G and for *d*^′^ and criterion (Supplementary Figure S4C, D; both cues); the sign is set such that positive values (red) mean a larger deficit in animals that recovered more slowly; dot size and color, *ρ*; black ring, BH-FDR q < 0.05 across all cells of the matrix (n = 8 animals, 5 for acute camera-based measures). pre, pre-stroke; ac, acute; sub, subacute; chr, chronic.

**Supplementary Figure S6.**
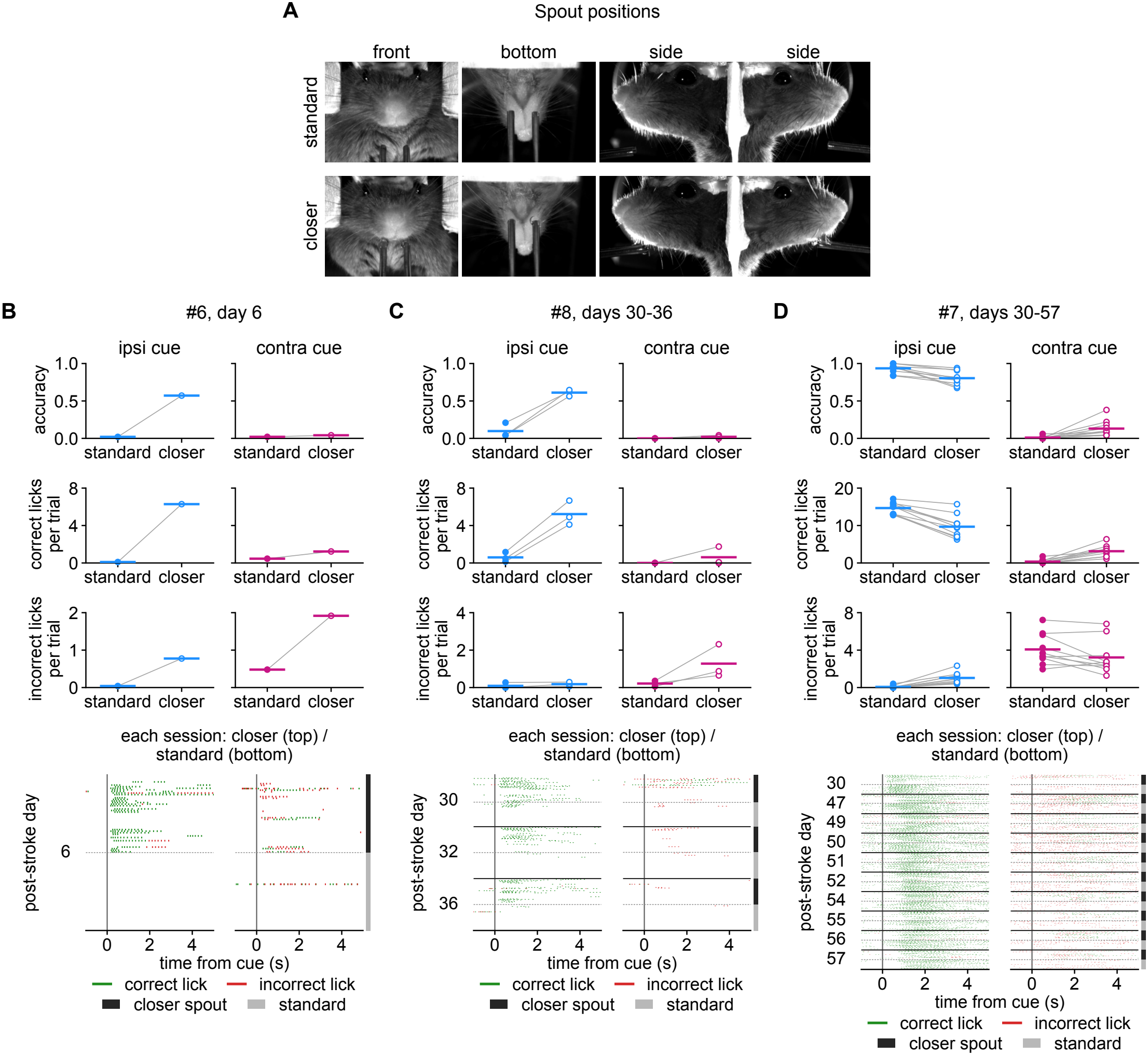
Same-day comparison of the standard and a closer spout position in the three most affected two-tone animals. Examples only: closer-spout sessions were few and not conducted systematically, and no statistics are computed. (A) Standard (top) and closer (bottom) spout position in one animal (#7, post-stroke day 30), front, bottom, and both side cameras (as filmed, not mirrored). (B-D) #6 (B; one session, post-stroke day 6, acute epoch), #8 (C; three sessions, days 30 to 36, subacute), and #7 (D; ten sessions, days 30 to 57, subacute and chronic); in each, the closer-spout session followed a standard session on the same day. Columns, ipsilesional and contralesional cue trials. Rows, first-lick accuracy (all trials of that cue type), correct licks per trial, incorrect licks per trial, and lick rasters (closer-position trials above, standard below, one block per session; green, correct licks, to the spout of the cued side; red, incorrect licks; dot colors in the upper rows, cue side). Filled, standard position; open, closer position; lines connect the two sessions of the same day; bars, means. In the rasters, the bar right of each contralesional-cue raster marks each session’s closer-position trials (dark) and standard-position trials (light). At the closer position, #6 and #8, which made almost no licks at the standard distance on these days, licked mostly to the ipsilesional spout, correctly on ipsilesional cues and incorrectly on contralesional cues; #7, which licked only ipsilesionally at the standard distance, made correct contralesional licks.

**Supplementary Figure S7.**
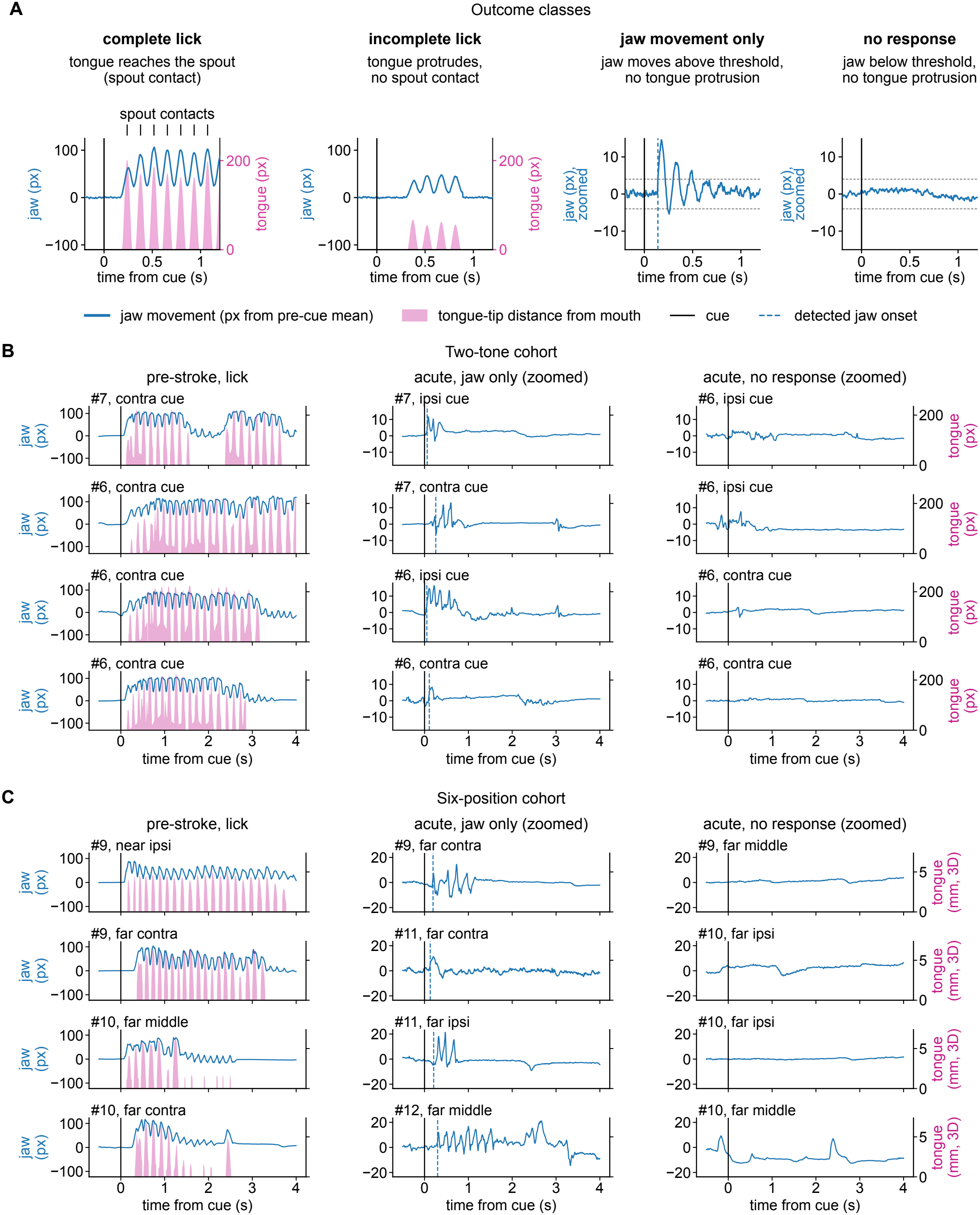
Outcome classes and example trials. (A) Schematic of the outcome classes (idealized traces, −0.2 to 1.2 s from the cue): complete lick, the tongue reaches the spout (ticks, spout contacts); incomplete lick, tongue protrusion without spout contact; jaw movement only, jaw displacement beyond the movement threshold (dashed lines, ±4 px) without tongue protrusion; no response, jaw displacement within the threshold. Line conventions as in B and C. (B, C) Example trials of each outcome class. Jaw (blue line, displacement from the pre-cue mean, px) and tongue (magenta shading, tongue-tip distance from the mouth; zero = in the mouth; two-tone, front camera, px; six-position, fused four-camera 3D position, mm), from 0.5 s before to 4 s after the cue (black line); dashed line, detected jaw-movement onset in the middle column. (B) Two-tone cohort (#7, severe; #6, moderate). (C) Six-position cohort (#9-#12). Panel labels give the animal and the cue side or spout position. Left, pre-stroke licking trials; middle, acute post-stroke trials with jaw movement but no tongue protrusion; right, acute post-stroke trials with no response (jaw axis expanded in both, on the same scale); no-response trials can show small jaw deflections below the movement threshold. Four representative trials per class.

**Supplementary Figure S8.**
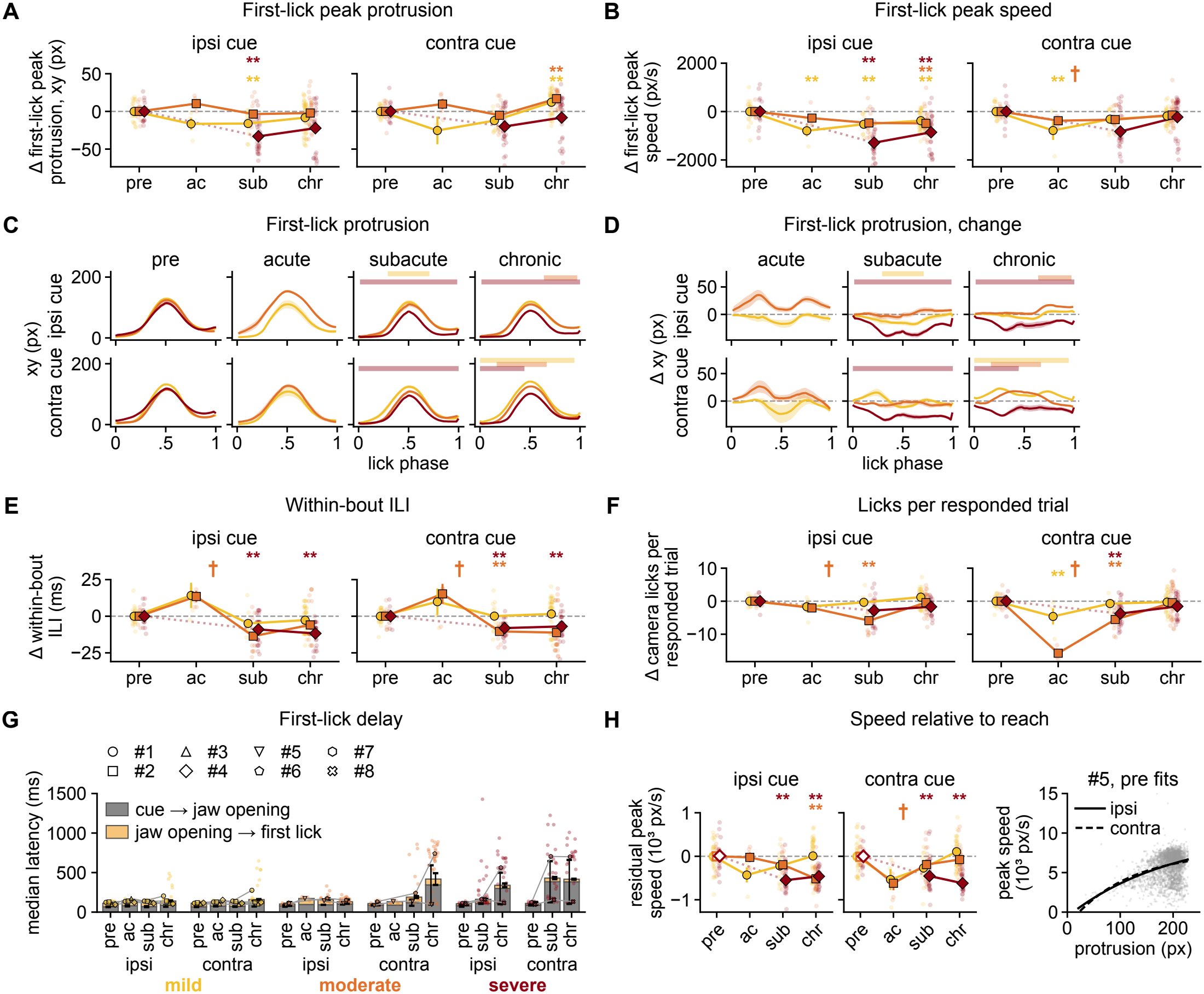
Extent, speed, and timing of licks in the two-tone cohort (colors, severity grade). (A) First-lick peak protrusion (px) and (B) first-lick peak speed (px/s), median over trials in each session (Methods). (C, D) First-lick xy protrusion distance from the mouth over the lick phase, raw (C) and change from pre-stroke (D). (E) Within-bout ILI (ms) and (F) camera-detected licks per responded trial (Methods). (G) Composition of the first-lick delay, shown for each grade, cue side, and epoch as the median time from the cue to jaw opening (gray) and from jaw opening to the first lick (amber; Methods); bars, mean across animals of the per-animal medians; whiskers, ± SEM across animals of each component; markers, per-animal sums (shape, animal; fill, severity grade), with gray lines joining each animal’s epochs; faded points, sessions (session medians of each component, summed; sessions with at least 5 licked trials); severe animals have no acute licks, and moderate acute is one animal (#5); descriptive. In A, B, E, and F, ipsilesional (left) and contralesional (right) cue trials, change from pre-stroke; faded points, sessions (4 acute sessions above the E axis not shown); markers, mean ± SEM across sessions (display; Methods); dotted connector, an epoch without qualifying sessions (severe acute); ** and † as in Fig. 1E (Methods). In C and D, lines, mean across sessions; bands, ± SEM across sessions; translucent bars, phase windows differing from pre-stroke (cluster-based permutation, BH-FDR q < 0.05, Methods; one row per grade); in-mouth frames counted as 0; top row, ipsilesional (ipsi) cue trials; bottom row, contralesional (contra) cue trials. (H) Peak speed relative to reach, given as residual peak speed (10^3^ px/s), the observed peak speed minus the speed expected at the lick’s peak protrusion from the animal’s pre-stroke fit for the same cue side (Methods), ipsilesional (left) and contralesional (right) cue trials. Pre (open markers), held-out pre-stroke sessions, each predicted from a fit to the animal’s other pre-stroke sessions; faded points, session means; markers, mean ± SEM across sessions (display; Methods); ** and † as in A, with the change taken from the animal’s held-out pre-stroke mean. Right, pre-stroke licks of #5 (peak speed against peak protrusion; every fourth lick) with its two per-cue fits (solid, ipsilesional cue; dashed, contralesional cue). pre, pre-stroke; ac, acute; sub, subacute; chr, chronic.

**Supplementary Figure S9.**
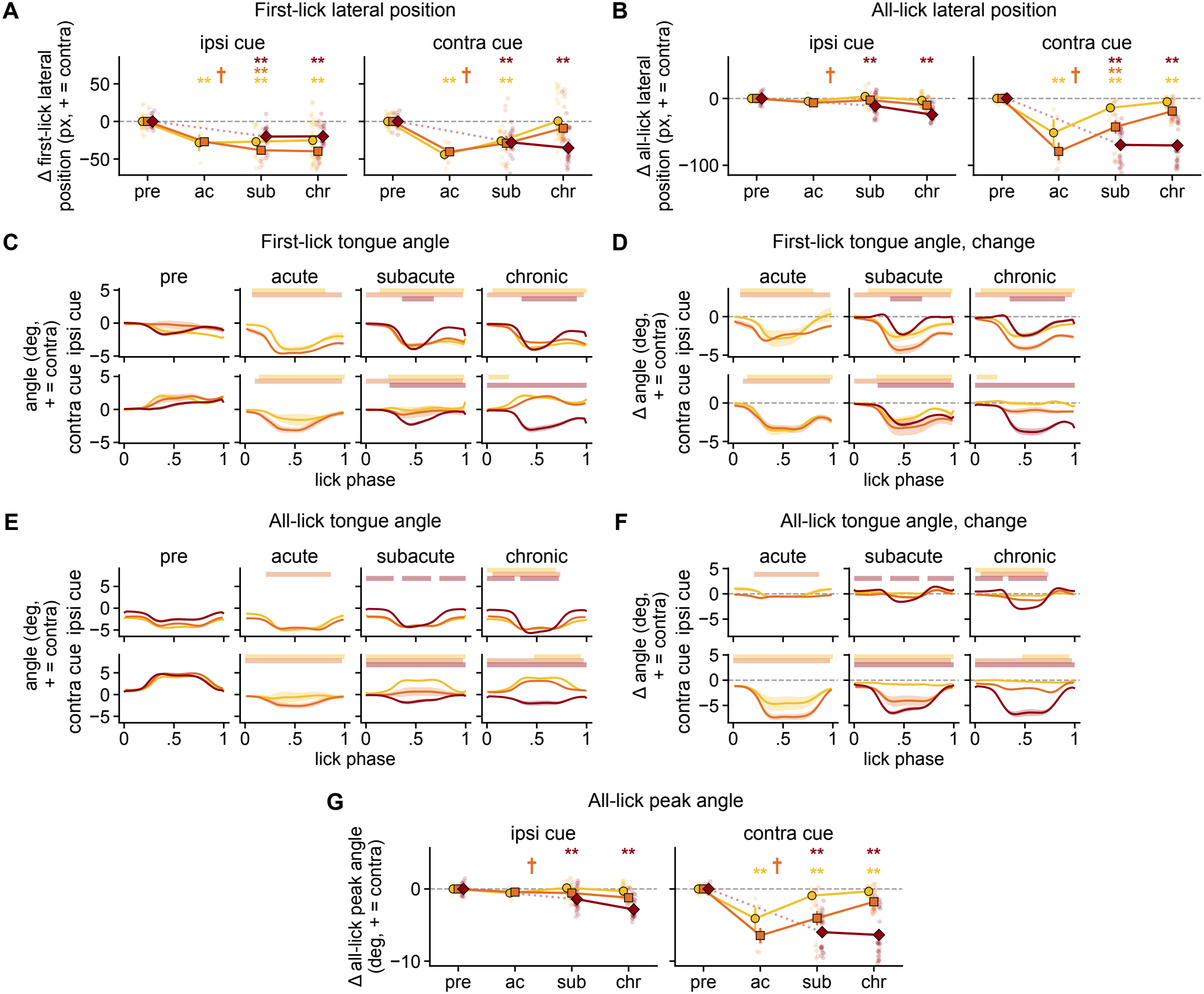
Aim of licks in the two-tone cohort (colors, severity grade; + = contralesional). (A, B) Change from pre-stroke in lateral tongue position (px) at the frame of largest lateral displacement (lick phase 0-0.75), first lick (A) and all licks (B). (C, D) First-lick tongue angle (2D, eye-referenced as in Fig. 2F), raw (C) and change from pre-stroke (D). (E, F) All-lick tongue angle, raw (E) and change from pre-stroke (F). (G) All-lick peak tongue angle, change from pre-stroke (degrees); in mild animals the chronic changes are below 0.5^◦^ on both cue sides, and the contralesional-cue star marks a consistent but very small shift. In A, B, and G, ipsilesional (left) and contralesional (right) cue trials; faded points, sessions; markers, mean ± SEM across sessions (display; Methods); dotted connector, an epoch without qualifying sessions (severe acute); ** and † as in Supplementary Figure S8. In C-F, lines, bands, translucent bars, and rows as in Supplementary Figure S8C, D. pre, pre-stroke; ac, acute; sub, subacute; chr, chronic.

**Supplementary Figure S10.**
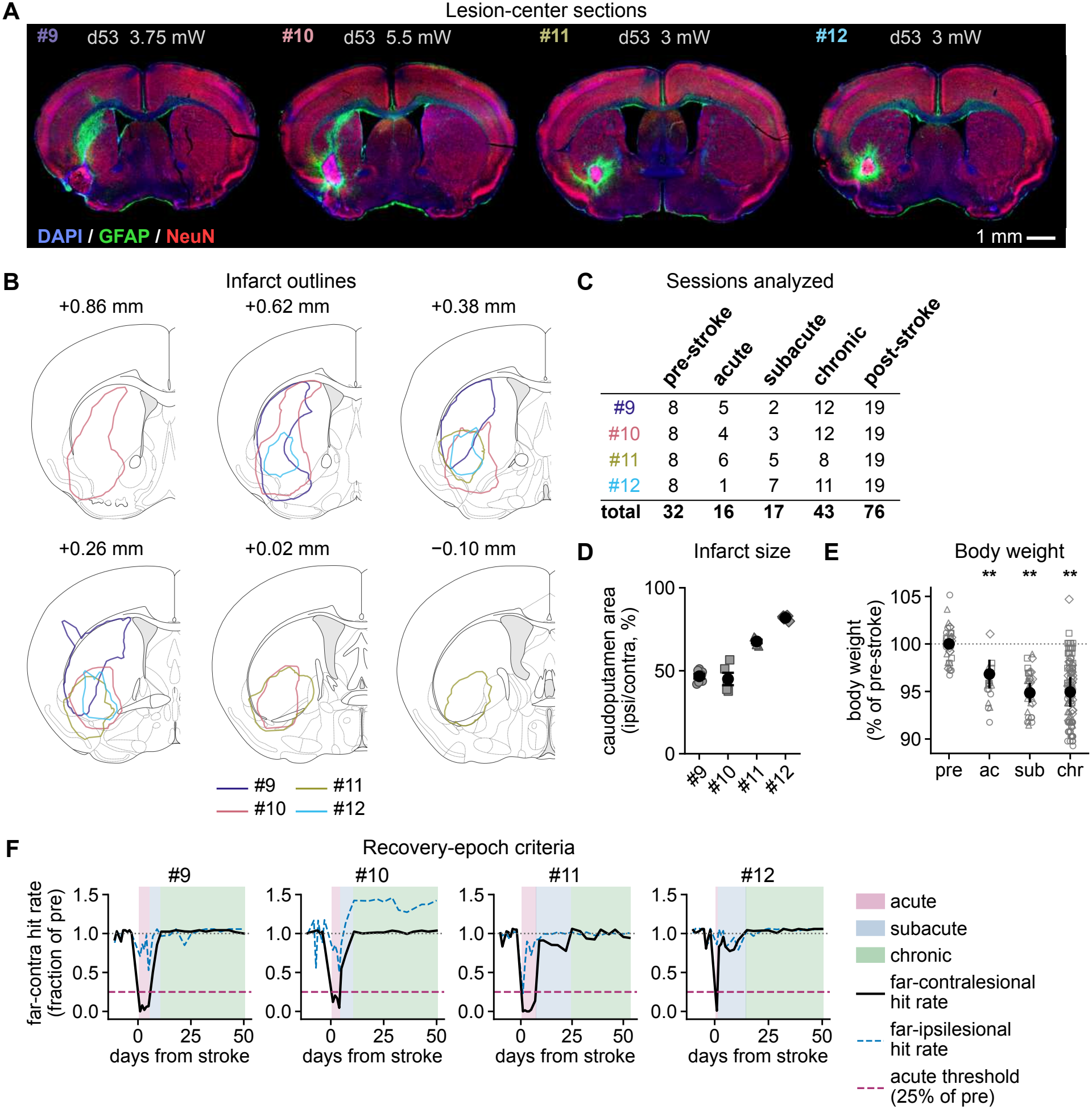
Histology, body weight, and recovery epochs of the six-position cohort. (A) One lesion-center coronal section per animal (#9-#12, labels in the colors of their outlines in B), DAPI (blue), GFAP (green), NeuN (red), lesion on the left (scale bar, 1 mm); perfused on post-stroke day 53 (with the illumination power noted). (B) Infarct outlines of #9-#12 on coronal plates of the Paxinos and Franklin mouse brain atlas (+0.86 to -0.10 mm relative to bregma; lesion shown in the left hemisphere). Each animal is drawn in its own color (outline sourcing in Methods). (C) Behavioral sessions analyzed per animal and recovery epoch, as in Supplementary Figure S1C (animal numbers colored as in B), before the minimum trial or lick counts of individual panels (pre-stroke reference and minimum counts in Methods). (D) Ipsilesional relative to contralesional caudoputamen area in each coronal section (gray, shape by animal), with the mean ± SEM of included sections (black). (E) Body weight by recovery epoch (% of the animal’s mean over its pre-stroke behavioral sessions, the baseline of Fig. 3; ac, acute; sub, subacute; chr, chronic; epochs from F, days between the acute and chronic epochs counted as subacute); faded points, animal-days (shape, animal, as in D); markers, mean of the animals’ epoch means ± SEM across animals; ** as in Supplementary Figure S1E (BH-FDR across the three epochs); #12 contributes a single acute day. (F) Recovery-epoch criteria: far-contralesional (black) and far-ipsilesional (blue, dashed) hit rate on engaged trials (trials before the animal stopped responding; Methods), as a fraction of each animal’s pre-stroke mean, with the derived epochs (Methods); dashed line, 25% of baseline.

**Supplementary Figure S11.**
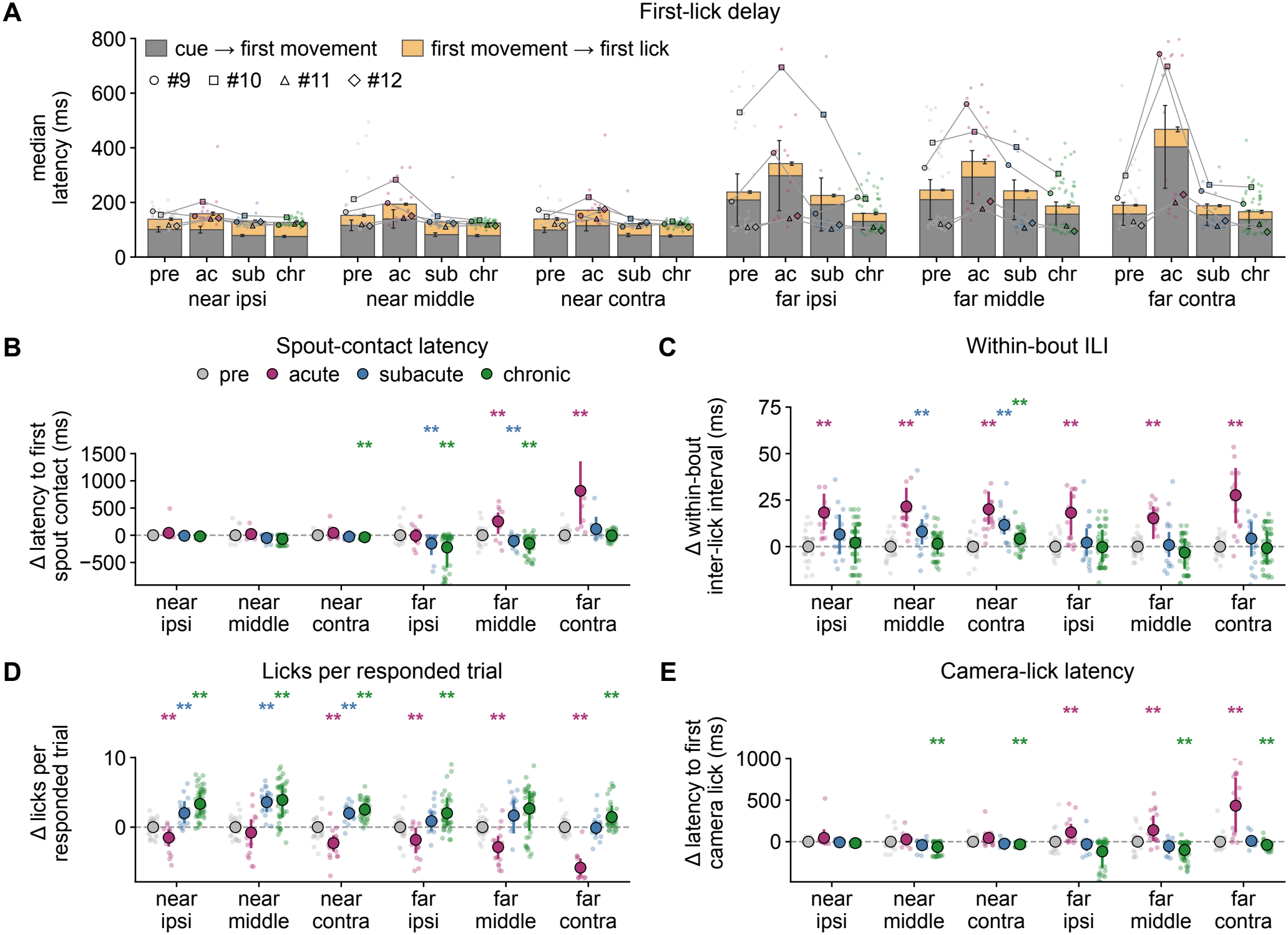
Lick timing, rhythm, and count in the six-position cohort (n = 4). (A) Composition of the first-lick delay, shown for each position and epoch (pre, pre-stroke; ac, acute; sub, subacute; chr, chronic) as the median time from the cue to the first movement (gray) and from the first movement to the first lick (amber), working period. The first movement is the earlier of 3D jaw opening and minimal tongue emergence (Methods), or the first lick when neither preceded it. Bars, mean across animals of the per-animal medians; whiskers, ± SEM across animals of each component; markers, per-animal sums (shape, animal, #9-#12; fill, epoch), with a gray line joining each animal’s epochs at a position; faded points, sessions (sum of the session’s medians of the two components; sessions with at least 5 trials at that position; 2 of 642 above the axis not shown). Descriptive. (B) Latency to the first spout contact (ms; sessions without a contact contribute no value, 3 of 16 far contralesional acute sessions), (C) within-bout ILI, (D) licks per responded trial, and (E) latency to the first camera-detected lick (ms), working period (Methods). In B-E, change from each animal’s pre-stroke mean at the same position; faded points, sessions; markers and bars, paired, animal-weighted nested bootstrap estimate and 95% interval; ** as in Fig. 3.

**Supplementary Figure S12.**
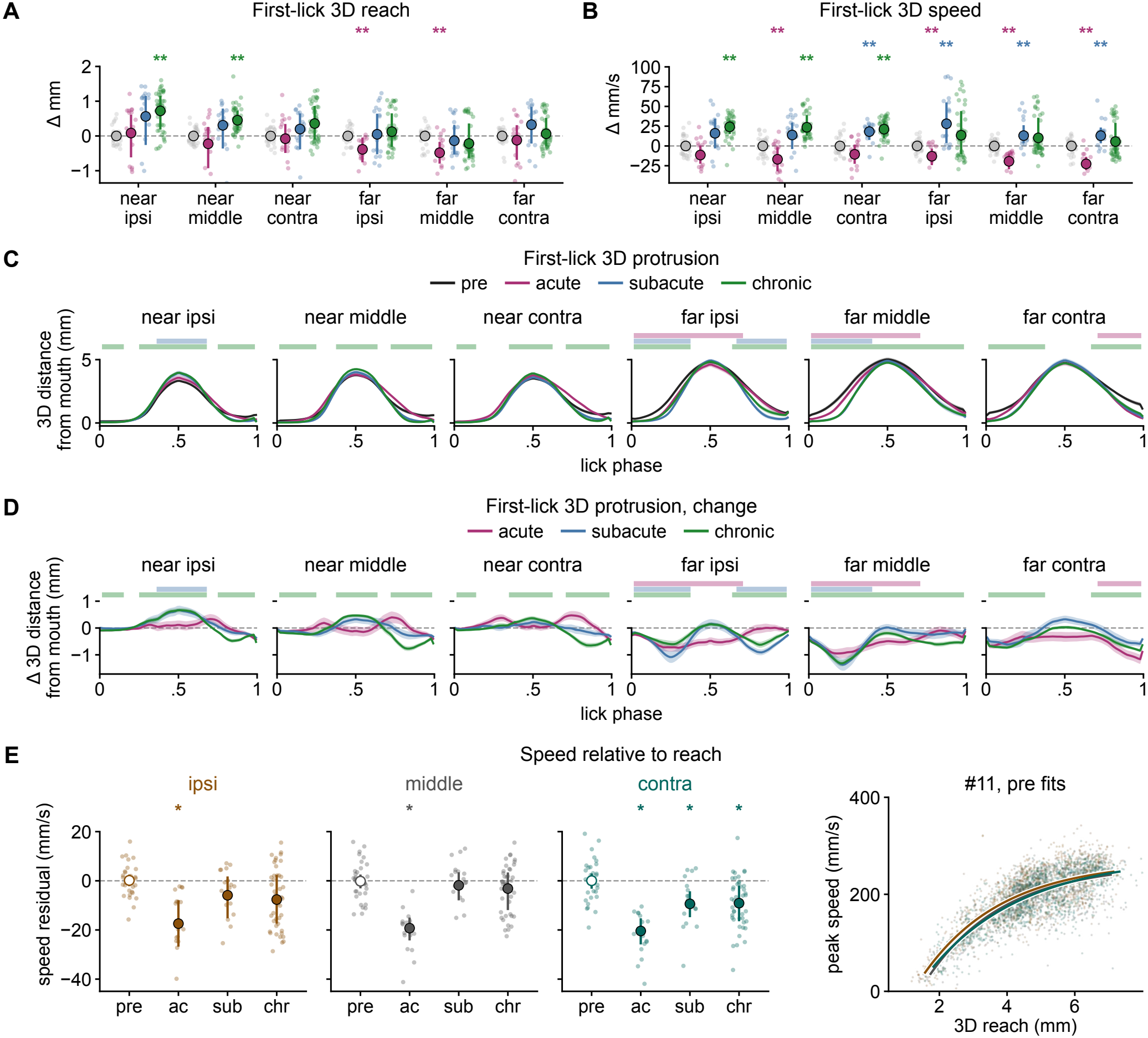
Extent and speed of licks in the six-position cohort (n = 4; colors, epochs; lesion-signed measures + = contralesional). (A) First-lick peak 3D reach (median over trials, per session and position), change from each animal’s pre-stroke mean (mm); faded points, sessions; markers and bars, paired, animal-weighted nested bootstrap estimate and 95% interval; ** as in Fig. 3. (B) First-lick peak 3D tongue speed (lick onset to peak extension; median over trials, per session and position), change from each animal’s pre-stroke mean (mm/s); markers and ** as in A. Later in recovery, the first lick was faster than before stroke at several positions and reached farther at the near ipsilesional and middle targets. (C, D) First-lick 3D protrusion, the distance of the tongue tip from the mouth origin, over the lick phase (Methods; in-mouth frames counted as 0 mm), raw (C) and change from pre-stroke (D), mm; lines, mean across sessions; bands, ± SEM across sessions; translucent bars, phase windows differing from pre-stroke (cluster-based permutation, BH-FDR q < 0.05, Methods; one row per post-stroke epoch). (E) Peak protrusion speed relative to reach, given as residual peak 3D tongue speed (mm/s), observed minus the speed expected at the lick’s reach from the animal’s pre-stroke fit for the same spout side (Methods), at ipsilesional (brown), middle (gray), and contralesional (teal) spouts. Pre (open markers), held-out pre-stroke sessions; faded points, session means; markers and bars, mean over animals and 95% interval of a hierarchical bootstrap over animals and then sessions; * interval excludes 0; dashed line, speed expected for the reach. Right, pre-stroke licks of #11 (peak speed against 3D reach) with its three per-side fits, which nearly overlap. The acute reduction holds with one fit per spout position. pre, pre-stroke; ac, acute; sub, subacute; chr, chronic.

**Supplementary Figure S13.**
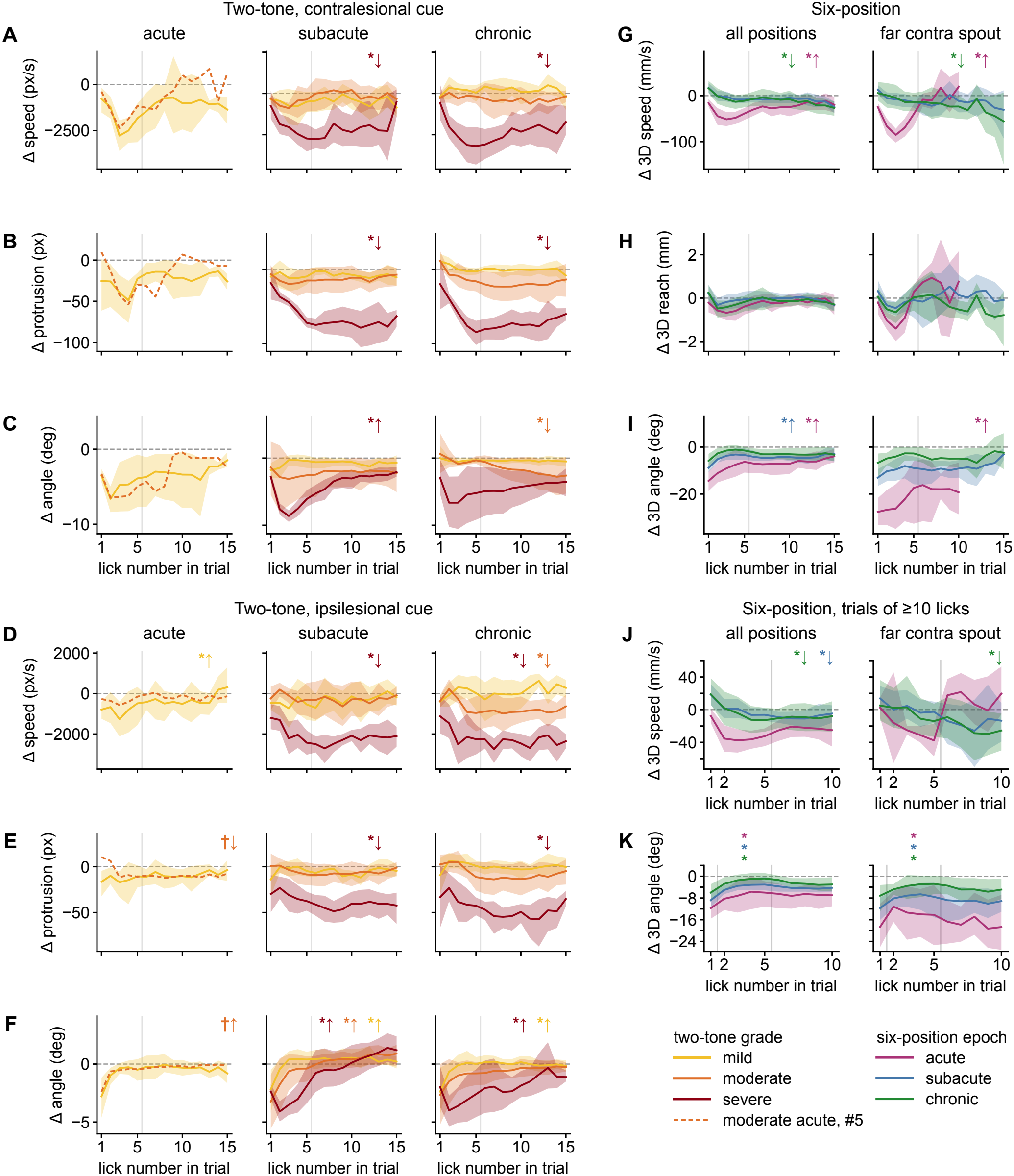
The post-stroke kinematic change depends on the lick’s position in the bout. Change from each animal’s own pre-stroke value at the same lick number (lick order among the post-cue licks of the trial), plotted against lick number (1-15). (A-C) Two-tone cohort (n = 8; colors, severity grade), contralesional-cue trials, by post-stroke epoch (columns), showing (A) peak tongue speed from lick onset to full extension (px/s); (B) peak protrusion, xy distance of the tongue tip from the mouth at the lick peak (px); (C) peak tongue angle (degrees, 2D eye-referenced as in Fig. 2F; positive = contralesional). (D-F) Two-tone cohort, ipsilesional-cue trials, as A-C. (G-I) Six-position cohort (n = 4; colors, epoch), all six positions pooled (left) and the far contralesional spout (right), showing (G) peak 3D tongue speed (mm/s); (H) peak 3D reach (mm); (I) 3D angle (degrees; positive = contralesional). Lines, paired, animal-weighted nested bootstrap estimate (animals, then sessions); bands, 95% interval; dashed line, pre-stroke (0); vertical gray line, between licks 5 and 6. In A-I, * with arrow (top band, colored by grade or epoch) marks where the change at licks 6-15 minus the change at licks 1-5 differs from pre-stroke by both a two-sided session-level MWU test (BH-FDR across this figure’s late-minus-early tests within each cohort, 48 for two-tone and 18 for six-position; q < 0.05) and the bootstrap interval excluding 0; arrow down, the deficit builds over the bout (for angle, the shift becomes more ipsilesional); arrow up, it shrinks. Dashed colored line, moderate acute, animal #5 only, showing that animal’s mean change, without interval; †, single-animal test (Methods). Two-tone, 4 mild, 2 moderate, and 2 severe animals (severe animals made too few acute licks); six-position, 4 animals (31 pre-stroke, 16 acute, 17 subacute, and 43 chronic sessions). Lick numbers above 10 are rarer acutely, because bouts are shorter (median licks per trial at pre-stroke, acute, and chronic, 9.7, 7.3, and 12.5 in the six-position cohort and 13.5, 8.0, and 12.5 in the two-tone cohort). (J) Within-trial speed in the six-position cohort, shown as the change in peak 3D tongue speed (mm/s) from each animal’s own pre-stroke value at the same lick number, lick numbers 1-10, in trials with at least 10 post-cue licks only; all positions (left; per session the mean over positions of the per-position change) and far contralesional spout (right); lines, paired, animal-weighted nested bootstrap estimate; bands, 95% interval; the thin gray line separates licks 1-5 from 6-10. * with arrow (one per epoch) marks where the late-minus-early change differs from pre-stroke by both a session-level MWU test (BH-FDR across the 18 late-minus-early tests of this trial-length-matched analysis; q < 0.05) and the bootstrap interval excluding zero; arrow down, later licks slower. (K) Within-trial aim, the change in 3D tongue angle in the same trials, drawn as in J except that thin gray lines bound licks 2-5. * (one row per epoch) marks where licks 2-5 minus lick 1 differs from pre-stroke by a session-level MWU test (BH-FDR across the 42 within-trial tests; q < 0.05) and the bootstrap interval excludes 0; all marked differences are toward contralesional. Far contralesional acute, 3 sessions from 2 animals.

**Supplementary Figure S14.**
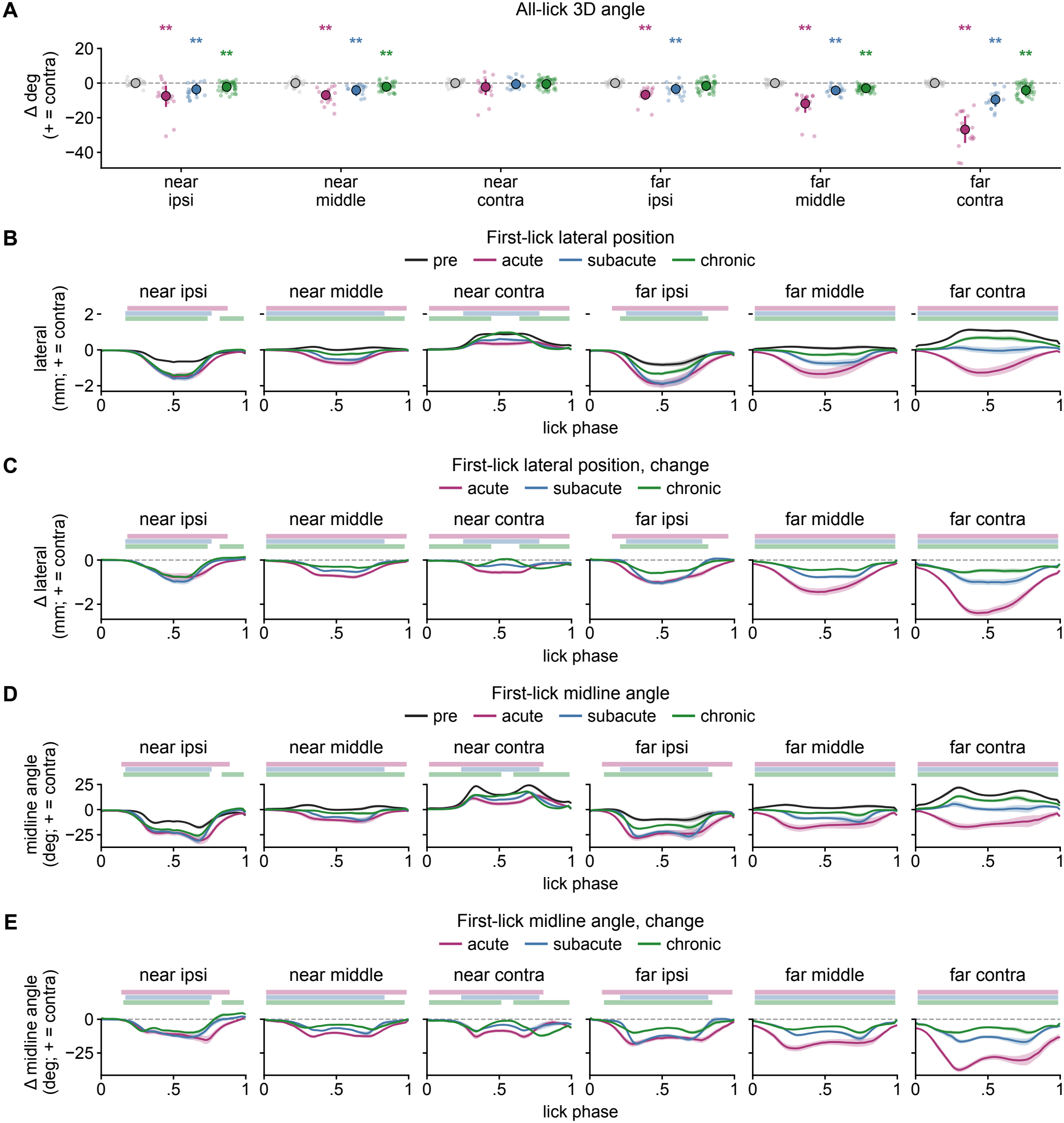
Aim of licks in the six-position cohort (n = 4; colors, epochs; + = contralesional). (A) All-lick 3D angle by spout position, change from pre-stroke (degrees; positive = contralesional), on the sessions and spouts that meet both lick thresholds; faded points, sessions; markers and bars, paired nested bootstrap estimate and 95% interval; ** as in Fig. 3. (B, C) First-lick lateral tongue position over the lick phase (phase as in Supplementary Figure S12C, D; in-mouth frames counted as 0), raw (B) and change from pre-stroke (C), mm. (D, E) First-lick 3D midline angle over the lick phase (phase as in B, C; in-mouth frames counted as 0^◦^; + = contralesional), raw (D) and change from pre-stroke (E). E is the six-position counterpart of Supplementary Figure S9D; the angle definitions differ (3D midline angle here, 2D eye-referenced angle there), and magnitudes are therefore not directly comparable. In B-E, lines, mean across sessions; bands, ± SEM across sessions; translucent bars, phase windows differing from pre-stroke (as in Supplementary Figure S12C, D).

**Supplementary Figure S15.**
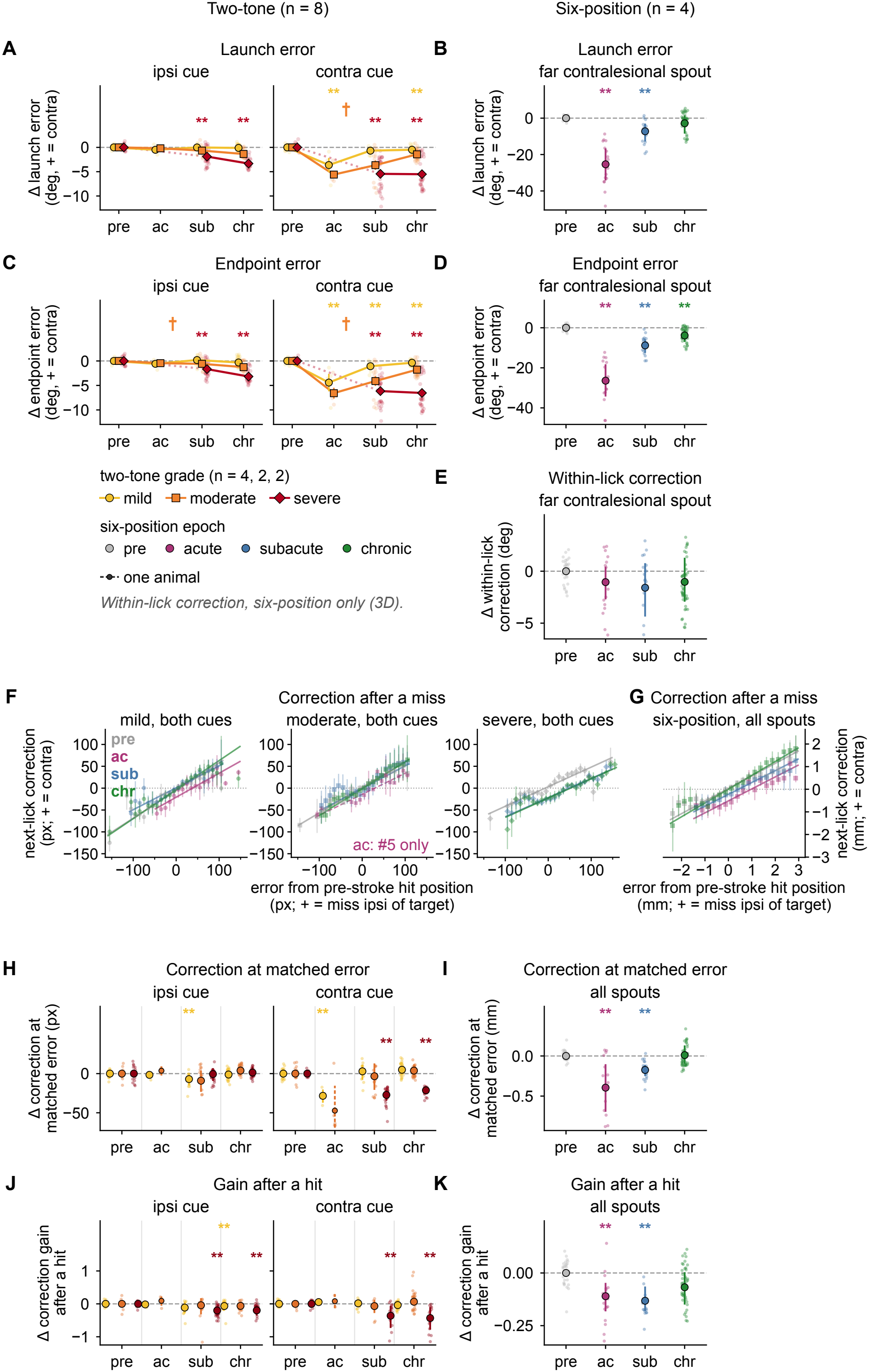
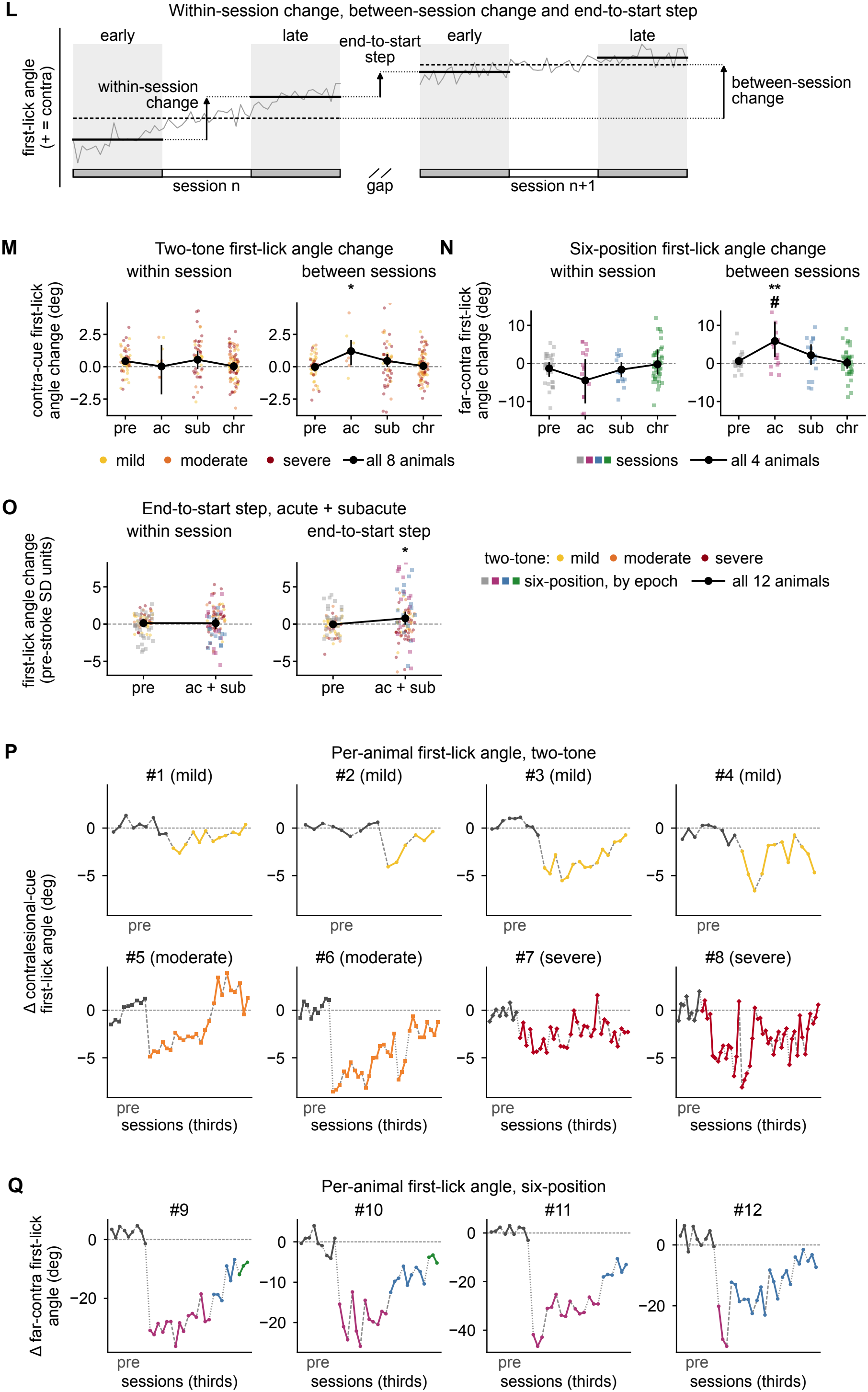
How lick aim recovers in the two cohorts. Left, two-tone cohort (n = 8; colors, severity grade; 2D eye-referenced angles as in Fig. 2F; px). Right, six-position cohort (n = 4; colors, epoch; 3D angles as in Fig. 3G; mm). Values are changes from each animal’s pre-stroke sessions; + = contralesional. (A, B) Launch error (first 12 ms of protrusion) and (C, D) endpoint error (extension peak), relative to the animal’s pre-stroke licks that contacted the same spout; six-position, far contralesional spout. (E) Within-lick correction (endpoint minus launch error), six-position only (Methods). (F, G) Next-lick correction after a miss against the error from the pre-stroke hit position (+ = miss ipsilesional of the target), for two-tone by grade, both cues (F), and six-position, all spouts (G). Points, animal-weighted bin means with 95% nested bootstrap intervals; lines, the mean gain fit of the epoch’s sessions (Methods). Parallel, lower lines mean that correction still scaled with the error but landed ipsilesionally by a constant amount (intercepts tested in Fig. 4E). (H, I) Correction after a miss at matched error, relative to the animal’s pre-stroke misses of the same size. (J, K) Correction gain after a hit, the control for the gain after a miss in Fig. 4D, defined as the slope of the next lick’s lateral correction on the lateral error of a lick that contacted the spout (1 = back on target); a lower gain means that the next lick repeated more of that lick’s offset (Methods). (L) Schematic of the three measures of session-to-session change (illustrative values). The scored first licks of each session were divided into early, middle, and late thirds in trial order (shaded); solid bars, third means; dashed lines, session means. The within-session change is the late minus the early third of a session, the between-session change is the difference of consecutive session means (as in M, N and Fig. 4F), and the “end-to-start step” is the early third of a session minus the late third of the preceding session. (M, N) First-lick angle change within a session and between consecutive sessions, in degrees. M, two-tone, contralesional cue; N, six-position, far contralesional spout (both cohorts on each animal’s pre-stroke scale in Fig. 4F). (O) Within-session change (left) and end-to-start step (right) before stroke (pre) and in the acute and subacute epochs pooled (ac + sub), all 12 animals, in units of each animal’s pre-stroke between-session variability as in Fig. 4F; black, mean of animals and 95% nested bootstrap interval. Session pairs were consecutive sessions of an animal, both before or both after stroke, assigned to the epoch of the earlier session. The pooled window was a single follow-up comparison, chosen because the between-session change improved in these two epochs (Fig. 4F); no single-epoch interval excluded 0. (P, Q) Per-animal course of the first-lick angle. P, two-tone, contralesional cue, acute and subacute; Q, six-position, far contralesional spout, days 1-14. Each session is drawn as its early, middle, and late thirds of first licks (solid), joined across consecutive days (dashed) or longer gaps (dotted); gray, the last three pre-stroke sessions. Faded points, sessions (sessions or consecutive-session pairs in M-O). Markers, mean ± SEM across sessions in two-tone A and C; elsewhere, paired animal-weighted nested bootstrap estimate and 95% CI; small marker with dashed CI, a single animal (two-tone moderate acute, #5); dotted connector, no qualifying sessions (severe acute). In A-E and H-K, ** indicates a session-level MWU test with BH-FDR q < 0.05 and bootstrap interval excluding 0 (families defined in Methods); †, one animal (session rank test q < 0.05 and within-animal CI excluding 0). In M-O, * indicates that the interval of the change from pre-stroke excludes 0. In M and N, **, also BH-FDR q < 0.05 across the cohort’s nine cells; #, between-session change exceeds within-session change. pre, pre-stroke; ac, acute; sub, subacute; chr, chronic.

**Supplementary Figure S16.**
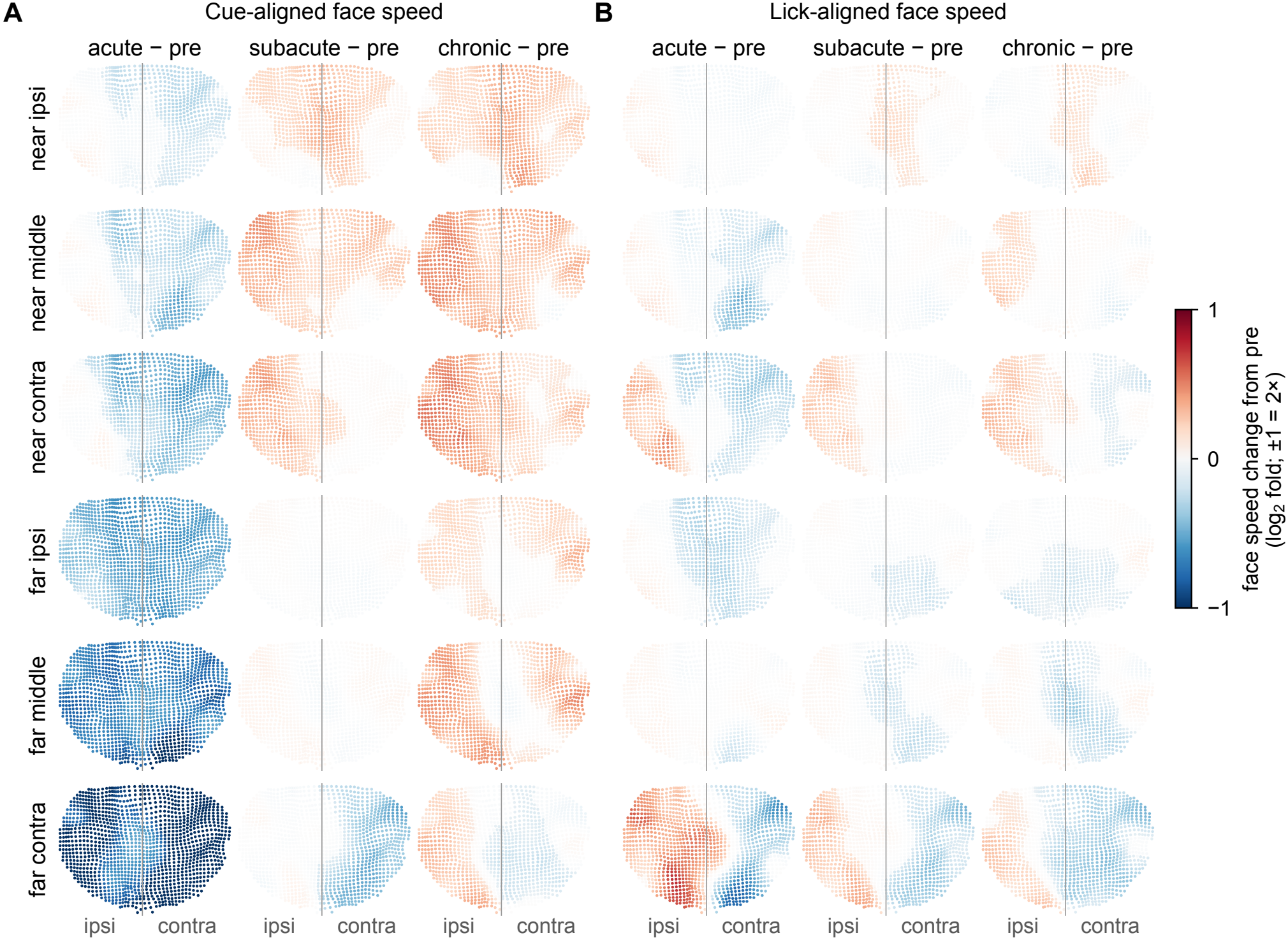
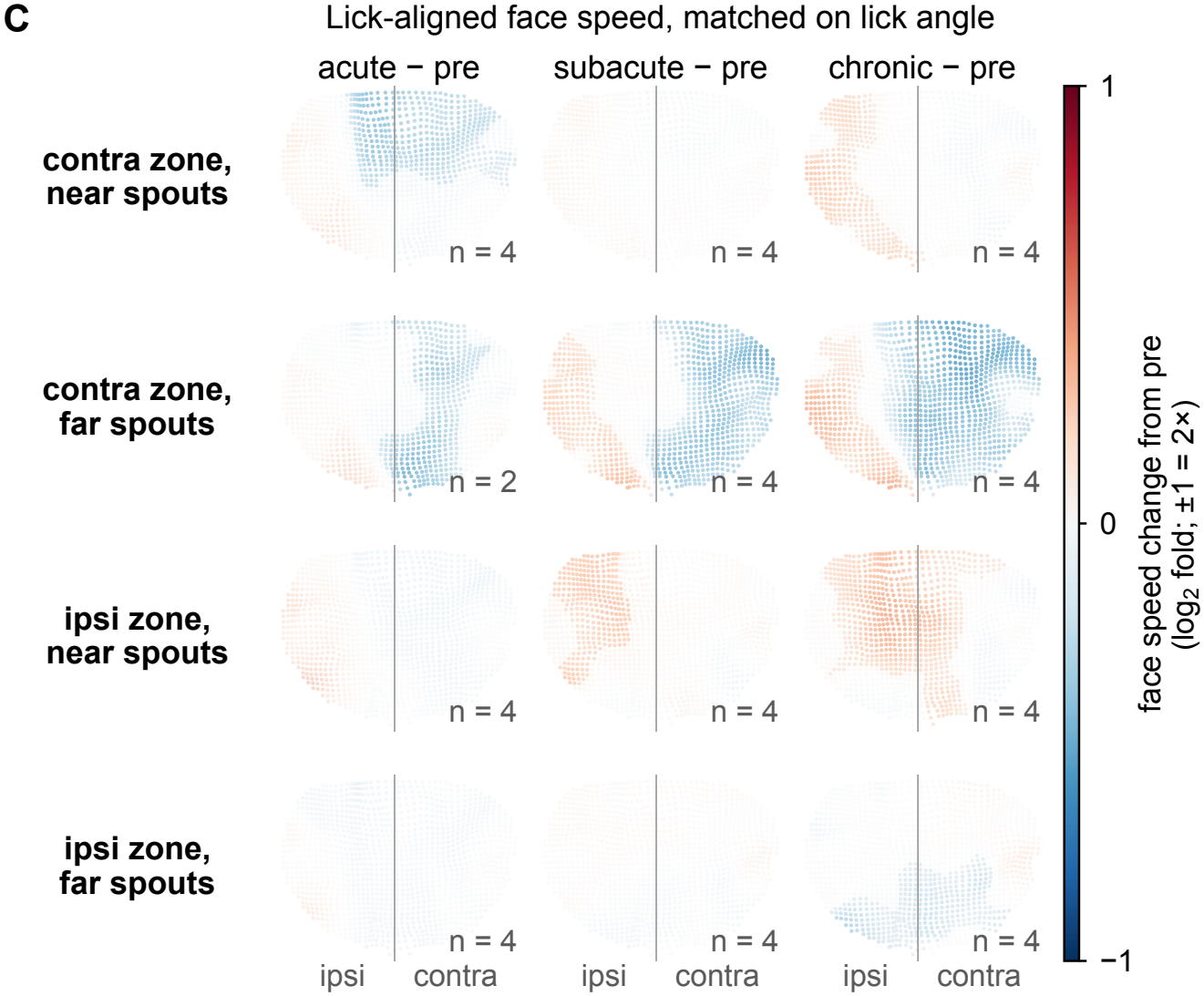
Face movement speed in the six-position cohort (n = 4), aligned on the cue (A; 0 to +2 s; working-period trials) and on licks detected by the four cameras that peaked at least 70 ms after the cue (B; -0.1 to +0.2 s around each lick; Methods), at each spout position (rows) and in each post-stroke epoch relative to pre-stroke (columns). Maps are mirrored such that the ipsilesional side is on the left. Color, change in face movement speed (2D xy displacement) per mesh point (log_2_ ratio, mean of animals); faded points lie outside permutation clusters differing from pre-stroke (p < 0.05; Methods); vertical line, facial midline. The far-contralesional row of B includes every such lick, whether or not it contacted the spout (Fig. 5B shows successful licks only). (C) Lick-aligned face speed after matching on lick angle, with post-cue post-stroke licks grouped by landing zone (3D lick angle; contralesional, *>*+10^◦^; ipsilesional, *<* −10^◦^; any target spout) and by the distance ring of the target spout (rows), each compared with the same animal’s pre-stroke licks in the same zone and ring, reweighted to the post-stroke angle distribution (Methods); n, animals per map; faded points as in A and B; scale as in B.

**Supplementary Figure S17.**
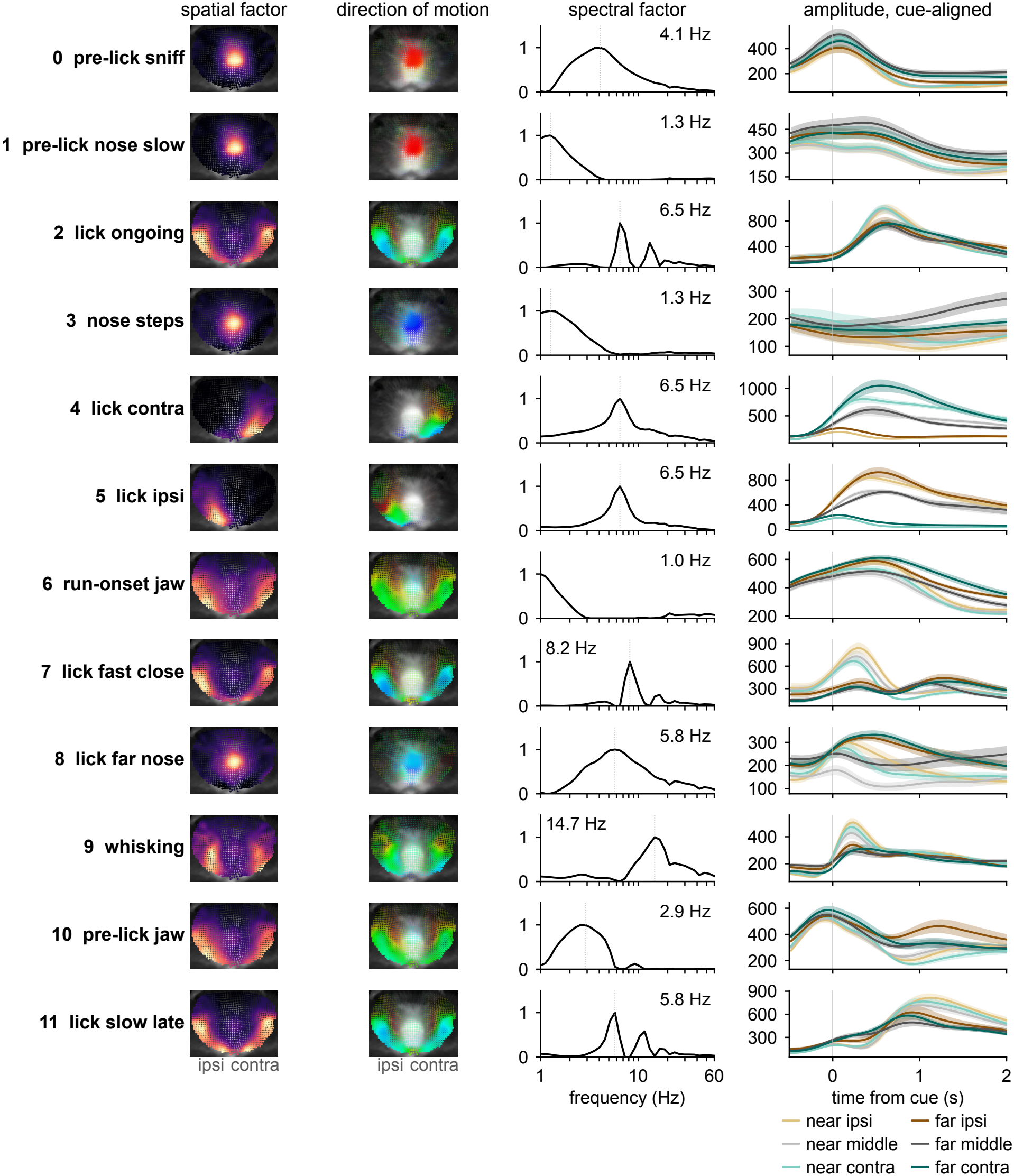
The twelve fixed face-rhythm components fit to the pre-stroke sessions of the six-position cohort (rows, components 0-11). Face maps are mirrored such that the ipsilesional side is on the left. Columns: spatial factor, the weight of each point on the face, direction of motion (hue from the angle of each point’s motion, with blue lateral, green oblique at 45^◦^, and red vertical; opacity scales with the spatial weight), spectral factor (peak frequency noted), and temporal factor, the cue-aligned amplitude on pre-stroke trials by spout position (lines, mean across pre-stroke sessions; bands, ± SEM across sessions). Component names: lick contra and lick ipsi are the contralesional and ipsilesional lick components; in the shape analyses, pre-lick sniff and pre-lick nose slow are merged as pre-lick nose, and pre-lick jaw and run-onset jaw are matched separately (Fig. 5G, H; Methods). Temporal amplitude is computed with symmetric spectral windows, as in Fig. 5C, such that traces rise before movement onset. “Pre-lick” components are strongest at the start of lick bouts; on the face mesh their movement begins with jaw opening, about 0.1 s before the tongue emerges.

**Supplementary Figure S18.**
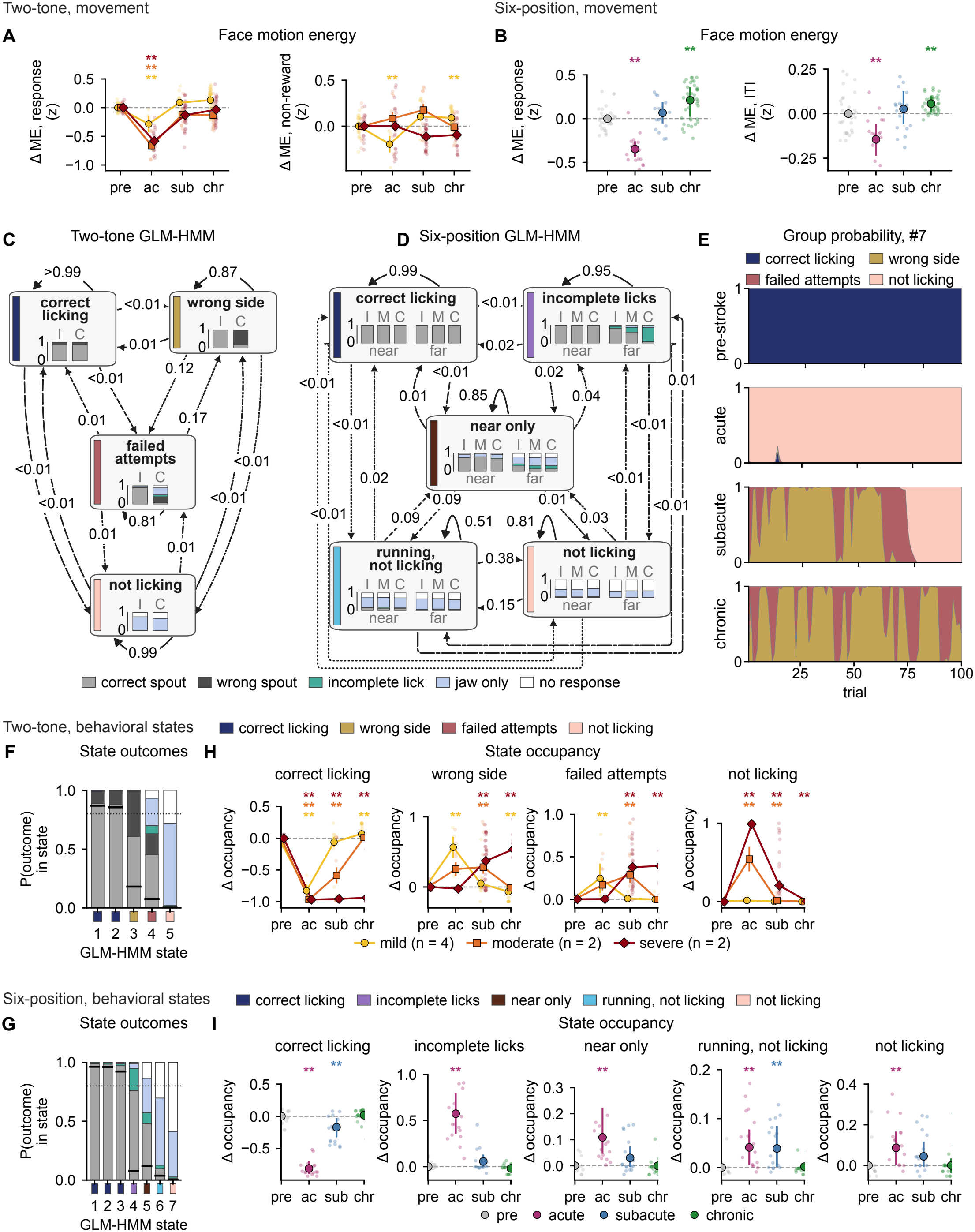
Behavioral states and orofacial movement before and after stroke. (A) Two-tone cohort, change in face motion energy in the response window (0-3.5 s after the cue; left) and between response blocks (right; non-reward blocks; Methods). (B) Six-position cohort, change in motion energy in the response window (0-3.5 s after the cue; left) and between trials (right; spout docked between trials, excluding frames around licks; Methods); the six-position task has no non-reward blocks. In A and B, motion energy is z-scored to each animal’s pre-stroke frames. (C, D) GLM-HMM state groups, two-tone (C) and six-position (D) models (Methods). Each box shows the group’s outcome probabilities per stimulus as stacked bars (I, ipsilesional; M, middle; C, contralesional cue or spout; near and far spouts in D; in D, a correct spout is a spout contact). Arrows give the transition probabilities per trial between groups, including the probability of staying (self-loops), fit to all sessions (pre- and post-stroke pooled); each pair of groups has its own line style. (E) Posterior probability of each group across one session in a two-tone animal (#7) before stroke, acutely, subacutely, and chronically. State switches per 100 trials rose from about 1 before stroke to 5-8 in mild and moderate and 11-14 in severe two-tone animals once licking returned (mostly between “wrong side” and “failed attempts”), and from 2.4 to 10.9 acutely in the six-position cohort (mostly between “not licking” and “running, not licking”). (F, G) Outcome probabilities of each state (five in F, seven in G), ordered by the probability of a correct spout, with each state’s group (square); black tick, the lowest probability of a correct spout across stimuli; dotted line, 0.8, the threshold for “correct licking”. (H, I) Change from pre-stroke in the occupancy of each group (session mean posterior). Motion energy: two-tone (A), tongue, jaw, nose, whisker, and eye keypoints; six-position (B; n = 4), tongue, jaw, and nose keypoints averaged with face-rhythm. Faded points, sessions (5 sessions above the axes not shown); two-tone markers, mean ± SEM across sessions by grade (display; Methods); six-position markers, paired nested bootstrap estimate and 95% interval. All epochs are shown; two-tone acute points rest on few sessions (mild, 4; moderate, 11; severe, 24). ** session-level MWU test q < 0.05 (BH-FDR within each panel family) and bootstrap interval excluding zero (Methods).

**Supplementary Figure S19.**
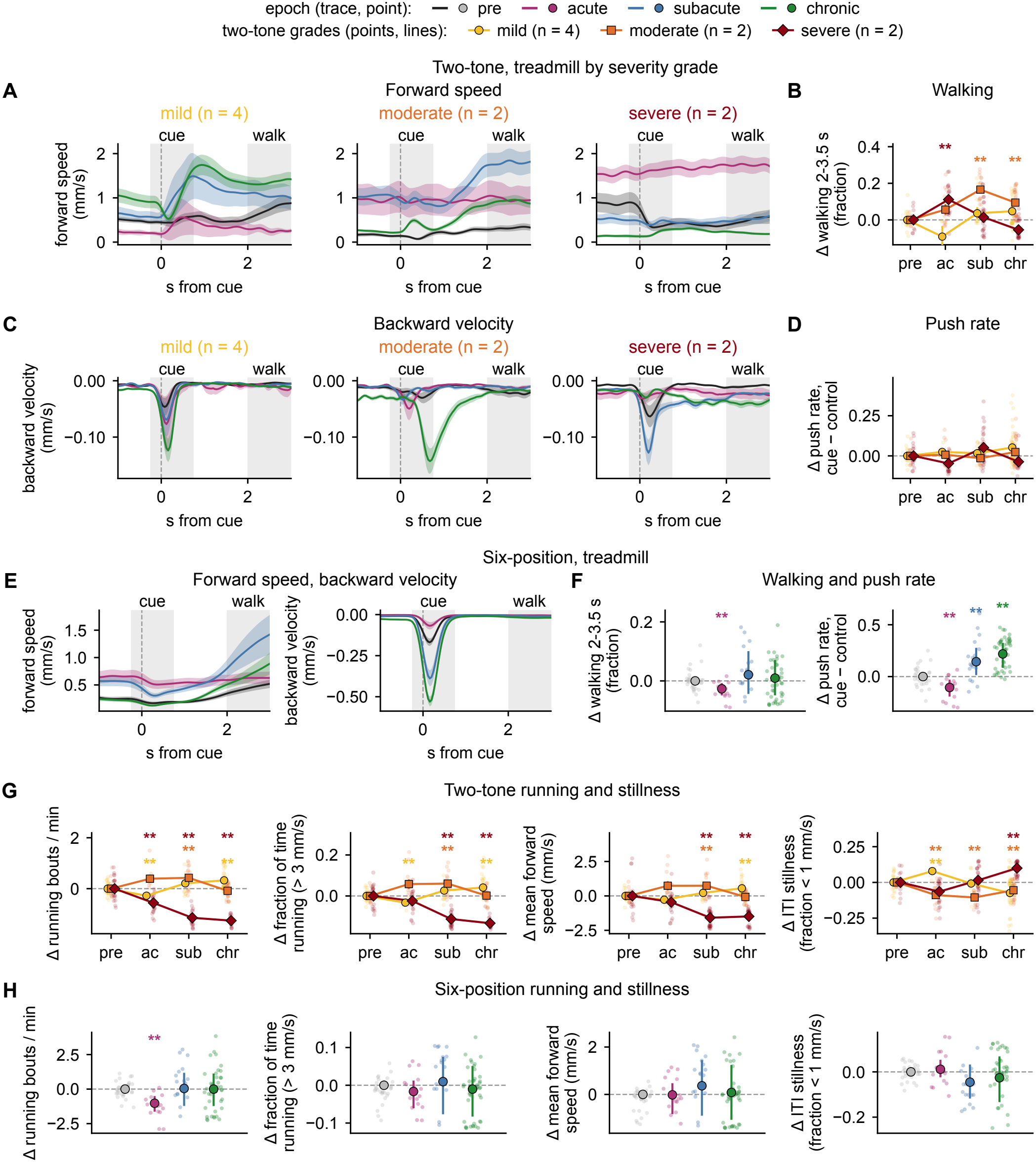
Treadmill movement and running before and after stroke. (A-D) Two-tone cohort (60-min recording), cues pooled, by severity grade, showing forward speed (A) and backward velocity (C) around the cue, and the change from pre-stroke in walking 2-3.5 s after the cue (B) and in push rate (D). (E, F) Six-position cohort (n = 4; first 95 min), showing forward speed and backward velocity around the cue (E) and the change from pre-stroke in walking and push rate (F). (G, H) Running bouts per minute, fraction of time above 3 mm/s, mean forward speed, and stillness between trials, change from pre-stroke, in the two-tone (G) and six-position (H) cohorts. Traces, mean ± SEM across sessions (bins with at least three sessions); gray, push and walking windows. Faded points, sessions; two-tone markers, mean ± SEM across sessions by grade (display; Methods); six-position markers, paired nested bootstrap estimate and 95% interval. ** session-level MWU test q < 0.05 (BH-FDR within each panel family) and bootstrap interval excluding zero (Methods). pre, pre-stroke; ac, acute; sub, subacute; chr, chronic. ITI, intertrial interval.

**Supplementary Figure S20.**
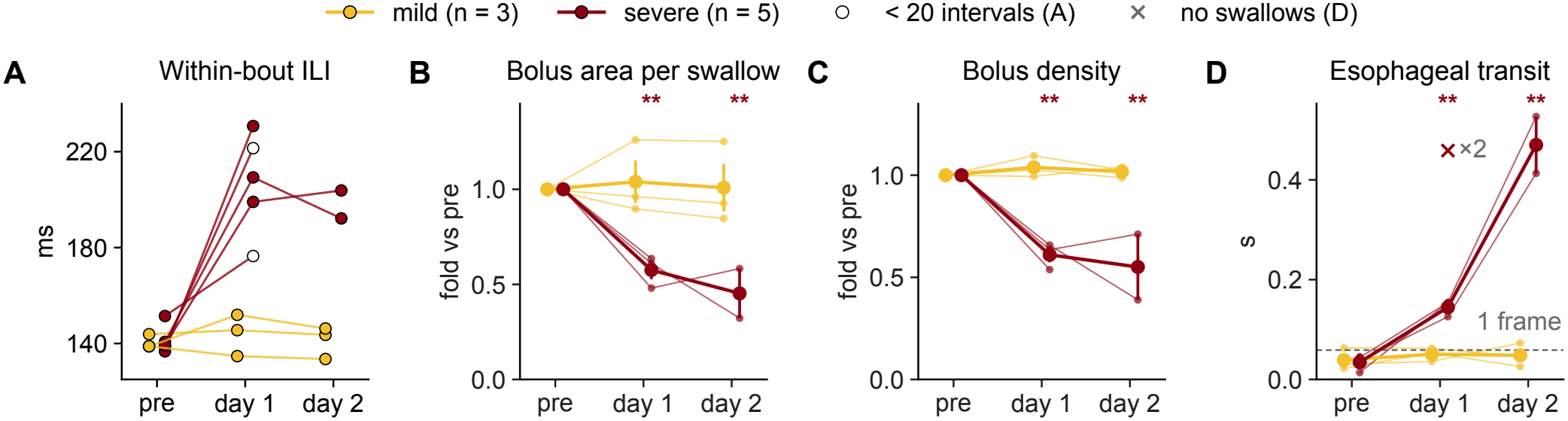
Licking rhythm and bolus measures of the swallowing animals. Groups and colors as in Fig. 6 (mild, F1-F3; severe, F4-F8; Methods). (A) Mean within-bout ILI (intervals of at most 300 ms) per animal at pre-stroke and on days 1 and 2; hollow markers, fewer than 20 within-bout intervals. The interval is unchanged after mild stroke and lengthens in the few licks that severe animals produce. Intervals are quantized by the frame rate. (B) Pharyngeal bolus area and (C) bolus density per swallow, fold change from pre-stroke at post-stroke days 1 and 2; thin lines, animals; thick markers, group means ± SEM across animals; severe group, n = 3 animals with post-stroke swallows on day 1 and n = 2 on day 2; ** as in Fig. 6. Barium amount per swallow is in Fig. 6H. (D) Esophageal transit time, at pre-stroke and post-stroke days 1 and 2; thin lines, animals; thick markers, group means ± SEM across animals; ×, animals with no swallows on that day, for which transit is undefined (“×2”, two severe animals on day 1); severe day-2 values on two animals; ** as in Fig. 6.

**Supplementary Figure S21.**
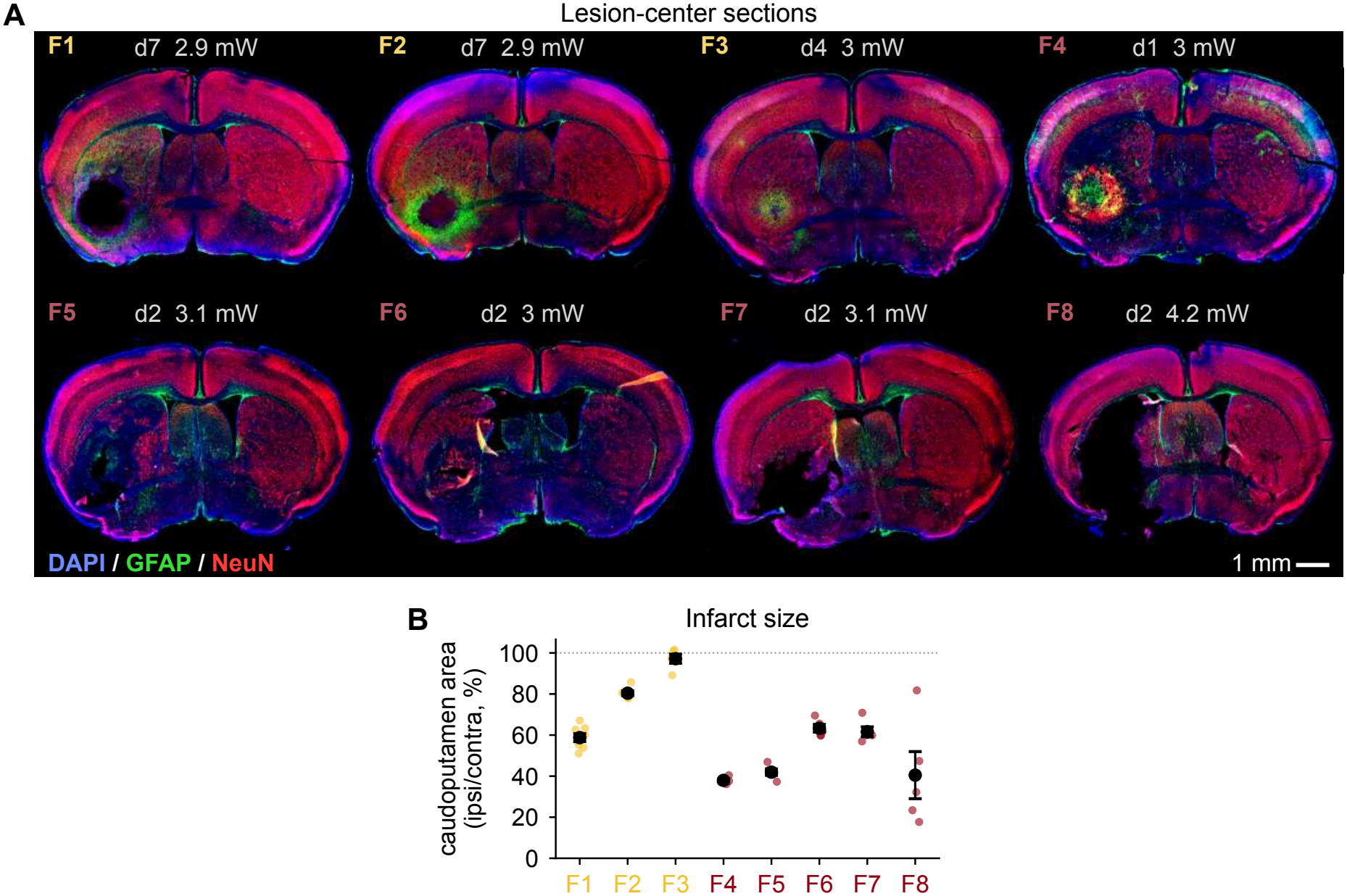
Histology of the swallowing cohort (mild, F1-F3, gold; severe, F4-F8, red). (A) Representative lesion-center sections, immunostained for DAPI (blue), GFAP (green), and NeuN (red); lesion shown in the left hemisphere (scale bar, 1 mm). Day of perfusion after stroke (d) and final illumination power are given beside each label. Reactive GFAP+ astrocytes may not yet be present on post-stroke days 1-2, and GFAP signal in F4-F8 is accordingly sparse or nonspecific. (B) Ipsilesional / contralesional caudoputamen area per coronal section (5-8 sections per animal); faded points, sections; black, animal mean ± SEM across sections; dotted line, 100%.

**Supplementary Figure S22.**
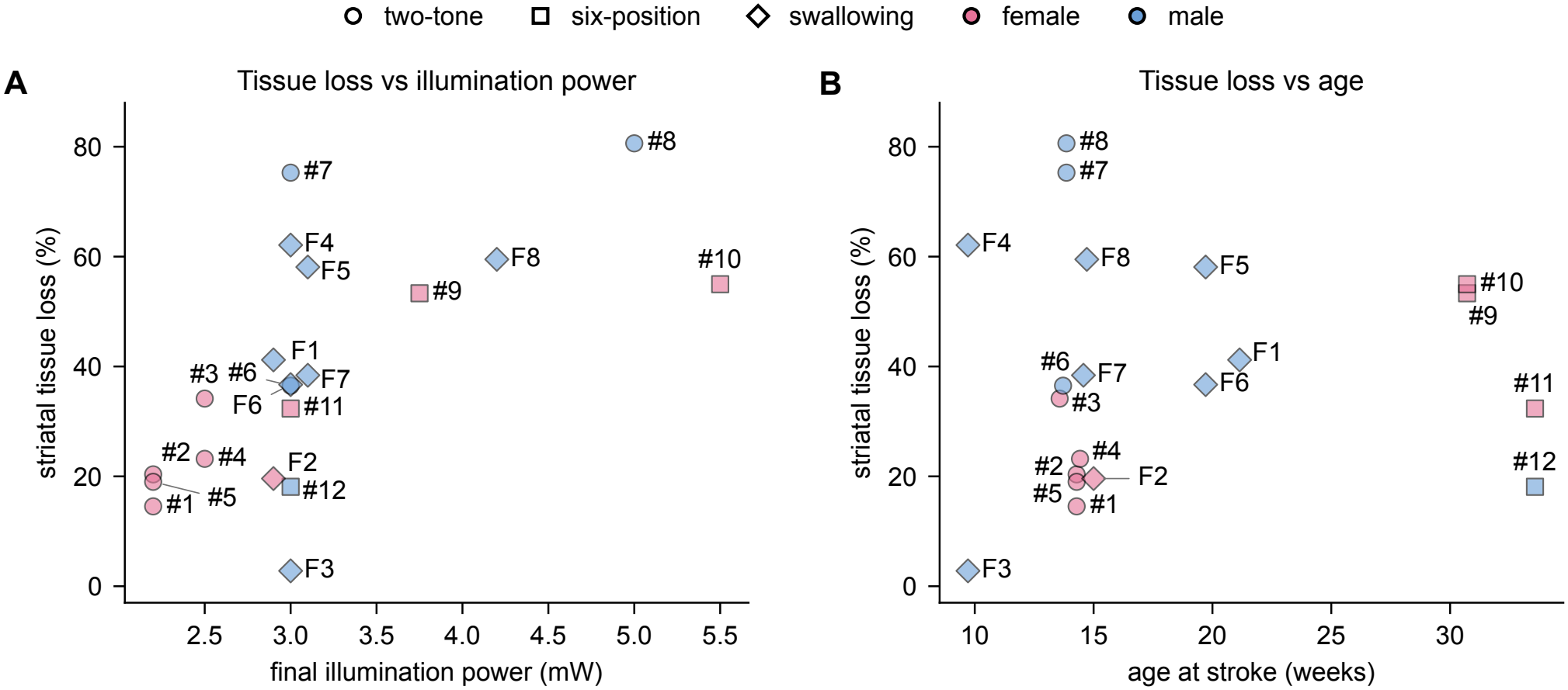
Striatal tissue loss, final illumination power, age, and sex in all three cohorts. Striatal tissue loss (100 minus the ipsilesional/contralesional caudoputamen area, %; animal mean over sections) against illumination power (A) and age at stroke (B); marker shape, cohort (circles, two-tone #1-#8; squares, six-position #9-#12; diamonds, swallowing F1-F8); fill, sex. Thin gray lines connect labels to their points. Descriptive only: power, sex, age, fiber angle, and perfusion timing are partly confounded with cohort and cannot be separated in these 20 animals. Within cohorts, Spearman *ρ* between power and tissue loss was 0.96 (two-tone, n = 8), 0.95 (six-position, n = 4), and 0.43 (swallowing, n = 8; power 2.9-4.2 mW); between age and tissue loss in the swallowing cohort, 0.00. Perfusion days are given in Methods and Supplementary Figure S21A.

**Supplementary Figure S23.**
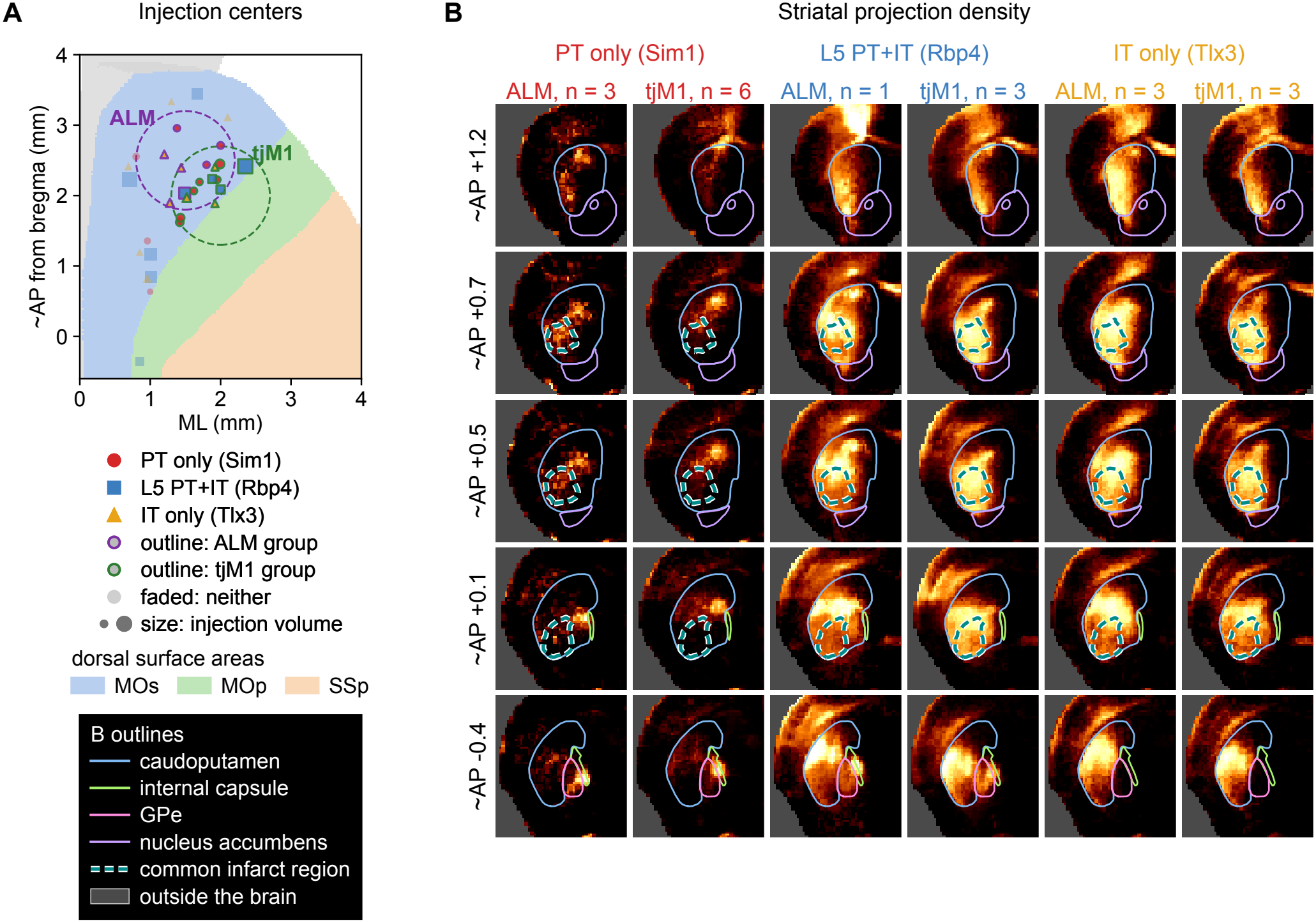
Course of orofacial motor cortex axons through the striatum relative to the common infarct region of interest (ROI), from the Allen Mouse Brain Connectivity Atlas [93, 94]. (A) Injection centers in secondary and primary motor cortex on a dorsal view of the cortex, assigned to anterolateral motor cortex (ALM) or tongue-jaw primary motor cortex (tjM1) when within 0.7 mm of either location, in Cre lines that label layer 5 pyramidal tract neurons (Sim1-Cre), intratelencephalic neurons (Tlx3-Cre), or both (Rbp4-Cre); marker size scales with injection volume. Injections in the left hemisphere are mirrored onto the right, and each injection is assigned to the nearer of the two locations (11 of the 19 assigned injections lie within 0.7 mm of both). Share of ipsilateral caudoputamen signal inside the ROI: Sim1, ALM 9.9% and tjM1 5.0%; Rbp4, ALM 8.6% and tjM1 17.4%; Tlx3, ALM 10.6% and tjM1 14.6%. (B) Projection density averaged within each group on coronal sections of the injected hemisphere, displayed as the left hemisphere with the midline at right (the Sim1-Cre groups at bregma +0.3 mm are shown in Fig. 7A), with the caudoputamen, internal capsule, external globus pallidus, nucleus accumbens, and the common infarct ROI (voxels infarcted in at least 6 of the 12 behavior animals; Methods) outlined. Density is shown as its square root, normalized to the 99.5th percentile within the ipsilateral caudoputamen of each experiment before averaging; with this scaling, sparse Sim1-Cre (pyramidal tract) terminals leave most of the caudoputamen dark, whereas dense, widespread Rbp4-Cre and Tlx3-Cre (intratelencephalic) terminals appear bright. Pyramidal tract axons from both ALM and tjM1 gather dorsally in the caudoputamen and course toward the internal capsule, with some passing laterally. Intratelencephalic axons terminate bilaterally in the caudoputamen and do not descend. Projection density cannot separate axons of passage from collaterals; see Supplementary Figure S24 for single neurons. PT, pyramidal tract; IT, intratelencephalic; L5, layer 5; MOs, secondary motor area; MOp, primary motor area; SSp, primary somatosensory area.

**Supplementary Figure S24.**
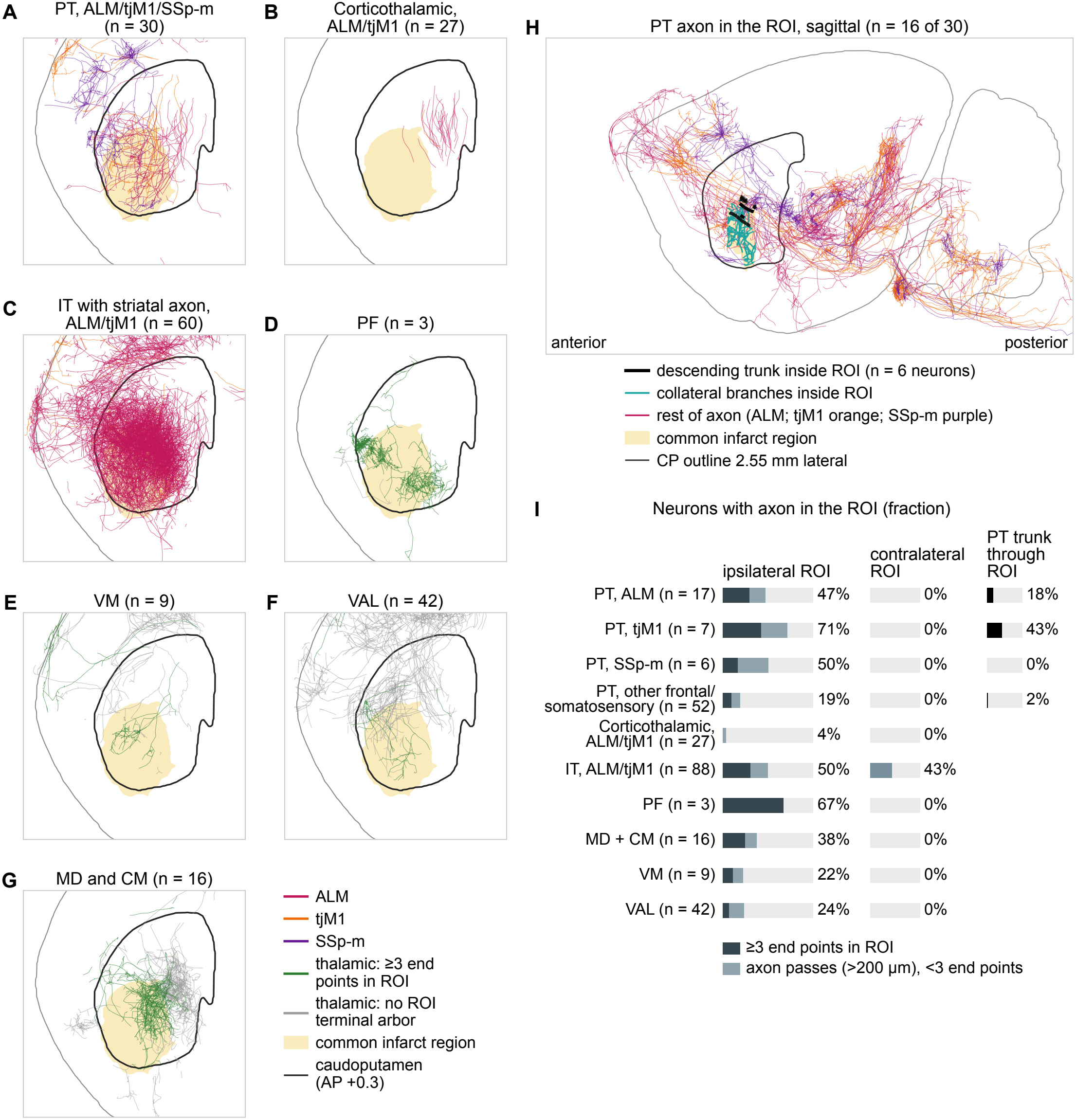
Single-neuron reconstructions relative to the common infarct region of interest (ROI; Supplementary Figure S23), from the MouseLight database [53, 95]. ( All 477 neurons with somata in PF, CM, VM, MD, VAL, the caudoputamen, or orofacial, motor, somatosensory, insular, and gustatory cortex were analyzed in CCFv3 coordinates. (A-G) Axon between AP +0.9 and -0.4 mm projected onto one coronal plane, ipsilateral hemisphere, for pyramidal tract neurons of ALM, tjM1, and the mouth region of primary somatosensory cortex (SSp-m) (A) and for corticothalamic (B) and intratelencephalic (C; the 60 with striatal axons) neurons of ALM and tjM1, assigned by soma coordinates and colored by source area, and for neurons of PF (D), VM (E), VAL (F), and MD and CM (G), colored by whether they have at least three axon end points in the ROI. (H) Sagittal projection of the 16 pyramidal tract neurons of ALM, tjM1, and SSp-m with axon in the ROI, distinguishing the descending trunk from collateral branches inside the ROI. (I) Fraction of neurons with axon in the ipsilateral and contralateral ROI, and of pyramidal tract neurons whose descending trunk passes through the ROI. Pyramidal tract neurons mostly send collaterals into the ROI; the trunks of 6 of 30 pass through it, three from tjM1 that reach the medulla and three from ALM that end in the midbrain. Corticothalamic axons cross the caudoputamen dorsomedial to the ROI (1 of 27 enters it); intratelencephalic neurons innervate the ROI bilaterally; the most lateral PF neuron terminates densely in it. The ROI is projected over its full AP extent (bregma +0.74 to +0.02 mm). Neuron classes and the ROI criterion are defined in Methods. PT, pyramidal tract; IT, intratelencephalic; L5, layer 5.

**Supplementary Figure S25.**
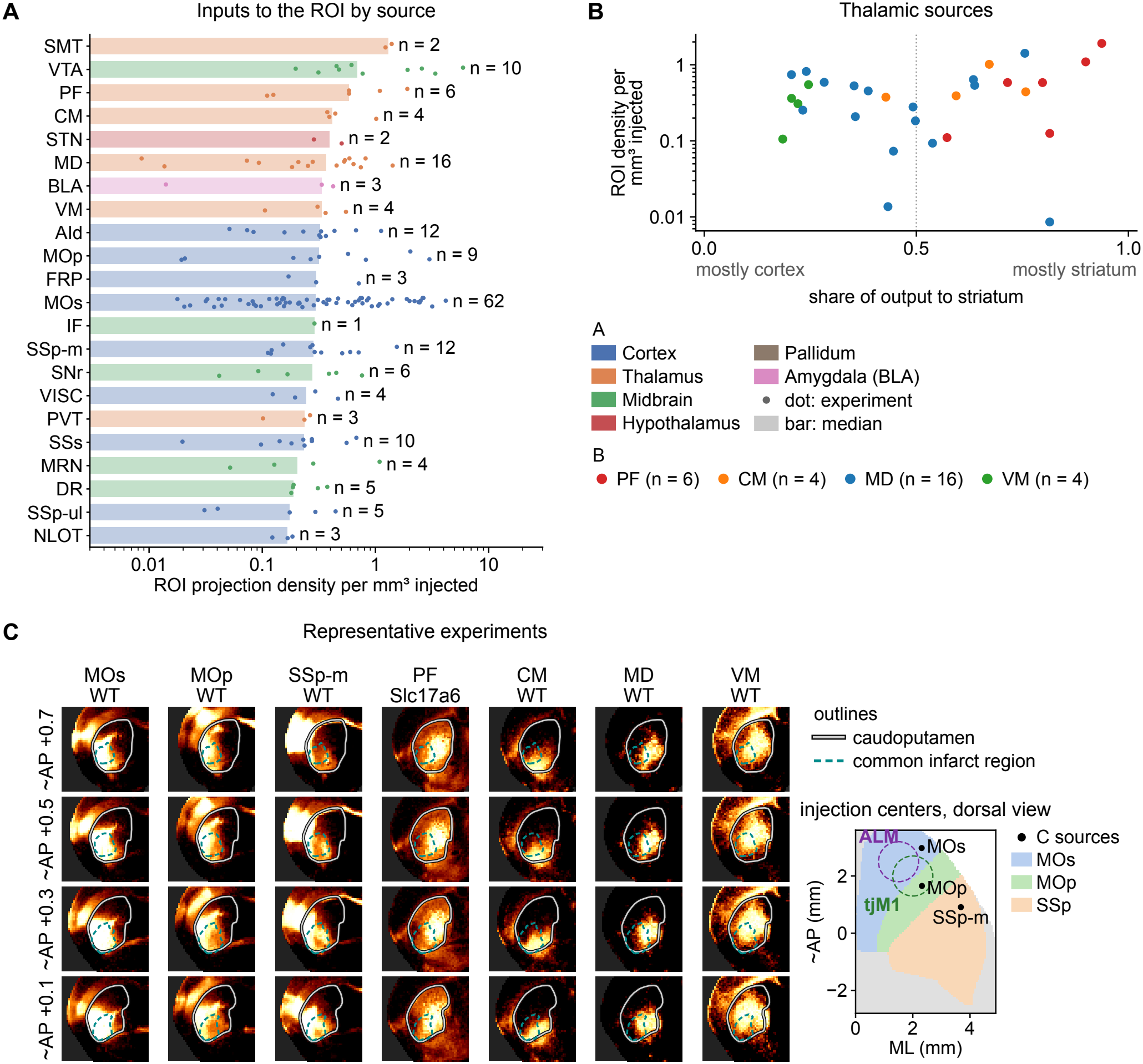
Inputs to the common infarct region of interest (ROI; defined in Supplementary Figure S23) in the Allen Mouse Brain Connectivity Atlas [93, 94]. Experiments (286) were retrieved and scored as in Methods; with ipsilateral ROI density only, sources away from the midline are unchanged. (A) ROI projection density per mm^3^ of injection volume by source structure (dots, experiments; bars, medians). Injection volumes below 0.05 mm^3^ were set to 0.05 mm^3^ such that very small injections do not inflate the ratio, and the 22 structures with the highest median are shown among those with an ROI projection density of at least 0.03 in at least one experiment (striatal injections excluded); midbrain dopaminergic and submedial, parafascicular, centromedian, and mediodorsal thalamic injections give the strongest subcortical input per injected volume. (B) Parafascicular (PF), centromedian (CM), mediodorsal (MD) and ventromedial (VM) thalamic injections, by the share of their output that reaches the caudoputamen rather than isocortex. For injections that project mainly to the striatum (right), the ROI signal is likely terminals; for injections that project mainly to cortex (left; all VM and many MD injections), it may include thalamocortical axons crossing the striatum. (C) Projection density in the striatum for representative experiments from the sources analyzed elsewhere in this study (MOs, MOp, SSp-m, PF, CM, MD, VM) (coronal sections displayed as the left hemisphere, midline at right); right, injection centers on a dorsal view of the injected hemisphere (dashed circles, 0.7 mm around the ALM and tjM1 centers, as in Supplementary Figure S23A). Of the cortical sources, only the MOp injection lies in the tjM1 region; the MOs injection is in anterolateral MOs, outside the ALM circle. The ROI lies in the ventrolateral intermediate caudoputamen domain (CPi.vl), which receives input from mouth somatosensory cortex and orofacial MOp and MOs [60]. Abbreviations: AId, agranular insular area, dorsal part; ALM, anterolateral motor cortex; AP, anteroposterior (from bregma); BLA, basolateral amygdalar nucleus; CM, centromedian nucleus of the thalamus; CP, caudoputamen; CPi.vl, ventrolateral intermediate caudoputamen domain; DR, dorsal nucleus raphe; FRP, frontal pole; IF, interfascicular nucleus raphe; MD, mediodorsal nucleus of the thalamus; ML, mediolateral (from the midline); MOp, primary motor area; MOs, secondary motor area; MRN, midbrain reticular nucleus; NLOT, nucleus of the lateral olfactory tract; PF, parafascicular nucleus; PVT, paraventricular nucleus of the thalamus; SMT, submedial nucleus of the thalamus; SNr, substantia nigra, reticular part; SSp, primary somatosensory area (-m, mouth; -ul, upper limb); SSs, supplemental somatosensory area; STN, subthalamic nucleus; tjM1, tongue-jaw primary motor cortex; VISC, visceral area; VM, ventromedial nucleus of the thalamus; VTA, ventral tegmental area; WT, wild type. Cre lines: Slc17a6-IRES-Cre (Vglut2).

**Supplementary Figure S26.**
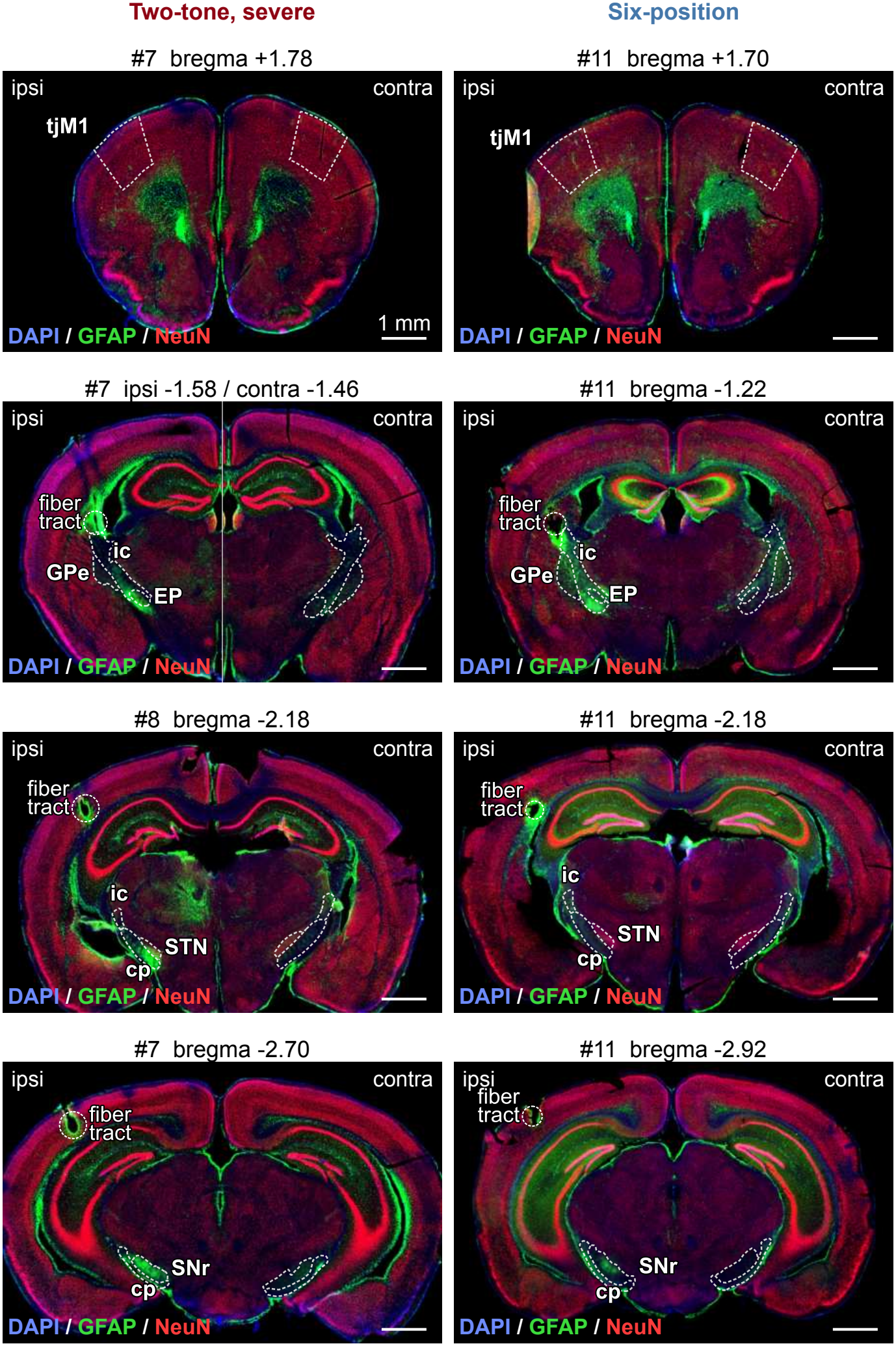
Gliosis at VLS output nuclei and along descending fiber tracts, in example sections from two-tone severe animals (#7, #8) and six-position animal #11 (day 53), at matched levels (the moderate two-tone animal #6 is shown in Fig. 7B), anterior (top) to posterior. Ipsilesional hemisphere is image left. Rows: tjM1 (control); external globus pallidus (GPe) and entopeduncular nucleus (EP); internal capsule (ic), cerebral peduncle (cp), and subthalamic nucleus (STN); substantia nigra pars reticulata (SNr) and cp. DAPI blue, GFAP green, NeuN red, same display gain in every section. Dashed outlines, atlas regions registered separately in each hemisphere (Methods); tjM1 is marked as the cortical sector defined in Methods. White circles, optical fiber tract, which crosses these sections far posterior to the infarct because the fiber was implanted at a 45^◦^ posterior angle. In #7 (GPe/EP level) the contralesional half (right of the line) is from an adjacent section, because volume loss shifted the apparent AP level of the ipsilesional hemisphere. Quantification across all animals is in Fig. 7C. Scale bars, 1 mm.

**Supplementary Figure S27.**
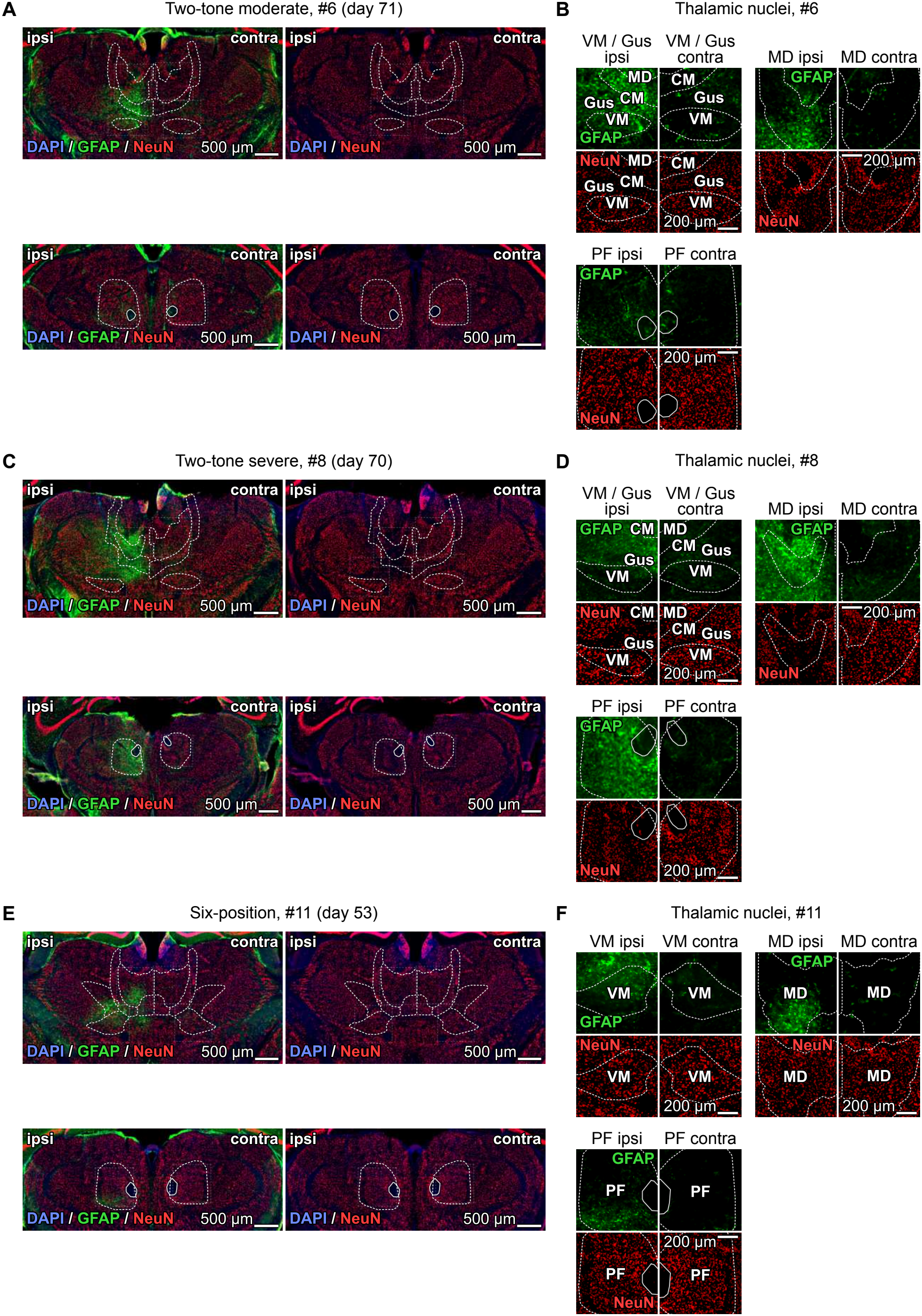
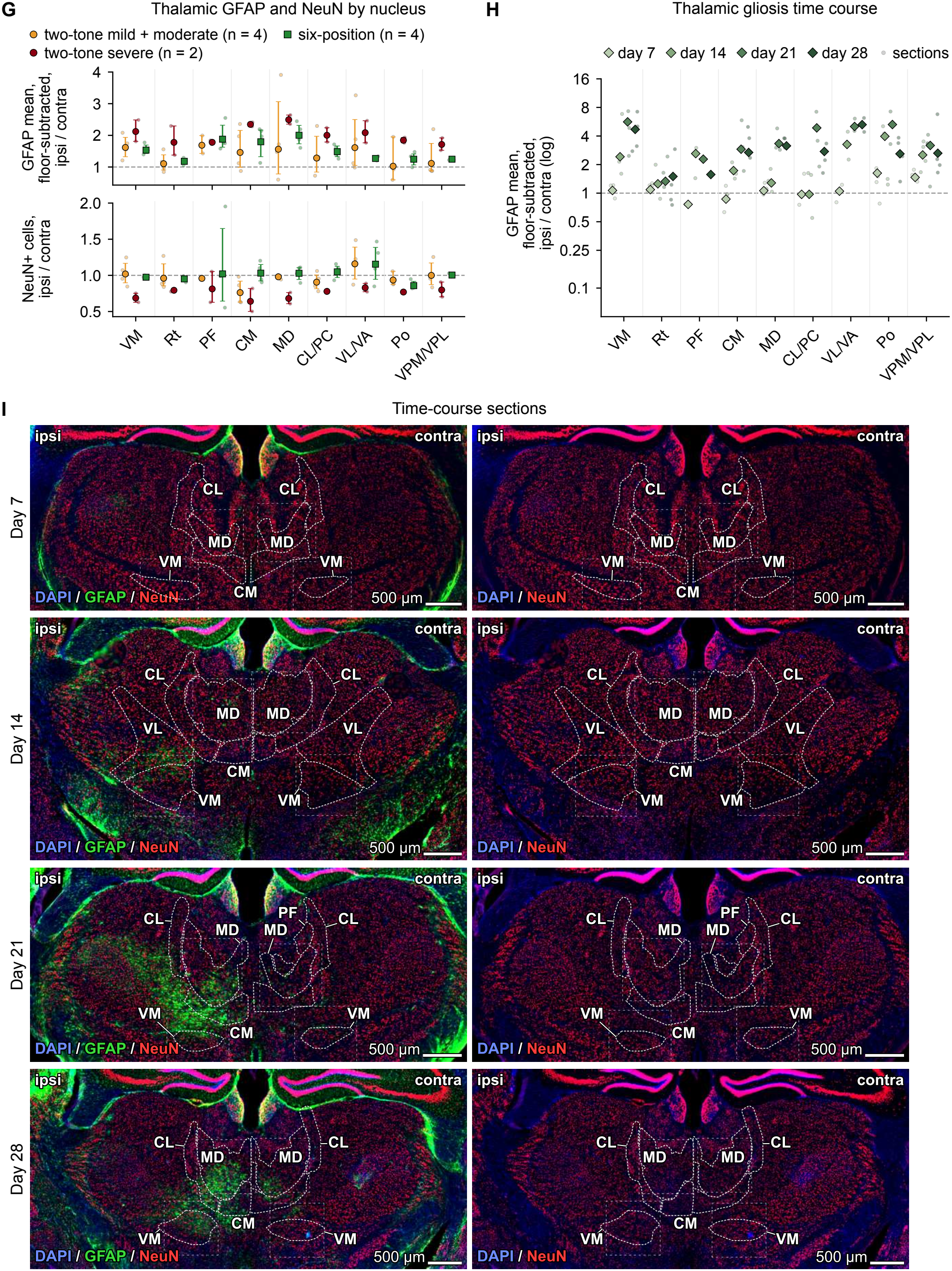
Thalamic gliosis and neuronal loss after VLS stroke. (A-F) Examples from a moderate (#6, day 71; A, B) and a severe two-tone animal (#8, day 70; C, D) and a six-position animal (#11, day 53; E, F). Each animal has two sections, an anterior one (VM and MD zooms) and a posterior one (PF zoom). A, C, E, the whole thalamus (ipsilesional hemisphere at image left), with and without GFAP (DAPI blue, GFAP green, NeuN red); white dashed outlines are the measured thalamic regions (registered to the atlas separately in each hemisphere, limited to their own side of the midline, and drawn only where the plates of both hemispheres contain the nucleus; Methods), outlined on the whole sections and named in the zooms (nucleus labels: VM, ventromedial; VL, ventrolateral (VL/VA in G, ventrolateral and ventral anterior); CL, central lateral (CL/PC in G, central lateral and paracentral); MD, mediodorsal; CM, centromedian; PF, parafascicular; Gus, gustatory thalamic nucleus; Rt, reticular nucleus; Po, posterior complex; VPM/VPL, ventral posteromedial and ventral posterolateral; LD/LP, laterodorsal and lateral posterior; AV, anterior group (AV/AD/AM); PF m, c, l, medial, central, and lateral PF), the fasciculus retroflexus is outlined where it lies in the section, and dotted boxes mark the zooms. Whole-thalamus images use the same display settings in every section. B, D, F, 0.8 mm zooms of ipsilesional and contralesional VM, MD and PF, GFAP alone (top) and NeuN alone (bottom). Scale bars, 500 *µ*m (whole thalamus) and 200 *µ*m (zooms). (G) Quantification per nucleus, one point per animal, with group geometric mean and bootstrap 95% CI (no interval where n = 1) for two-tone mild and moderate (n = 4; #5 had no thalamic section, and #2’s only thalamic section was excluded for asymmetric GFAP and NeuN staining), two-tone severe (n = 2), and six-position (n = 4; examples in E, F). Top, background-subtracted GFAP intensity, ipsi/contra; bottom, NeuN+ cell density, ipsi/contra (Methods). Rt, Po, and VPM/VPL, which were not tested in Fig. 7C, are shown for comparison; in severe animals they are also affected, and are therefore not a clean baseline. Group comparisons are descriptive; the test across all animals is in Fig. 7C. (H) Time-course quantification (one mouse per day; four sections per mouse, bregma about -1.45 to -2.15 mm), showing background-subtracted GFAP ipsi/contra on a log axis (dashed line, 1). Points, sections; diamonds, the per-mouse value (pooled across sections as in G; no error bars, one mouse per day). These ratios are not comparable in magnitude to G, because contralesional GFAP in these sections sits close to the parenchymal fluorescence floor. Descriptive; no statistics. (I) Example histology from the time-course cohort (3 mW; one animal per day, days 7, 14, 21, and 28 after stroke), showing the whole thalamus with and without GFAP (DAPI blue, GFAP green, NeuN red); white, the measured thalamic regions (Methods); dotted boxes, the fields shown in Fig. 7D. GFAP is normalized to each section’s contralesional thalamus.

